# Scoring-Function Decomposition Reveals Divergent Binding-Site Rankings in RNA-Targeted Virtual Screening of SARS-CoV-2 SL4

**DOI:** 10.64898/2026.12.20.775582

**Authors:** Somenath Dutta, Yerin Kim, Maria Jose, Jayaraman Thangappan, Sudipta Sardar, Yeongju Lee, Sangwook Wu, Sun-Gu Lee

## Abstract

RNA-targeted virtual screening is confounded by heterogeneous binding sites and empirical scoring functions, yet how these factors influence compound prioritization within a single RNA target remains poorly characterized. Using SARS-CoV-2 stem-loop 4 (SL4; PDB entry 8CQ1), we screened 2,003 compounds with documented ROBIN nucleic acid-target activity against four structurally distinct regions of the same hairpin. Five cross-region candidates were characterized by density functional theory, site-specific re-docking, structural-class analysis, and chemical-space profiling. The aggregate RxDock score (TOTAL) and its intermolecular components (INTER) produced divergent binding-site rankings. Neither prior RNA structural-class annotations nor STaR physicochemical compliance consistently predicted favorable SL4 INTER scores. Of four compounds evaluated experimentally, only C273-0461 produced a clear concentration-dependent TO-PRO-3 displacement-like response (apparent IC_50_ = 53.6 ± 21.0 μM), without establishing direct binding affinity or site specificity. Five 500-ns molecular dynamics trajectories revealed region-dependent structural rearrangements, including persistent C36-associated stacking in the complex initiated at the looped-out U12-associated region and dynamic stacking within the apical loop. Together, these results show that at this target aggregate docking scores and prior activity annotations are insufficient on their own to prioritize binding sites within structured RNA, and that multi-region score decomposition provides a practical diagnostic for such RNA-targeted screening campaigns. These analyses also provide a basis for benchmarking docking performance against experimentally annotated outcomes.

## 1. Introduction

RNA-targeted drug discovery has emerged as a promising therapeutic strategy, exemplified by the approval of risdiplam, which modulates SMN2 pre-mRNA splicing.^1^ Advances in fragment screening, RNA-focused chemical libraries, and RNA-targeted degraders have further expanded opportunities for small-molecule recognition of structured RNAs.^2,3^ Nevertheless, structure-based drug discovery against RNA remains less established than its protein-targeted counterpart, partly because conventional docking workflows rely on assumptions that may not adequately represent RNA recognition. Benchmarking studies have reported lower pose-prediction accuracy for RNA–ligand complexes than for protein–ligand systems, reflecting challenges associated with RNA conformational flexibility, electrostatic and solvation effects, and scoring-function parameterization.^4,5^ RNA recognition frequently occurs at non-canonical structural motifs, including internal loops, bulges, and mismatches, where disrupted base stacking and exposed nucleobase functional groups create chemically distinct interaction environments.^6,7^ A further difficulty is that any structured RNA will present local environments that a docking algorithm can score, yet whether such a site constitutes a functional binding pocket is generally unknown in advance. We therefore examined how the choice of docking region affected compound rankings and whether the aggregate docking score and its intermolecular component favored the same regions.

Viral untranslated regions provide attractive models for investigating these questions because they contain conserved, functionally important RNA structures, as illustrated by the hepatitis C virus internal ribosome entry site (IRES) and HIV-1 TAR element. ^8–10^ Conserved RNA structures have also been identified within viral coding regions. In SARS-CoV-2, Dutta et al. identified a conserved RNA motif within the spike coding sequence using computational analyses supported by in-cell chemical-probing data.^11^ The SARS-CoV-2, 5′ untranslated region contains several structured stem-loops (SL1–SL5) implicated in viral translation, replication, and transcription.^12^ Among these, stem-loop 4 (SL4; nucleotides 86–125) presents multiple non-canonical motifs within a compact RNA hairpin. Its NMR solution structure (PDB entry 8CQ1) reveals two mixed tandem mismatches, TM1 (G91•U120/C92•C119) and TM2 (G101•U111/C100•U112), each containing a G•U wobble pair and a pyrimidine–pyrimidine mismatch, together with a looped-out uridine (U95) and a conformationally dynamic apical loop.^13^ The SL4 secondary-structure architecture is supported by independent genome-wide chemical-probing studies of SARS-CoV-2 RNA.^14–17^ These motifs also occur within a biologically relevant region: the lower stem contains a GUGUG motif recognized by the host restriction factor RBM24, while the apical region includes an upstream open reading frame start codon.^13,18^ Previous fragment screening identified small molecules interacting with SL4-related structural elements.^19^ Critically, no ligand-bound structure of SL4 is available: NMR chemical-shift perturbations induced by the amiloride derivative DMA-0043 implicated a surface encompassing multiple non-canonical regions rather than establishing a unique binding site.^13^ SL4 therefore cannot be assigned to a single docking region on experimental grounds, which makes it well suited to a direct test of how binding-site definition influences virtual screening outcomes within one RNA target.

Testing these questions requires a compound set with documented nucleic acid–binding activity. The Repository of Binders to Nucleic Acids (ROBIN) screen tested 24,572 compounds against 36 nucleic acid targets (27 RNA and 9 DNA). Of the 2,188 compounds identified as hits, 2,003 scored as hits against at least one RNA target.^20^ Unlike conventional screening collections selected primarily for protein-directed chemical properties, ROBIN provides experimentally identified nucleic acid–binding chemical matter annotated by target identity, structural class, and activity profile. Its targets encompass hairpins, G-quadruplexes, pseudoknots, three-way junctions, and triple helices, so activity observed against one RNA architecture can be compared directly with computational interactions at another. Furthermore, the original screening-response matrix enables comparisons of target-associated activity profiles independently of docking predictions. SARS-CoV-2 SL4 was absent from the original ROBIN screening panel.^20^ We therefore used prior RNA-hit annotations to test whether activity against other RNA targets was associated with favorable docking scores at SL4. This permits a direct test of whether prior nucleic acid–binding annotations transfer to a specific non-canonical RNA target, and whether broad structural classes are an adequate basis for prioritization.

Here, we systematically investigated binding-site selection and scoring-function interpretation in RNA-targeted virtual screening using SARS-CoV-2 SL4 as a model system. We screened all 2,003 ROBIN compounds against four structurally distinct SL4 regions: TM1, TM2, the looped-out U12-associated region, and the apical loop. Rather than relying exclusively on aggregate RxDock scores, we decomposed the scoring function into intermolecular (INTER), intramolecular (INTRA), SYSTEM, and restraint (RESTR) components to determine how each influenced regional and compound ranking. Five consensus or near-consensus candidates were subsequently examined through density functional theory (DFT) calculations, site-specific re-docking, experimental ROBIN binding-profile analysis, and physicochemical and chemical-space characterization. We evaluated four commercially available candidates using a TO-PRO-3 fluorescent indicator-displacement assay and simulated the experimentally prioritized compound C273-0461 in explicit solvent across the four docking-defined regions, alongside an apo SL4 reference. By integrating library-wide scoring analysis with prior experimental annotations, fluorescence measurements, and molecular dynamics, we found that regional rankings depend on which scoring components are considered, and that prior activity annotations did not consistently transfer to SL4. The study therefore provides a component-resolved diagnostic for binding-site evaluation at this target rather than a prioritized compound.

## 2. Materials and Methods

### 2.1 RNA Structure Selection and Preparation

The SL4 solution structure was obtained from the Protein Data Bank (PDB 8CQ1).^13^ The 44-nucleotide construct comprises SARS-CoV-2 5′ UTR nucleotides 86–125 with two additional G–C base pairs. The deposited ensemble contains the ten lowest-target-function conformers from CYANA calculation with explicit-solvent ARIA refinement. The first deposited conformer, corresponding to the lowest target function and used by the original authors for structural analysis of the non-canonical elements, was selected as the receptor for all docking calculations. Ensemble heterogeneity was quantified by pairwise heavy-atom RMSD using cpptraj.^21^ Computed over the residue selection used in the original deposition, the ensemble mean was 2.09 Å, in agreement with the reported value of 2.1 ± 0.5 Å. Variation was strongly region-dependent: the two tandem mismatches were the best-determined sites (TM2, 0.93 Å; TM1, 1.18 Å) and the looped-out uridine site intermediate (1.86 Å), whereas the apical loop was poorly determined (3.71 Å over four residues, size-matched to the mismatch selections), exceeding the value obtained for the complete structure (3.42 Å). Conformer pairs differing by up to 4.70 Å overall agreed to within 0.64 Å at TM1 and 0.96 Å at TM2, establishing the tandem mismatches as locally well-ordered modules within a globally variable hairpin and indicating that conformer choice has least influence at the two tandem-mismatch sites. Full RMSD matrices are given in Supplementary File 1. Agreement between the deposited structure and published chemical probing data was assessed separately.

Reference base pairing was derived directly from the 8CQ1 coordinates rather than from the deposited annotation, by counting hydrogen bonds between nucleobase polar atoms (heavy-atom distance ≤3.35 Å, minimum two contacts per pair) across all ten conformers, so that non-canonical pairs would be detected. Published secondary structure models were obtained from the supplementary data of four genome-wide probing studies as connectivity table or dot-bracket files, restricted to nucleotides 86 to 125, and compared with this reference set by F1 score; per-nucleotide reactivity profiles from the same studies were tested against the paired and unpaired assignment by area under the receiver operating characteristic curve. Results are given in Table S1. Residues were renumbered sequentially 1–44, under which native nucleotides 86–125 correspond to residues 3–42; all subsequent designations use this scheme. Hydrogens were added at pH 7.5 using Chimera,^22^ matching the buffer used for experimental binding measurements, and the receptor was exported in MOL2 format for RxDock input.

### 2.2 Binding Site Definition and Regional Segmentation

Four structurally and functionally distinct regions were defined from secondary structure topology, non-canonical motif architecture, and DMA-0043 chemical shift perturbation data,^13^ with residue designations following the sequential renumbering of Section 2.1 and native numbering given in parentheses. Two of these are mixed tandem mismatches, each pairing a G•U wobble base pair with a pyrimidine•pyrimidine mismatch and accommodated within the helix with C1’–C1’ distances close to canonical A-form geometry but differing in local stability. Tandem mismatch 1 (TM1; residues G8, C9, C36, U37, corresponding to G91•U120 / C92•C119) lies in the lower stem, immediately adjacent to the GUGUG motif (nucleotides 86–90) recognized by the host restriction factor RBM24. Neither cytidine is protonated, and the mismatch undergoes conformational averaging with the C119 amino group as the predominant hydrogen-bond donor; reduced imino resonance integrals for the G91•U120 wobble, together with the elevated DMS reactivity of C92, reproduced across independent genome-wide probing datasets (Table S1), identify TM1 as the less stable of the two. Tandem mismatch 2 (TM2; residues C17, G18, U28, U29, corresponding to G101•U111 / C100•U112) lies centrally within the stem and is stabilized by a single hydrogen bond between the C100 amino group and U112-O4, with sharp imino resonances of near-canonical intensity for the U111•G101 wobble indicating greater stability. The elevated pKa of C100-N3 (5.3 ± 0.1) gives a minor bifurcated C⁺•U species at acidic pH that is not appreciably populated under the conditions used here, and the neutral form was therefore modeled throughout.

The remaining two regions lie on either side of TM2 along the helix. Between TM1 and TM2, a single extruded uridine (U12, corresponding to U95) forms no base pair in any conformer of the deposited ensemble, with the flanking G94 and C96 nucleobases stacking directly at a centroid separation of 4.6 Å while U95 sits 12.5 Å away; the residue is dynamic on the sub-nanosecond timescale yet completely conserved across SARS-CoV-2 variants, and its looped-out geometry creates a localized pocket-like feature accessible from the minor groove. Above TM2, the conserved pentanucleotide apical loop (residues U21–U25, corresponding to U104–U108) is conformationally dynamic, with U104 stacking stably on the closing helix and transient features sharing partial similarity to a YNMG(N) motif, including a C2’-endo ribose pucker at G105 and C106 and a Zanti-step between C106 and A107; the loop nonetheless lacks the base pair between first and fourth loop residues characteristic of that family, and U108 is predominantly extruded, such that it is better described as a tetraloop with a one-nucleotide 3’ extension. Residues A24 and U25, together with G26 in the closing base pair, constitute the uORF start codon conserved across beta-coronaviruses. All four regions lie within the surface perturbed by DMA-0043 binding, motivating their inclusion as candidate sites for small-molecule recognition without assigning any one region as the binding site. Cavity centers for docking were positioned at the geometric centroid of the residues defining each region; mapping under identical parameters (Section 2.3) returned a single cavity at each site, with accessible volumes of 938 Å³ (TM2), 759 Å³ (TM1), 631 Å³ (looped-out U12 region), and 553 Å³ (apical loop), and full cavity parameters are given in Table S2.

### 2.3 Virtual Screening Strategy

Docking was performed using RxDock,^23^ selected for its applicability to nucleic acid receptors and native support for RNA structures. Binding cavities were generated from the prepared SL4 receptor (Section 2.1) using rbcavity and the RbtSphereSiteMapper two-sphere algorithm, which identifies regions accessible to a small probe (0.6 Å) but excluded by a larger sphere (4.0 Å). Identical cavity-mapping parameters were applied across all four regions: mapping radius of 10.0 Å, grid spacing of 0.5 Å, minimum cavity volume of 100 Å³, maximum of 99 cavities, volume increment of 0.5 Å³, and receptor flexibility of 3.0 Å. A single cavity was identified at each region. A cavity-grid restraint (RbtCavityGridSF; weight 1.0) penalized sampling outside the mapped cavity and contributed to the RESTR scoring term. Using identical mapping parameters enabled consistent comparison of the cavity environments across SL4 regions (Section 2.2; Table S2).

The 2,003 compounds from the ROBIN dataset ^20^ were prepared using Open Babel,^24^ including three-dimensional coordinate generation, protonation at pH 7.5, energy minimization, and Gasteiger partial charge assignment. Ligands were treated as fully flexible around rotatable bonds. Each compound was independently docked into all four SL4 regions using rbdock with the solvation-corrected scoring protocol (dock_solv.prm). One hundred docking runs were performed per ligand–region pair, each involving genetic algorithm-based conformational sampling followed by simplex minimization.

Docking poses were ranked according to the aggregate RxDock TOTAL score, which includes intermolecular (INTER), intramolecular (INTRA), SYSTEM, and restraint (RESTR) contributions. INTER represents a weighted ligand–receptor scoring contribution incorporating van der Waals, polar, solvation, constant, and ligand rotational terms under the selected dock_solv.prm protocol (Table S3), whereas INTRA describes ligand-internal contributions. RESTR arises from the cavity-grid restraint, and SYSTEM was treated as a separate RxDock scoring branch rather than a direct measure of ligand–RNA interaction. For each ligand–region pair, the pose with the most favorable TOTAL score across the 100 docking runs was retained. The corresponding INTER, INTRA, SYSTEM, and RESTR values were extracted from this same TOTAL-selected pose, without independent pose selection based on INTER or any other individual scoring component. This procedure yielded 8,012 selected ligand–region poses and associated score records (2,003 compounds × four regions). Thus, subsequent scoring-component comparisons evaluated the contributions associated with identical TOTAL-selected docking configurations rather than independently optimized poses for each score component.

Compounds were ranked within each SL4 region according to their selected TOTAL scores. Six compounds ranked among the top ten at all four regions. Of these, C239-0048 was excluded from further characterization because of its close structural similarity to C239-0053, while NCGC00263100-01 was excluded because of its greater molecular size and conformational flexibility. Compound 7641-0012, which ranked third at TM2, second at TM1 and the looped-out U12 region, and eleventh at the apical loop, was included as an additional near-consensus candidate. Accordingly, five compounds 327693, 7641-0012, C273-0461, C177-0188, and C239-0053 were selected for subsequent DFT geometry optimization and site-specific re-docking.

### 2.4 DFT Geometry Optimization and Electronic Characterization

The consensus compounds were optimized and subjected to harmonic frequency analysis in a single job with Gaussian 16 rev. C.02 at the ωB97XD/def2-TZVP level ^25^, using default convergence criteria and the default UltraFine integration grid. The ωB97XD functional^26^ combines range-separated hybrid exchange, which mitigates self-interaction error in conjugated heterocycles, with empirical dispersion correction, providing a dispersion-aware treatment appropriate for conjugated heterocycles and for the non-covalent interaction types relevant to RNA–ligand recognition, including π–π, CH–π, and lone pair–π interactions;^27^ the def2-TZVP triple-zeta valence basis set^28^ provides balanced accuracy for non-covalent interactions in drug-like molecules. All species were treated as neutral closed-shell singlets in the gas phase, without symmetry constraint and without a solvation model. Stationary points were verified by the absence of imaginary frequencies, and thermodynamic corrections were computed within the rigid rotor–harmonic oscillator approximation at 298.15 K and 1 atm using unscaled harmonic frequencies. Merz–Kollman electrostatic potential charges were computed at the optimized geometries.^29^

Electronic energies, zero-point and thermal corrections, dipole moments, and isotropic polarizabilities were extracted from the converged calculations. Frontier orbital energies taken from the final population analysis were used to derive global reactivity descriptors (electronegativity, chemical hardness, electrophilicity index, and maximum charge transfer index) within the Koopmans approximation. Two limitations constrain their interpretation. Gas-phase calculations omit the aqueous, polyanionic environment in which binding occurs, and because def2-TZVP contains no diffuse functions, unoccupied orbitals lying at or above zero do not correspond to bound anion states, so derived electron affinities and the quantities depending on them are not physically meaningful in absolute terms. Frontier orbital energies and their derived descriptors were therefore used only for relative electronic comparison and classification of the compounds, rather than as direct measures of RNA binding affinity or binding mechanism.

### 2.5 Post-DFT Site-Specific Re-Docking

DFT-optimized ligand geometries were re-docked into all four SL4 regions using a focused, reference-guided cavity-mapping protocol. For each ligand–region pair, the pre-DFT pose selected by the most favorable aggregate TOTAL score was used as the reference molecule for RbtLigandSiteMapper. The reference pose served exclusively as a geometric template for cavity generation, without positional constraints or RMSD penalties during re-docking. A mapping radius of 4.0 Å and a probe radius of 1.0 Å were applied, while the minimum cavity volume (100 Å³), single-cavity selection, grid spacing (0.5 Å), receptor flexibility (3.0 Å), solvation-corrected scoring protocol (dock_solv.prm), and number of docking runs (100 per ligand–region pair) were maintained as in the initial screening. This procedure generated twenty post-DFT ligand–region complexes.

Two methodological considerations were important for comparing the initial and post-DFT docking results. First, the initial screening employed region-specific cavities generated using identical mapping parameters (Table S2), whereas post-DFT re-docking used ligand-specific reference-guided cavities. Consequently, the post-DFT cavity volumes varied among complexes, ranging from approximately 582 to 940 Å³ (Table S6). Because both ligand geometry and cavity definition differed between the two procedures, changes in docking scores could reflect differences in ligand conformation, accessible sampling space, and resulting interaction geometries. Therefore, pre- and post-DFT differences were interpreted as outcomes of the combined geometry-refinement and re-docking procedure rather than effects attributable exclusively to DFT optimization.

Second, the RxDock aggregate TOTAL score incorporates intermolecular (INTER), intramolecular (INTRA), SYSTEM, and restraint (RESTR) contributions. Since INTRA represents ligand-internal scoring contributions and SYSTEM and RESTR are not direct measures of ligand–RNA recognition, comparisons focused primarily on INTER, with individual van der Waals and other reported scoring contributions examined where relevant. INTER scores were extracted from the poses selected by their aggregate TOTAL scores, rather than from independently INTER-optimized poses. These empirical docking scores were not interpreted as experimental binding energies.

Pre- and post-DFT interaction geometries were compared using ligand–RNA residue contacts, hydrogen-bond assignments, and ligand positional and conformational RMSDs. Residue contacts were identified using a ligand–RNA heavy-atom distance cutoff of 4.5 Å (Table S7). Hydrogen bonds were assigned using chemically valid donor–acceptor pairs, donor–acceptor distances ≤3.5 Å, and D–H···A angles ≥135° (Table S8). Aromatic stacking was evaluated using ring-centroid separations ≤4.5 Å and interplanar-normal angles ≤30° or ≥150°. Ligand pose differences were assessed using RNA-aligned heavy-atom RMSD and ligand self-conformational RMSD, with symmetry-equivalent atom mappings considered where applicable (Table S9). Additional interaction-geometry and hydrogen-bond validation results are provided in Table S10.

### 2.6 ROBIN Binding-Profile Annotation and Structural-Class Transferability Analysis

The five consensus compounds were mapped to their experimentally determined nucleic acid-binding profiles in the ROBIN dataset.^20^ Target identities, structural-class annotations, number of active targets, and hit types (unique or shared) were obtained from the published dataset. The RNA targets were classified into five structural categories: hairpins, G-quadruplexes, pseudoknots, three-way junctions, and triple helices.

For each consensus compound, previously validated targets and their corresponding structural classes were identified from ROBIN annotations. Concordance with the hairpin architecture of SL4 was categorized as concordant for compounds active exclusively against hairpin targets, partially concordant for compounds active against hairpins and other structural classes, and discordant for compounds active exclusively against non-hairpin targets. Activity profiles were examined across both the 27 RNA targets and the complete 36-target panel. Because SARS-CoV-2 SL4 was not included among the ROBIN targets, these classifications represent prior structural-class activity rather than experimental evidence of binding to SL4.

To investigate structural-class transferability across the complete 2,003-compound library, compounds previously identified as active against at least one target within each RNA structural class were compared with compounds lacking the corresponding annotation. Comparisons were performed independently for the four SL4 regions using RxDock intermolecular scores (INTER) and two-sided Mann–Whitney U tests. Structural-class membership was nonexclusive because individual compounds could be active against targets belonging to multiple classes. For each RNA structural class, the mean INTER score across the four SL4 regions among class-associated compounds was compared with the corresponding mean target-level hit rate from the original ROBIN primary screening collection using Spearman rank correlation. Hit rates were expressed as percentages of compounds screened against the corresponding RNA targets, rather than as proportions of targets bound per compound. Statistical significance was assessed using a two-sided exact permutation test across all 120 possible rank permutations of the five structural classes.

To examine transferability beyond broad structural classification, local RNA secondary-structure features were annotated using the published structural representations of the 27 ROBIN RNA targets.^20^ Features corresponding to the non-canonical structural elements present in SL4 were identified from these published structures rather than through independent sequence-based secondary-structure prediction. Within the hairpin subset, compounds previously active against targets containing a given local structural feature were compared with compounds active against hairpin targets lacking that feature, using their INTER scores at the corresponding SL4 region. These comparisons evaluated whether prior activity against similar local RNA motifs was associated with favorable computational interactions at SL4.

Structural-class transferability was additionally assessed independently of docking using the experimental ROBIN screening matrix. Each of the 27 RNA targets was represented by its Z-score response profile across the 24,572 screened compounds, and pairwise target similarities were quantified using Spearman rank correlations. To reduce the influence of general compound responsiveness across RNA targets, each compound’s mean Z-score across the 27 targets was subtracted from its individual target responses before recalculating correlations. The resulting correlation distributions were compared between target pairs belonging to the same structural class and pairs belonging to different classes using a Mann–Whitney U test, with rank-biserial correlation reported as the effect-size measure. Because individual targets contributed to multiple pairwise comparisons, the corresponding significance estimates were interpreted as nominal and exploratory rather than as tests of independent observations. Associations involving experimental target hit rates were assessed using Spearman rank correlation.

### 2.7 Physicochemical Property Calculation, STaR Rule Assessment, and Chemical-Space Profiling

#### 2.7.1 Physicochemical Property Calculation and STaR Rule Assessment

The physicochemical characteristics of the selected SL4 ligands were evaluated in the context of established RNA-binding chemical space using the small molecules Targeting RNA (STaR) rules of thumb proposed by Allen group.^30^ Molecular descriptors were calculated from the canonical SMILES strings of the 2,003 compounds in the ROBIN library using RDKit.^31^ Compounds with SMILES strings that could not be parsed into valid molecular structures were excluded from subsequent calculations.

Four descriptors corresponding to the STaR criteria were calculated: the octanol–water partition coefficient (cLogP) using the Wildman–Crippen method (‘Descriptors.MolLogP’), molar refractivity (MR) using the Wildman–Crippen method (‘Descriptors.MolMR’),^32^ aromatic ring count (‘Lipinski.NumAromaticRings’), and relative polar surface area (rPSA). The latter was operationally defined as the ratio of topological polar surface area (‘Descriptors.TPSA’) to Labute’s approximate molecular surface area (‘Descriptors.LabuteASA’).^33,34^ Molecular weight, hydrogen-bond donor and acceptor counts, and rotatable-bond count were also calculated. Where corresponding properties were available in the ROBIN annotation dataset, the computed values were cross-checked for consistency.

Following Allen et al. (2024), compounds satisfying at least two of four criteria cLogP ≥ 1.5, MR ≥ 130, aromatic ring count ≥ 4, and rPSA ≤ 0.30 were classified as STaR-compliant, whereas compounds meeting one or none were classified as non-compliant. The frequency of compliance with each individual criterion and the composite rule set was determined across the successfully parsed ROBIN library. These analyses were used to characterize the physicochemical distribution of experimentally identified nucleic acid-binding compounds and to position the five selected SL4 candidates within that distribution. The relationship between STaR compliance and computed SL4 docking scores was evaluated by comparing RxDock intermolecular scores (INTER) between compliant and non-compliant compounds at each of the four SL4 regions using two-sided Mann–Whitney U tests. Associations between individual physicochemical descriptors and docking-score components were assessed using Spearman rank correlations. STaR compliance was additionally examined among compounds annotated as binders of different RNA structural classes within ROBIN using class-specific compliance frequencies and odds ratios. For the five consensus compounds, physicochemical properties were considered alongside the electronic descriptors obtained from density functional theory calculations (Section 2.4) and post-DFT re-docking results (Section 2.5). Because STaR classification is an empirical chemical-space descriptor, compliance was not interpreted as direct evidence of binding affinity or site-specific RNA recognition.

#### 2.7.2 Chemical-Space Profiling and Nearest-Neighbor Analysis

To characterize the structural similarity and chemical-space positioning of the five consensus compounds within the ROBIN library, nearest-neighbor analyses were performed using five complementary molecular representations: Morgan extended-connectivity fingerprints (ECFP4), RDKit topological fingerprints, MACCS structural keys, and continuous two-dimensional descriptors from RDKit and Mordred.^35^ Analyses were conducted using the 2,002 compounds with successfully parsed molecular structures. Morgan fingerprints were generated using a radius of two bonds and 2,048 bits (AllChem.GetMorganFingerprintAsBitVect), whereas RDKit topological fingerprints were generated using the default path-based method with 2,048 bits (Chem.RDKFingerprint). MACCS fingerprints were calculated using MACCSkeys.GenMACCSKeys. Molecular similarity was quantified using the Tanimoto coefficient, and the maximum similarity to another compound in the library, excluding self-comparisons, was retained as the nearest-neighbor similarity.

Continuous molecular descriptor spaces were constructed using RDKit version 2025.09.5;^31^ and Mordred version 1.2.0.^36^ For RDKit, all 217 available two-dimensional descriptors from Descriptors.descList were initially evaluated. Descriptors were converted to numeric values, and features containing more than 10% missing or non-finite values across the parsed library were excluded. Remaining missing values were imputed using the corresponding descriptor-column medians, followed by removal of near-zero-variance features (standard deviation ≤ 10⁻⁶). This procedure retained 205 valid RDKit descriptors. The same preprocessing strategy was applied to Mordred two-dimensional descriptors, yielding 1,304 retained features. Both descriptor matrices were subsequently standardized to zero mean and unit variance using StandardScaler.^37^ Nearest-neighbor distances in the standardized continuous descriptor spaces were calculated using Euclidean distance, with self-comparisons excluded. For each molecular representation, nearest-neighbor values were compared with their empirical distributions across the 2,002-compound library, and the five selected compounds were assigned percentile rankings. Higher fingerprint-similarity percentiles indicated greater similarity to the nearest library compound, whereas higher descriptor-distance percentiles indicated greater relative isolation in the corresponding standardized chemical space. Because fingerprint similarities and descriptor distances have opposite interpretations, their percentiles were evaluated separately rather than combined into a single similarity metric. Potential chemical liabilities were additionally examined using RDKit-based substructure screening for pan-assay interference compounds (PAINS) and potentially reactive functionalities.^38^ Structural alerts were interpreted as indicators of possible chemical or assay-related liabilities rather than definitive evidence of experimental interference. Chemical-space positioning, structural alerts, and STaR compliance were used as complementary descriptors of the selected ligands rather than direct measures of SL4 binding affinity.

### 2.8 Experimental Validation by To-Pro-3 Fluorescent Indicator Displacement Assay

#### 2.8.1 Compound Selection and Availability

Four of the five consensus compounds prioritized by the computational pipeline were purchased from ChemDiv (San Diego, CA, USA; supplier reported purities of 90-94%) and experimentally evaluated: 7641-0012, C273-0461, C177-0188, and C239-0053 (Cat. # 7641-0012, C273-0461, C177-0188, and C239-0053). Stock solutions were prepared at 20 mM in DMSO and diluted in binding buffer immediately before use.

#### 2.8.2 RNA Preparation

The SL4 RNA oligonucleotide (5’-GGG UGU GGC UGU CAC UCG GCU GCA UGC UUA GUG CAC UCA CGC CC-3’; 44 nt) was synthesized by SFC Co., Ltd. (Republic of Korea). The sequence corresponds to the SL4 construct used throughout the computational analyses. RNA was prepared in binding buffer containing 20 mM HEPES and 50 mM NaCl (pH 7.5), heated at 95 °C for 5 min, and immediately cooled on ice for 10 min before use.

#### 2.8.3 To-Pro-3 Displacement Assay

TO-PRO-3 iodide (Thermo Fisher Scientific, catalog no. T3605) was used as the fluorescent indicator. Folded SL4 RNA (10 nM) and TO-PRO-3 (50 nM) were incubated together in binding buffer for 5 min at room temperature. Test compounds were added as twofold serial dilutions, with a maximum final concentration of 125 µM for C273-0461 and 200 µM for the other three compounds. Samples were incubated for a further 30 min at room temperature. The final DMSO concentration was 2% (v/v) in all samples, including vehicle controls. Fluorescence was measured using an Infinite MPlex multimode plate reader (Tecan, Switzerland) with excitation at 600 nm and emission at 650 nm. For each compound series, fluorescence was expressed as a percentage of the mean fluorescence of the corresponding vehicle-treated SL4-TO-PRO-3 controls. Table S14 provides individual replicate readings and normalized values for the C273-0461 concentration series and selected control and comparison measurements.

#### 2.8.4 Fluorescence Interference and Assay-Control Experiments

To assess background fluorescence, each compound was measured alone and in the presence of SL4 RNA, with TO-PRO-3 omitted from both conditions (Figure S9). To assess direct effects on the indicator, TO-PRO-3 (50 nM) was incubated with 7641-0012, C239-0053, or C273-0461 at compound concentrations ranging from 0 to 200 µM in the absence of RNA. Fluorescence in this experiment was expressed as a percentage of the TO-PRO-3-only control (Figure S10). The effect of indicator concentration was examined for 7641-0012 and C239-0053 by varying TO-PRO-3 concentration (12.5, 25, 50, 100, and 200 nM) while holding SL4 RNA at 10 nM and the test compound at 200 µM (Figure S11). These measurements were performed in triplicate (n = 3). All controls were measured at the same excitation and emission wavelengths as the primary assay.

#### 2.8.5 Data Analysis

Fluorescence data were analyzed using GraphPad Prism 10. A variable-slope concentration–response curve was fitted to the combined normalized fluorescence data for C273-0461 across three independent experiments. The fitted midpoint was reported as the apparent IC₅₀ for the fluorescence response. The Hill slope was obtained from the same fit. Fluorescence measurements are presented as mean ± SD from three independent experiments unless otherwise indicated.

### 2.9 Focused Molecular Dynamics Characterization of C273-0461

#### 2.9.1 System Preparation and Molecular Dynamics Protocol

Molecular dynamics (MD) simulations were performed to characterize the interaction dynamics of C273-0461, which exhibited the clearest concentration-dependent To-Pro-3 displacement-like fluorescence response. Five systems were constructed: apo SL4 RNA and four C273-0461–SL4 complexes initialized from the highest-scoring post-DFT re-docked poses at TM1, TM2, the looped-out U12-associated region, and the apical loop (Section 2.5). These simulations were designed to investigate the persistence and rearrangement of alternative docking-defined interaction geometries rather than to estimate relative binding affinities or identify a unique experimental binding site.

The 44-nucleotide SL4 RNA was parameterized using the ff99bsc0χOL3 RNA force field (leaprc.RNA.OL3).^39^ C273-0461 was prepared from its DFT-optimized geometry, assigned AM1-BCC partial charges, and parameterized using the General Amber Force Field 2 (GAFF2; leaprc.gaff2), with missing parameters checked using parmchk2.^40^ The terminal 5’- and 3’-hydroxyl groups of RNA were retained. Each system was solvated in a rectangular box of OPC water with a minimum 10.0 Å solvent buffer and neutralized using 43 Na⁺ counterions with OPC-compatible monovalent-ion parameters.^41^ No additional bulk salt was introduced.

Energy minimization was performed in four stages comprising 2,000 cycles with 10.0 kcal mol⁻¹ Å⁻² positional restraints on solute heavy atoms, followed by 3,000 cycles with the same restraint strength, 3,000 cycles with restraints reduced to 2.0 kcal mol⁻¹ Å⁻², and 5,000 unrestrained cycles. Each stage used equal numbers of steepest-descent and conjugate-gradient minimization steps.

Systems were heated from 0 to 300 K over 100 ps under NVT conditions using a 2-fs timestep and a Langevin thermostat with a collision frequency of 5.0 ps⁻¹, while maintaining 5.0 kcal mol⁻¹ Å⁻² positional restraints on the solute. Equilibration was performed for 3.0 ns in five stages: 500 ps of restrained NVT equilibration, followed by 500 ps of NPT equilibration at the same restraint strength, 500 ps of NPT equilibration with restraints reduced to 2.0 kcal mol⁻¹ Å⁻², 1.0 ns with 0.5 kcal mol⁻¹ Å⁻² restraints, and 500 ps of unrestrained NPT equilibration at 300 K and 1.0 bar.

A single 500-ns unrestrained production trajectory was generated for each system using the GPU-accelerated pmemd.cuda_SPFP engine in AMBER 24,^42^ providing an aggregate production sampling time of 2.5 μs. Simulations were conducted under NPT conditions at 300 K and 1.0 bar with a 2-fs timestep. Long-range electrostatic interactions were treated using particle mesh Ewald with an 8.0 Å real-space nonbonded cutoff, and bonds involving hydrogen were constrained using SHAKE.^43,44^ Coordinates were saved every 10 ps for apo SL4 and every 20 ps for the four ligand-bound complexes. No independent production replicates were generated; consequently, the simulations were interpreted as comparative structural trajectories rather than replicate-based estimates of convergence or relative thermodynamic stability.

#### 2.9.2 Trajectory Processing and RNA Structural Analysis

Production trajectories were processed using CPPTRAJ (AmberTools). Periodic boundary artifacts were corrected using autoimage, and solvent molecules and counterions were excluded from structural analyses. Different temporal resolutions were used according to the properties examined.

Global conformational metrics were evaluated using all saved trajectory frames: 50,000 frames for apo SL4 at 10-ps intervals and 25,000 frames for each ligand-bound complex at 20-ps intervals. RNA backbone root-mean-square deviation (RMSD), radius of gyration (Rg), and ligand positional and self-conformational RMSDs were calculated from these full-resolution trajectories (Table S15; Figures 6A, S12, and S13.). For analyses requiring removal of global translation and rotation, structures were aligned to the corresponding initial RNA coordinates using the backbone heavy-atom selection :1-44@P,O3’,O5’,C3’,C4’,C5’.

RNA residue-level flexibility was evaluated from C3′ atom root-mean-square fluctuations (RMSF) across all 44 RNA residues. Changes in RNA flexibility associated with ligand placement were determined by subtracting the corresponding apo SL4 RMSF values from those obtained for each ligand-bound system (Table S15; Supplementary Figure S16).

Intermolecular native and nonnative contact dynamics were analyzed using all 25,000 frames recorded at 20-ps intervals for each ligand-bound complex (Table S16; Supplementary Figure S14). For comparative geometric analyses, trajectories were uniformly subsampled at 100-ps intervals, yielding 5,000 frames per system. These frames were used to evaluate aromatic stacking interactions (Table S17; Supplementary Figure S15) and tandem-mismatch interbase distance dynamics (Table S18). This approach preserved the available temporal resolution for global conformational and contact analyses while providing consistent sampling for geometric comparisons across systems.

#### 2.9.3 Ligand Positional, Conformational, and Intermolecular Contact Persistence Analyses

Ligand dynamics were characterized using positional and self-conformational RMSD measurements. Positional RMSD was calculated over the heavy atoms of C273-0461 (:45&!@H=) following RNA backbone alignment, using the nofit option for the ligand calculation. This metric describes ligand displacement and reorientation relative to the RNA scaffold. Ligand self-conformational RMSD was calculated by independently fitting the ligand heavy atoms, thereby characterizing changes in internal ligand conformation independently of overall translation and rotation relative to SL4.

Intermolecular RNA–ligand contacts were evaluated using the native contacts functionality in CPPTRAJ. Contacts were defined between RNA heavy atoms (:1-44&!@H=) and ligand heavy atoms (:LIG&!@H=) using a distance cutoff of 4.0 Å. The initial native-contact reference set was established from the first saved frame of each production trajectory, representing the solvent-equilibrated configuration following minimization and equilibration, rather than the original post-DFT docking pose. This yielded 51 initial native contacts for TM1, 12 for TM2, 51 for the U12-associated complex, and 97 for the apical complex. Nonnative contacts were defined as RNA– ligand heavy-atom pairs satisfying the same distance criterion during simulation but absent from the initial reference contact set.

Native-contact behavior was characterized using two complementary measures. Native-contact retention was calculated as the average number of initial RNA–ligand atom-pair contacts maintained during the trajectory, expressed as a percentage of the total contacts present in the first production frame. Contact persistence was determined as the percentage of analyzed trajectory frames containing at least one native contact. Both metrics were calculated across all 25,000 frames of each 500-ns ligand-bound trajectory.

Late-trajectory contact maintenance was evaluated from the mean number of retained native contacts during the final 100 ns of simulation, corresponding to the last 5,000 analyzed frames. Nonnative contacts were quantified separately to distinguish rearrangement of the original interaction network from the formation of alternative RNA–ligand contacts (Table S16; Supplementary Figure S14).

Large ligand positional RMSDs or reduced native-contact retention were interpreted as evidence of rearrangement or loss of the initial docking-defined interaction geometry rather than definitive evidence of complete ligand dissociation or reduced thermodynamic binding affinity.

#### 2.9.4 Tandem-Mismatch Contact Analysis

The conformational behavior of the TM1 and TM2 tandem-mismatch regions was evaluated in apo SL4 and all four ligand-bound systems through predefined interbase heavy-atom distances. The monitored TM1 contacts comprised G8(O6)–U37(N3), G8(N1)–U37(O2), C36(N4)–C9(N3), and C9(N4)–C36(N3). TM2 contacts comprised G18(O6)–U28(N3), G18(N1)–U28(O2), and C17(N4)–U29(O4).

For each contact, distance-based occupancy was determined as the percentage of analyzed frames in which the corresponding heavy-atom separation was within 3.5 Å. Analyses were performed using 5,000 uniformly sampled frames per trajectory at 100-ps intervals (Table S18). Because angular criteria were not applied, these occupancies were interpreted as distance-based base-pair contact persistence rather than geometrically validated hydrogen-bond occupancy.

#### 2.9.5 π-Stacking Analysis

Aromatic stacking interactions between C273-0461 and RNA nucleobases were characterized using ring-centroid distances and relative ring-plane orientations. Three aromatic systems of C273-0461 were considered: the thiophene ring (S1, C1, C2, C4, C5), imidazo[1,2-a]pyridine core (C3, C6, C7, C8, C9, C11, C12, N1, N2), and phenyl ring (C10, C13, C14, C15, C16, C17). Ring-plane normal vectors were obtained through least-squares plane fitting using corrplane in CPPTRAJ, interplanar angles were calculated using vectormath with the dotangle operation, and centroid separations were determined from geometric ring centroids.

An interaction was classified as geometrically consistent with π-stacking when the ring-centroid separation was within 4.5 Å and the angle between ring-plane normals was either within 30° or between 150° and 180°. Overall nucleobase-stacking occupancy was determined by considering interactions involving any of the three ligand aromatic systems, whereas individual ring-specific interactions were analyzed separately where appropriate. Occupancies were calculated using 5,000 frames sampled at 100-ps intervals across each 500-ns trajectory (Table S17; Supplementary Figure S15). These criteria were used to characterize persistent and transient aromatic interaction geometries rather than to quantify stacking interaction energies.

#### 2.9.6 Representative Structure Selection

Representative conformations of the ligand-bound systems were identified using hierarchical agglomerative clustering in CPPTRAJ based on the heavy atoms of the complete RNA–ligand complex (:1-45&!@H=) over the production trajectories. The centroid of the dominant cluster (c0) was selected as the representative structure for molecular visualization and structural interpretation.

These structures were used to illustrate representative conformational arrangements sampled during MD and were not interpreted as experimentally determined ligand-binding geometries.

## 3. Results

### 3.1 Multi-Region Virtual Screening

To test whether a binding region can be selected in advance of screening and whether rankings at that region reflect ligand–RNA interaction, all 2,003 ROBIN compounds were docked independently against four structurally distinct non-canonical regions of SARS-CoV-2 SL4, using the NMR solution structure (PDB 8CQ1) as the receptor: the two tandem mismatches TM1 and TM2, the looped-out U12 region, and the apical loop. These regions sample four distinct local three-dimensional environments within a single RNA hairpin. Docking of the complete library generated 8,012 ligand–region score records; complete compound-level scores and their component contributions are provided in Supplementary File 2. TOTAL-score distributions differed significantly among the four regions (Friedman χ²(3) = 4675.25, p < 0.001; all six pairwise Wilcoxon signed-rank comparisons significant after Bonferroni correction). The most favorable mean TOTAL score was observed at TM2 (−37.57 ± 7.23), followed by TM1 (−28.76 ± 6.27), the looped-out U12 region (−26.32 ± 7.19), and the apical loop (−21.65 ± 7.89), with values expressed in empirical RxDock score units (Figure 1A). The separation was also evident at the lower tail of the score distributions: 32.2% of the library received TOTAL scores below −40 score units at TM2, compared with 1.6% at TM1, 1.0% at the looped-out U12 region, and 0.5% at the apical loop (Figure S1; Table S3). These results indicate that the four SL4 regions support substantially different docking-score distributions under otherwise identical screening conditions.

**Figure 1.**
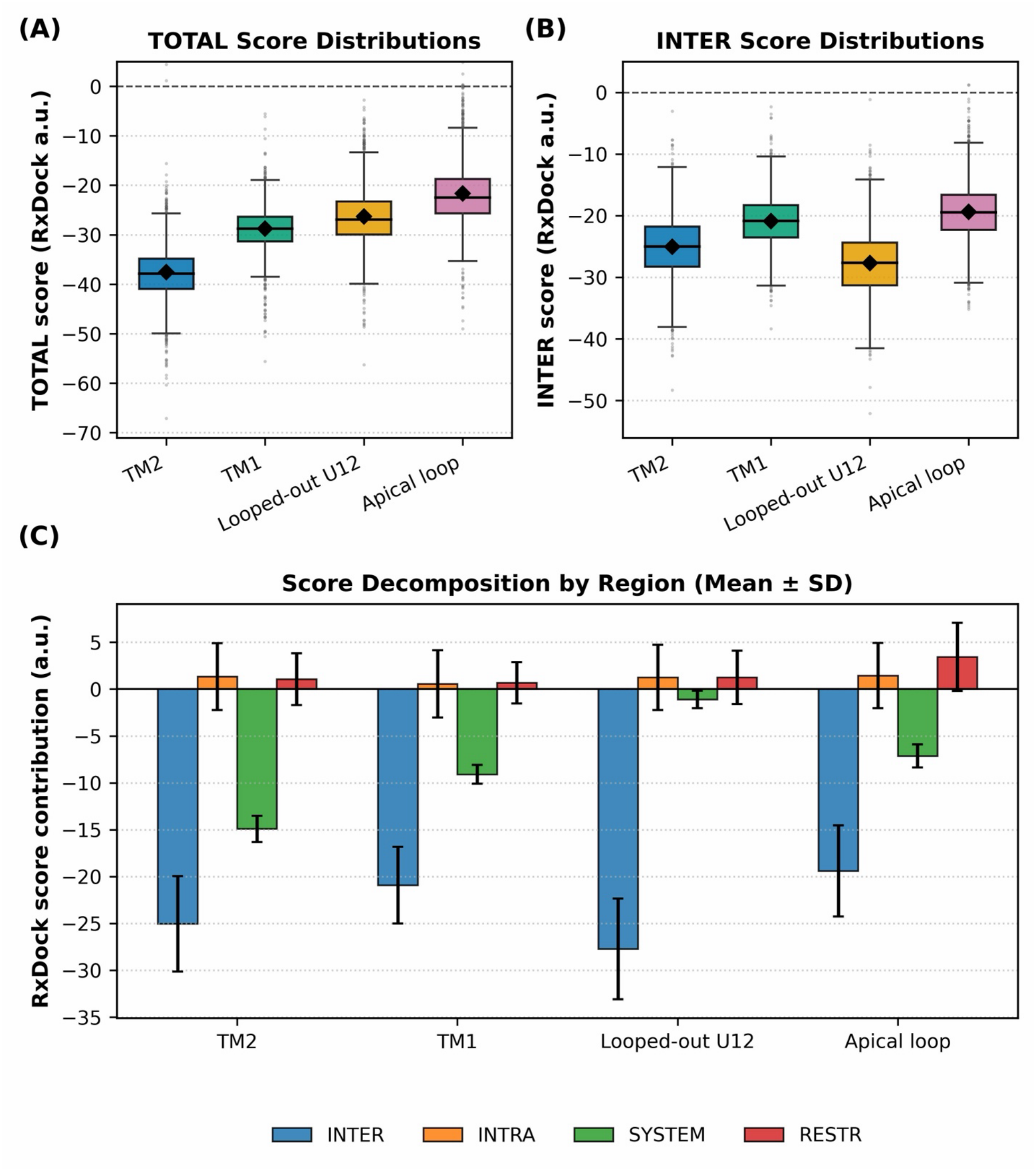
Library-wide RxDock score distributions and score decomposition across the four SL4 docking regions (n = 2,003 compounds per region). All scores are expressed in empirical RxDock score units. (A) Aggregate TOTAL-score distributions. TM2 showed the most favorable mean TOTAL score, followed by TM1, the looped-out U12 region, and the apical loop. (B) INTER-score distributions, for which the looped-out U12 region showed the most favorable mean ligand–RNA intermolecular scoring contribution. Black diamonds indicate means; boxes represent the interquartile range with the median shown by the central line; whiskers extend to 1.5 × IQR. (C) Mean ± SD decomposition of the top-level RxDock score into INTER, INTRA, SYSTEM, and RESTR contributions across the 2,003 compounds at each region. RESTR represents the cavity-grid restraint contribution, whereas SYSTEM is a separate scoring branch. More negative values indicate more favorable score contributions.

Cavity size and ensemble variability followed the same regional ordering. Accessible cavity volumes decreased from TM2 (938 Å^3^) to TM1 (759 Å^3^), the looped-out U12 region (631 Å^3^), and the apical loop (553 Å^3^; Table S2), whereas structural variability within the deposited NMR ensemble increased along the same sequence, with mean pairwise heavy-atom RMSDs of 0.93 Å for TM2, 1.18 Å for TM1, 1.86 Å for U12, and 3.71 Å for the four-residue apical-loop selection used in the regional comparison (Supplementary File 1). The apical region therefore combined the greatest conformational variability with the least favorable mean TOTAL score. This concordance between cavity size, ensemble definition, and aggregate scores is consistent with site-dependent differences in the pocket environments sampled in this SL4 structure. It also makes the aggregate ordering appear physically interpretable, which is the assumption the following score decomposition tests.

Decomposition of the RxDock scores showed that the aggregate TOTAL score did not identify the region with the most favorable ligand–RNA intermolecular scoring contribution. The looped-out U12 region exhibited the most favorable mean INTER score (−27.72 score units), followed by TM2 (−25.05), TM1 (−20.92), and the apical loop (−19.40; Figure 1B), producing a different regional ordering from TOTAL. The distinction between TM2 and U12 was particularly informative. Mean INTRA values were similar at TM2 (+1.33 score units) and U12 (+1.25 score units), as were their mean RESTR contributions (+1.06 and +1.25 score units, respectively). In contrast, SYSTEM differed markedly, averaging −14.91 score units at TM2 and −1.11 score units at U12 (Figure 1C). Thus, although U12 exhibited a mean INTER contribution that was 2.67 score units more favorable than that of TM2, the substantially more favorable SYSTEM contribution at TM2 reversed the ordering of the aggregate TOTAL scores. RESTR represents the cavity-grid restraint contribution, whereas SYSTEM is a separate RxDock scoring branch and was not interpreted as direct ligand–RNA interaction energy. These findings show that regional preferences inferred from aggregate docking scores can differ from those inferred from the intermolecular scoring component alone. Importantly, RxDock scores are empirical scoring-function outputs and were not interpreted as physical binding free energies.

Cross-region analysis further showed that broad scoring trends were shared among sites while individual compounds underwent substantial re-ranking. Pairwise Pearson correlations between TOTAL scores ranged from r = 0.747 to 0.809, whereas Spearman rank correlations were lower, ranging from ρ = 0.476 to 0.620 (Figure S2). Component-wise Pearson correlations were lower for INTER (approximately 0.477–0.553) than for INTRA (approximately 0.727–0.779), showing that ligand-intrinsic contributions can increase apparent cross-region agreement in the aggregate score. Because TOTAL additionally includes SYSTEM and RESTR, the observed cross-region correlations cannot be assigned to any single component. The lower rank correlations nevertheless demonstrate substantial site-dependent reordering of individual compounds and support multi-region prioritization rather than reliance on a single predefined docking region.

Ranking compounds by TOTAL within each region identified six compounds, approximately 0.30% of the 2,003-compound library, that ranked within the top 10 at all four sites (Table S4). Two were not carried forward: C239-0048, a close structural analogue of C239-0053 offering limited additional chemical diversity, and NCGC00263100-01, excluded for its substantially greater molecular size and conformational flexibility (MW 532; 10 rotatable bonds). Compound 7641-0012 was added as a near-consensus candidate, ranking third at TM2, second at TM1, second at the looped-out U12 region, and eleventh at the apical loop. The resulting five cross-region candidates, namely 327693, 7641-0012, C273-0461, C177-0188, and C239-0053, were carried forward for DFT geometry optimization and site-specific re-docking. Because this selection was made on aggregate scores, it inherits the component dependence described above.

Compound 327693 was the highest-ranked ligand at TM2, TM1, and the looped-out U12 region and ranked second at the apical loop, giving a mean TOTAL score of −56.59 RxDock score units, 6.99 units more favorable than the next-ranked selected compound, 7641-0012 (Table 1). The five selected compounds nevertheless differed in the relative contributions of INTER, INTRA, SYSTEM, and RESTR across the four sites (Figure S3). For example, 327693 exhibited the most favorable mean INTER contribution among the selected compounds (−27.73 score units) and the smallest mean RESTR contribution (+0.31 score units), whereas the remaining candidates displayed distinct score-component profiles despite similarly high cross-region rankings. These differences motivated subsequent electronic characterization of the five compounds by DFT (Section 3.2).

**Table 1.** RxDock TOTAL scores (empirical score units) and per-region rankings of the five selected cross-region candidates. Ranks are shown in parentheses out of 2,003 screened compounds. Scores are displayed to two decimal places; ranks were assigned using the full-precision RxDock TOTAL scores.

| **Compound** | **TM2** | **TM1** | **Looped-out U12** | **Apical loop** | **Mean TOTAL score** |
|---|---|---|---|---|---|
| 327693 | −67.08 (1) | −55.62 (1) | −56.28 (1) | −47.36 (2) | **−56.59** |
| 7641-0012 | −58.98 (3) | −50.55 (2) | −48.62 (2) | −40.24 (11) | **−49.60** |
| C273-0461 | −56.05 (7) | −49.58 (4) | −47.24 (7) | −44.48 (4) | **−49.34** |
| C177-0188 | −56.37 (6) | −46.58 (9) | −45.88 (8) | −42.70 (6) | **−47.89** |
| C239-0053 | −55.52 (9) | −46.55 (10) | −48.26 (3) | −40.57 (9) | **−47.72** |

### 3.2 Electronic Characterization by DFT

To compare the intrinsic electronic properties of the five selected compounds, each ligand was subjected to density functional theory geometry optimization and harmonic frequency analysis at the ωB97XD/def2-TZVP level. All five structures converged to stationary points without imaginary frequencies, confirming local minima on the calculated gas-phase potential-energy surfaces. Optimization and thermochemical details are provided in Table S5.

Frontier-orbital energies showed substantial variation across the set, with HOMO–LUMO gaps ranging from 4.39 to 8.75 eV (Table 2). Compounds 327693, 7641-0012, and C177-0188 exhibited comparatively wide gaps of 8.75, 8.01, and 7.73 eV, respectively, whereas C239-0053 and C273-0461 showed narrower gaps of 4.39 and 4.63 eV. The LUMO energies of the wide-gap group were close to zero (+0.07, −0.25, and +0.28 eV), whereas those of C239-0053 and C273-0461 were substantially lower at −3.50 and −4.03 eV. The narrower gaps of C239-0053 and C273-0461 were accompanied by more spatially distributed frontier orbitals across their conjugated frameworks (Figure 2; Figure S4).

**Figure 2.**
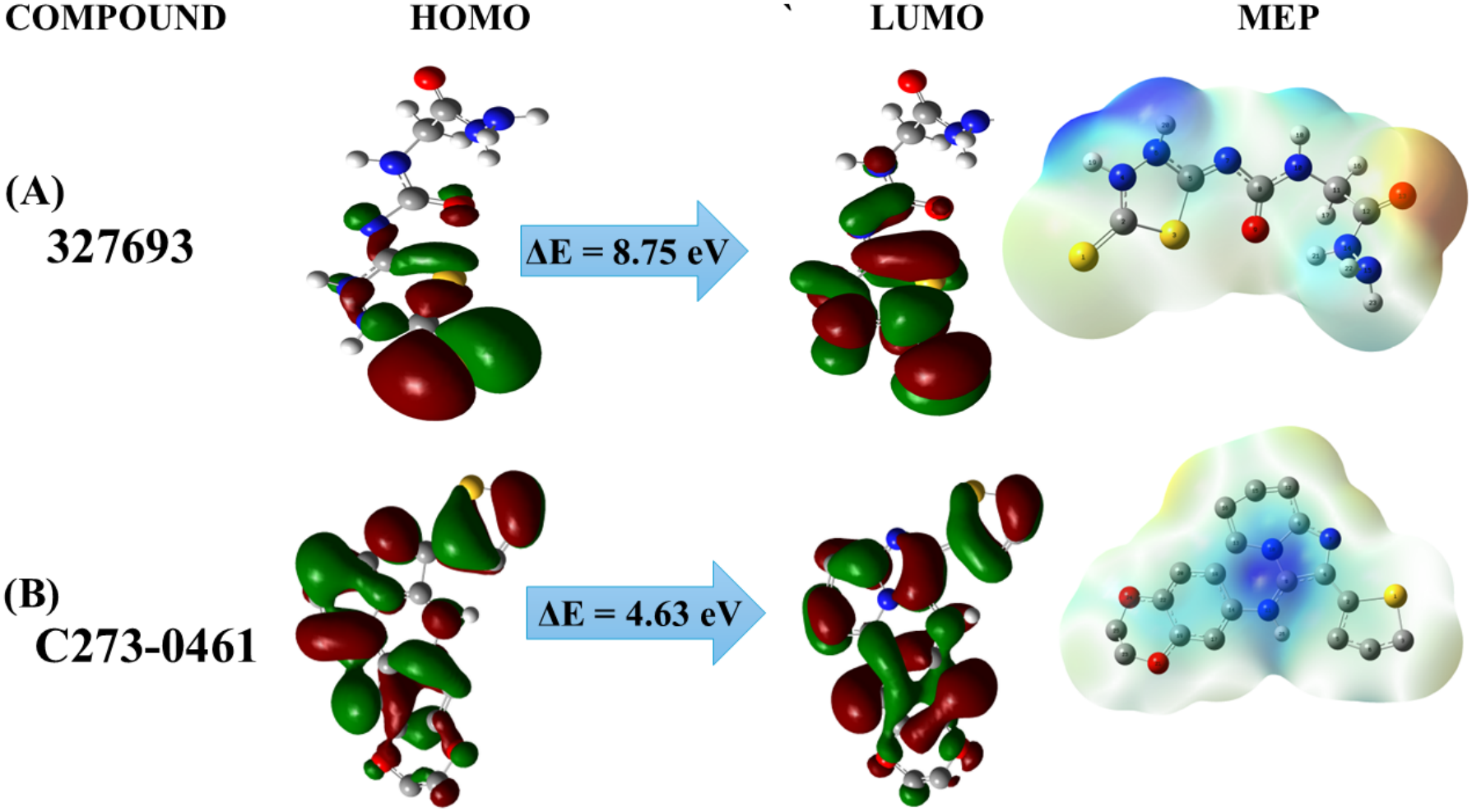
Frontier molecular orbitals and molecular electrostatic potential surfaces of representative wide- and narrow-gap compounds calculated at the ωB97XD/def2-TZVP level. (A) 327693, with a HOMO–LUMO gap of 8.75 eV. (B) C273-0461, with a HOMO–LUMO gap of 4.63 eV. Red and green denote opposite orbital phases and do not represent charge. For MEP surfaces, red and blue indicate relatively electron-rich and electron-deficient regions, respectively.

**Table 2.** Frontier-orbital energies and derived reactivity descriptors of the five selected cross-region candidates (ωB97X-D/def2-TZVP, gas phase). ΔE, HOMO–LUMO gap; η, chemical hardness; ω, electrophilicity index.

| **Compound** | **HOMO (eV)** | **LUMO (eV)** | **ΔE (eV)** | **Dipole (D)** | **Polarizability (a.u.)** | **η (eV)** | **ω (eV)** |
|---|---|---|---|---|---|---|---|
| **327693** | −8.68 | +0.07 | 8.75 | 4.79 | 156.70 | 4.38 | 2.12 |
| **7641-0012** | −8.26 | −0.25 | 8.01 | 10.00 | 253.36 | 4.01 | 2.27 |
| **C177-0188** | −7.44 | +0.28 | 7.73 | 2.63 | 270.12 | 3.86 | 1.66 |
| **C239-0053** | −7.89 | −3.50 | 4.39 | 5.31 | 312.59 | 2.19 | 7.40 |
| **C273-0461** | −8.65 | −4.03 | 4.63 | 1.69 | 376.42 | 2.31 | 8.69 |

The derived global reactivity descriptors followed the same broad separation. C239-0053 and C273-0461 showed lower chemical hardness values (2.19 and 2.31 eV, respectively) and higher electrophilicity indices (7.40 and 8.69 eV) than the three wider-gap compounds, for which hardness ranged from 3.86 to 4.38 eV and electrophilicity from 1.66 to 2.27 eV. These quantities were used only for relative comparison within the present compound set. Because the calculations were performed in the gas phase with a basis set lacking diffuse functions, LUMO-based electron affinities and descriptors derived from them, particularly for orbitals lying close to zero energy, should not be interpreted as absolute electron-attachment properties.

Polarizability increased across the set from 156.70 atomic units (a.u.) for 327693 to 376.42 a.u. for C273-0461, broadly reflecting differences in molecular size and electronic extent. Dipole moments showed a different ordering, ranging from 1.69 D for C273-0461 to 10.00 D for 7641-0012. C273-0461 therefore combined the highest polarizability with the lowest permanent dipole moment among the five compounds, whereas 327693 exhibited the lowest polarizability and an intermediate dipole moment of 4.79 D. These differences indicate distinct intrinsic electronic distributions that could influence the balance of dispersion, electrostatic, and directional interactions with RNA, but they do not by themselves establish a particular binding mode or affinity. Because the calculations were performed in the gas phase, the absolute dipole moments may change in aqueous solution and in the electrostatic environment of RNA and were therefore interpreted comparatively.

Molecular electrostatic potential surfaces further illustrated differences in charge distribution across the ligand set (Figure 2; Figure S4). Electron-rich and electron-deficient regions were distributed differently among the five compounds, with heteroatom-containing regions providing localized electrostatic features and the more extensively conjugated ligands showing broader redistribution of potential across their molecular surfaces. These maps were treated as qualitative descriptors of electronic organization rather than as direct predictors of SL4 recognition. The electronic differences identified here were subsequently compared with post-DFT re-docking and experimental behavior to determine whether any of these intrinsic molecular properties were associated with the observed interaction profiles.

### 3.3 Post-DFT Re-Docking

To examine the effects of ligand geometry refinement on predicted RNA recognition, the five DFT-optimized compounds were re-docked into all four SL4 regions using the focused RxDock protocol (Section 2.5). Because the re-docking procedure employed ligand-specific cavities and the aggregate docking score includes contributions beyond direct ligand–RNA interactions, comparisons focused primarily on the intermolecular score (INTER), supplemented by van der Waals (VDW), residue-contact, hydrogen-bond, and geometric analyses. Complete scores for all 20 complexes are provided in Table S6 and Supplementary File 3.

Following DFT optimization and re-docking, 11 of the 20 complexes exhibited more favorable INTER scores, with the overall mean changing from −24.56 to −25.79 (mean ΔINTER = −1.22 RxDock score units). The response was region-dependent (Figure 3). The looped-out U12 region showed the largest mean improvement (ΔINTER = −2.87), followed by TM2 (−2.00) and TM1 (−0.45), whereas the apical loop showed a slight deterioration (+0.42). The largest improvements occurred for C177-0188 (−27.63 to −36.28) and 327693 (−32.44 to −41.02) at U12. Conversely, C239-0053 became less favorable at the same region (−27.55 to −22.45). VDW scores improved in only 5 complexes, with a mean ΔVDW of +2.01, indicating that changes in intermolecular scoring were not consistently accompanied by more favorable van der Waals contributions.

**Figure 3.**
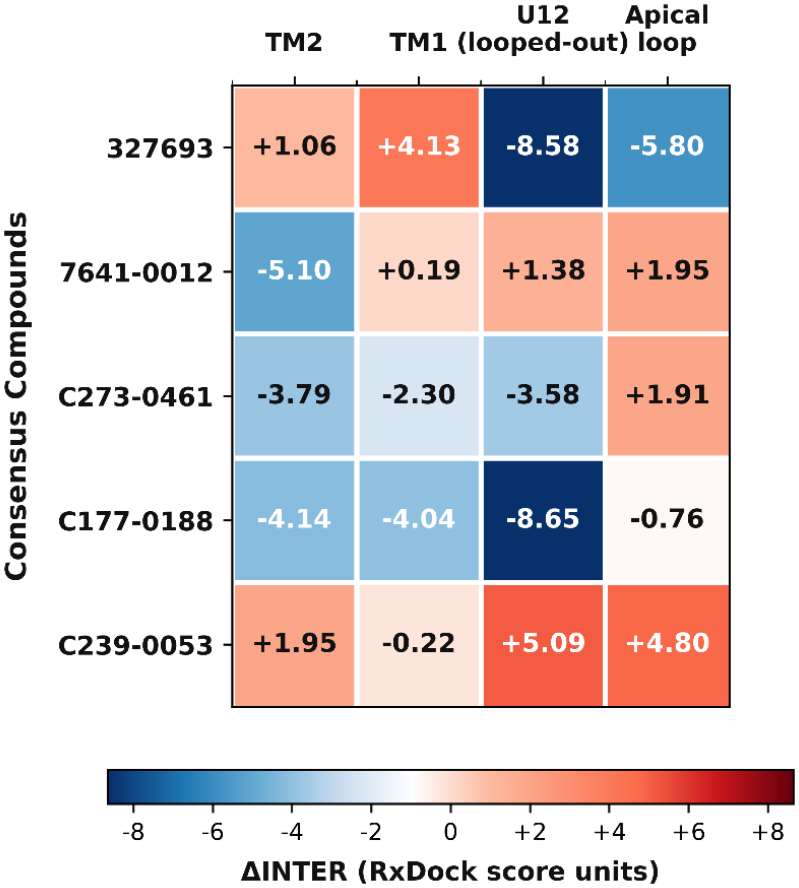
Changes in intermolecular docking scores following DFT geometry optimization and re-docking. Heatmap of ΔINTER (post-DFT − pre-DFT) for five compounds across TM2, TM1, the looped-out U12 region, and the apical loop. Negative (blue) and positive (red) values indicate more and less favorable post-DFT intermolecular scores, respectively. 11 of 20 complexes showed improved scores, with a mean ΔINTER of −1.22 RxDock score units.

Residue-contact analysis showed substantial regional differences (Table S7). Of the 123 initial ligand–RNA residue contacts identified using a 4.5 Å heavy-atom cutoff, 91 (74.0%) were retained after re-docking; 32 were lost, and 32 new contacts formed. Contact conservation was highest at U12 (29/30, 96.7%) and lowest at TM2 (19/40, 47.5%), compared with TM1 (27/32, 84.4%) and the apical loop (16/21, 76.2%). Thus, the U12 region largely preserved its residue-contact environment, whereas TM2 showed more extensive rearrangements. At TM2, C273-0461 and C177-0188 converged on a common five-residue contact footprint (C17, G18, G19, U29, and A30), while 7641-0012 retained all six original contacts. In contrast, C273-0461 preserved all seven initial contacts at U12 despite substantial changes in ligand geometry, indicating that contact conservation does not necessarily imply pose similarity. Representative post-DFT interaction geometries are shown in Figure 4 and Figures S5–S8.

**Figure 4.**
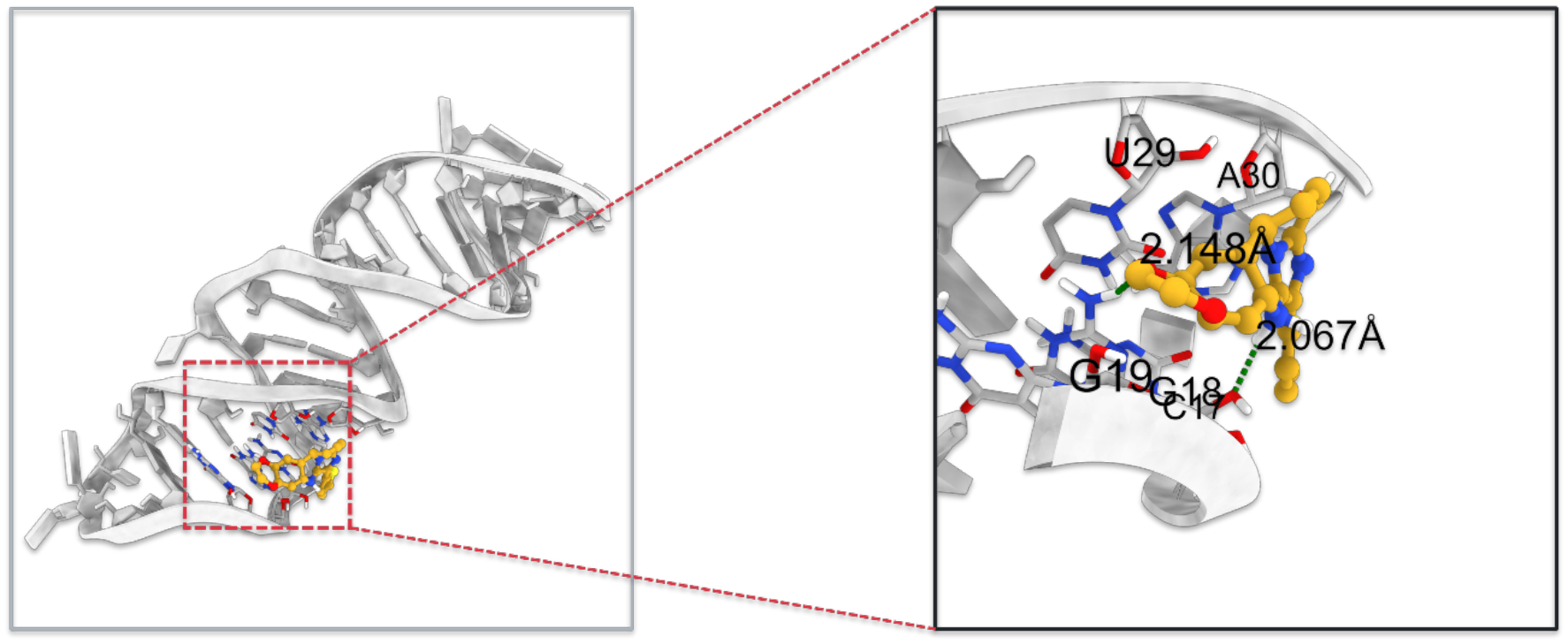
Representative post-DFT docking pose of C273-0461 at the TM2 region of SARS-CoV-2 SL4 RNA. The left panel shows the predicted ligand position within SL4, with the interaction region highlighted. The enlarged view shows C273-0461 (gold) and neighboring RNA residues (gray).

Hydrogen-bond analysis further showed substantial rearrangement of directional interactions (Table S8). Using strict donor–acceptor geometry and chemical-validity criteria, the total number of hydrogen bonds increased from 32 to 38 after re-docking. However, only 9 original hydrogen-bond identities were retained; 23 were lost and 29 new interactions were identified. Regionally, hydrogen-bond counts increased from 8 to 10 at TM2, 8 to 9 at TM1, and 10 to 14 at U12, but decreased from 6 to 5 at the apical loop. At TM2, C273-0461 formed two validated hydrogen bonds with G18 (Figure 4), whereas 7641-0012 formed none despite a more favorable INTER score (−28.69 to −33.79). These observations indicate that improved docking scores do not necessarily correspond to increased hydrogen-bond numbers or conservation of the original interaction network. Independent ChimeraX^45^ visualization identified 48 candidate hydrogen bonds compared with 38 strict computational assignments; the latter were retained for quantitative comparisons (Table S10).

Geometric comparisons supported the contact analysis (Table S9). The smallest RNA-aligned pose changes occurred for 327693 at U12 (0.58 Å) and 7641-0012 at TM2 (0.82 Å). In contrast, C273-0461 and C177-0188 exhibited substantial pose rearrangements at TM2, with RMSDs of 12.66 and 14.13 Å, respectively. Notably, C273-0461 retained all seven initial U12 contacts despite a pose RMSD of 7.11 Å and self-RMSD of 5.85 Å, emphasizing that similar residue-contact footprints can accommodate markedly different ligand conformations. Two unusually short heavy-atom contacts below 2.40 Å observed for C177-0188 at U12 before refinement were absent after re-docking (Table S10), although their removal does not independently establish improved binding energetics.

Collectively, these results show compound- and region-dependent sensitivity of predicted RNA–ligand interactions to the combined geometry-refinement and re-docking procedure. The U12 region showed the greatest mean improvement in INTER scores and the highest residue-contact conservation, whereas TM2 exhibited more extensive structural rearrangements. Importantly, favorable scoring changes did not consistently correspond to improved VDW contributions, additional hydrogen bonds, or preservation of the original binding geometry. Because ligand geometry and cavity definitions were both modified, these differences cannot be attributed exclusively to DFT optimization. Rather, they highlight the sensitivity of static RNA docking predictions to structural preparation and sampling, motivating subsequent evaluation of interaction persistence using explicit-solvent molecular dynamics.

### 3.4 Structural Class Annotation and Transferability to SL4

The five selected compounds were previously identified as active against nucleic acid targets in the ROBIN dataset, but none had been experimentally evaluated against SARS-CoV-2 SL4, which was not included among the 27 targets in the original screening panel.^20^ Their selection therefore represents an attempt to repurpose, computationally, compounds with prior nucleic acid–binding activity toward a structurally distinct RNA target. We investigated whether the structural class of a compound’s previously validated targets provided useful information about its predicted recognition of SL4. This was assessed by comparing structural-class annotations with docking performance across the complete 2,003-compound library and by examining experimental ROBIN binding profiles and SL4 fluorescence responses for the five selected compounds.

Compounds previously validated against RNA hairpins did not score more favorably at SL4 than compounds without hairpin annotations, despite SL4 itself adopting a hairpin architecture. Across the full library, mean INTER differences at the four SL4 regions ranged from +0.13 to +0.24 RxDock score units, that is, marginally less favorable for the hairpin-annotated set, and none reached statistical significance (two-sided Mann–Whitney U tests). Compounds associated with pseudoknot and three-way-junction targets did show modestly more favorable scores, with mean INTER values across the four regions of −23.91 and −23.87 score units, respectively, compared with −23.09 and −23.20 for compounds lacking the corresponding annotations (Table S11). Because these differences were not restricted to particular SL4 motifs, they did not establish specific recognition of shared structural features.

To investigate whether these differences reflected the general screening responsiveness of the original ROBIN targets, structural-class-associated docking scores were compared with experimental primary-screen hit rates. Pseudoknot and three-way-junction targets showed the highest reported mean target-level hit rates, corresponding to 0.85% and 0.79% of the primary screening collection, respectively, whereas hairpin targets showed the lowest rate (0.47%). These percentages represent the proportions of screened compounds producing positive responses against individual targets, rather than the proportions of RNA targets bound by individual compounds. Consistent with this distinction, the corresponding compounds were active against an average of 2.63, 3.68, and 2.34 RNA targets, respectively, within the ROBIN panel (Table S11; Supplementary File 4). Across the five structural classes, mean primary-screen hit rate showed a strong inverse rank association with mean composite SL4 INTER score (Spearman ρ = −0.90; exact two-sided permutation p = 0.0833). Given the small number of structural classes, this relationship was interpreted as exploratory rather than statistically significant. The observed trend is consistent with differences in source-target screening responsiveness contributing to class-associated docking patterns, but it does not establish intrinsic motif ligandability or transferable binding specificity.

Further annotation of local RNA structural features did not substantially improve the predictive value of broad structural classes. Using the published structural representations of the 27 ROBIN RNA targets, local motifs resembling SL4 structural elements were examined for associations with docking performance. Compounds associated with hairpin targets containing comparable local features did not consistently exhibit more favorable INTER scores at the corresponding SL4 regions. In particular, compounds previously active against targets containing an annotated looped-out pyrimidine showed no significant scoring advantage at the SL4 U12-associated region (mean difference +0.50 RxDock score units). These findings suggest that similarity in local secondary-structure annotation alone is insufficient to predict favorable computational interactions within the distinct three-dimensional environments of SL4.

To assess structural-class transferability independently of docking scores, experimental ROBIN screening profiles were compared across the 27 RNA targets. Each target was represented by its Z-score response profile across the 24,572 screened compounds, and target-pair similarities were evaluated using Spearman rank correlations. Correlations calculated from the original Z-scores were broadly positive, including a median correlation of 0.42 between targets belonging to different structural classes, consistent with a shared component of compound responsiveness across targets. To reduce this contribution, each compound’s mean response across the analyzed RNA targets was subtracted before recalculating target-pair correlations. Following this adjustment, targets belonging to the same structural class exhibited modestly similar experimental response profiles (median ρ = 0.200, interquartile range 0.040–0.361; 111 target pairs), whereas targets from different classes showed little overall similarity (median ρ = −0.011, interquartile range −0.110 to 0.123; 240 target pairs). The distributions differed substantially (nominal Mann–Whitney p = 1.9 × 10⁻¹⁷; rank-biserial r = 0.56), although the significance estimate requires caution because comparisons sharing individual targets are not statistically independent. Considerable heterogeneity remained within structural classes: correlations between hairpin targets ranged from −0.099 to +0.573, and some cross-class target pairs exhibited greater similarity than many hairpin–hairpin pairs. Moreover, 91 of the 111 within-class comparisons involved hairpin targets, reflecting unequal class representation in ROBIN. Thus, structural classification was associated with modest differences in experimental binding-profile similarity but did not reliably identify compounds with shared target preferences.

The ROBIN annotations of the five selected compounds provide a direct illustration of these limitations (Table 3). Compounds 327693 and C239-0053 were each active against a single hairpin target, RRE2B_MeA and Pro_wt, respectively. In contrast, 7641-0012 was active against three G-quadruplex targets (EWSR1, NRAS, and TERRA), whereas C177-0188 was associated exclusively with the AKTIP G-quadruplex. Compound C273-0461 exhibited the broadest activity profile, with positive responses against seven RNA targets, comprising six hairpins and the MALAT1 triple helix, as well as two DNA G-quadruplex targets, BCL2 and CKIT. Thus, C273-0461 was associated with nine targets across three structural categories in the complete ROBIN panel. Its seven RNA-target activities placed it near the upper end of the library’s RNA-target activity distribution (Supplementary File 4). This broader activity profile was not restricted to hairpin architectures or even to RNA targets.

**Table 3.** *ROBIN binding annotations and SL4 structural-class concordance of the five selected* compounds. Numbers in parentheses indicate the number of targets within each structural class.

| **Compound** | **ROBIN target(s)** | **Target structural class** | **No. of targets** | **Hit type** | **Concordance with SL4** |
|---|---|---|---|---|---|
| 327693 | RRE2B_MeA | Hairpin | 1 | Unique | Concordant |
| C239-0053 | Pro_wt | Hairpin | 1 | Unique | Concordant |
| C273-0461 | BCL_XL, BCL_XL_SS, FGFR, HBV, KLF6_mut, KLF6_wt, MALAT1, BCL2, CKIT | Hairpin (6), triple helix (1), G-quadruplex (2) | 7 RNA + 2 DNA | Shared | Partially concordant |
| 7641-0012 | EWSR1, NRAS, TERRA | G-quadruplex (3) | 3 | Shared | Discordant |
| C177-0188 | AKTIP | G-quadruplex (1) | 1 | Unique | Discordant |

Note: Target identities and structural-class assignments were obtained from the ROBIN dataset.<sup>20</sup> BCL2 and CKIT are DNA targets; all other listed targets are RNA targets. Hit type distinguishes compounds active against a single target (unique) from those active against multiple targets (shared) within the complete screening panel. Structural concordance was evaluated with respect to the SL4 hairpin architecture. Because SL4 was not included in the original ROBIN screening collection, these annotations do not establish experimental activity against SL4.

C273-0461 also produced the clearest concentration-dependent decrease in TO-PRO-3 fluorescence in the subsequent SL4 assay (Section 3.6), although this response did not independently establish direct binding affinity or identify a specific SL4 binding site. Conversely, the previously hairpin-associated compound C239-0053 produced fluorescence enhancement rather than a conventional displacement response, whereas the G-quadruplex-associated compound 7641-0012 also increased reporter fluorescence, partly reflecting compound-dependent modulation of TO-PRO-3. C177-0188 showed no clear concentration-dependent displacement response, and 327693 was not experimentally evaluated. Accordingly, prior structural-class activity did not consistently predict the qualitative fluorescence responses observed in the SL4 assay.

The diversity of binding profiles among structurally related compounds further illustrates the limited predictive value of broad architectural classification. C273-0461, C177-0188, and C239-0053 share a related 3-(arylamino)imidazo[1,2-*a*]pyridine framework, yet their ROBIN activity profiles differed substantially. Whereas C273-0461 was active against 9 targets across the full RNA and DNA panel, C177-0188 and C239-0053 were each associated with only 1 target. Related compounds, including C239-0048 and C325-0312, also exhibited restricted ROBIN activity profiles. These differences suggest that relatively small structural variations can accompany substantial changes in nucleic acid target recognition, although the available data do not establish which individual substituents determine those differences. Chemical-alert screening identified potentially assay-interfering structural features in 327693, including an acyl hydrazide and a 2-mercapto-1,3,4-thiadiazole motif, whereas C273-0461 did not match the applied alert filters. Such alerts indicate possible assay liabilities rather than experimentally demonstrated interference.

Taken together, these analyses indicate that prior experimental activity against a particular nucleic acid structural class provides limited predictive information about intermolecular docking scores at SARS-CoV-2 SL4. Where associations were observed, for pseudoknot and three-way-junction annotations, they were small and not specific to any SL4 motif. Although targets within the same structural class exhibited modestly greater similarity in experimental screening responses than targets from different classes, substantial heterogeneity remained. The contrasting ROBIN annotations and SL4 fluorescence responses among the five selected compounds further indicate that shared architectural features alone are insufficient to predict target-specific activity. Structural-class information may therefore support chemical-library organization and hypothesis generation but did not substitute for direct experimental evaluation against this RNA target.

### 3.5 Physicochemical Rule Compliance and Chemical-Space Positioning of SL4 Ligands

#### 3.5.1 STaR Rule Compliance and Its Relationship with SL4 Docking Scores

To evaluate whether cross-region docking consensus favored physicochemical properties associated with RNA-binding molecules, the STaR rules of thumb were applied to 2,002 successfully parsed compounds from the ROBIN library.^30^ Of these, 568 (28.4%) satisfied at least two of the four STaR criteria (Table S12). Compliance varied substantially among individual thresholds: cLogP ≥ 1.5 was satisfied by 84.7% of compounds, whereas the relative polar surface area (rPSA), aromatic ring count, and molar refractivity (MR) criteria were met by 16.3%, 12.6%, and 2.8%, respectively.

Among the five consensus SL4 candidates, C177-0188, C273-0461, and C239-0053 satisfied two STaR criteria and were classified as compliant, whereas 7641-0012 satisfied one and 327693 satisfied none (Table 4). All three compliant compounds met the lipophilicity and aromatic-ring criteria, indicating that cross-region docking consensus selected compounds with differing physicochemical characteristics.

**Table 4.** Physicochemical properties and STaR compliance of five consensus SL4 compounds.

| **Compound** | **cLogP** | **MR** | **Aromatic rings** | **TPSA (Å<sup>2</sup>)** | **rPSA** | **Criteria met** | **STaR** |
|---|---|---|---|---|---|---|---|
| 327693 | −1.06 | 56.51 | 1 | 122.03 | 1.30 | 0/4 | Non-compliant |
| 7641-0012 | 3.50 | 96.69 | 2 | 61.77 | 0.42 | 1/4 | Non-compliant |
| C177-0188 | 4.76 | 98.62 | 4 | 60.93 | 0.40 | 2/4 | Compliant |
| C273-0461 | 4.58 | 99.22 | 4 | 47.79 | 0.32 | 2/4 | Compliant |
| C239-0053 | 4.95 | 92.09 | 4 | 42.47 | 0.32 | 2/4 | Compliant |

Note: STaR compliance requires satisfying at least two of four criteria. Relative polar surface area (rPSA) was calculated as TPSA/LabuteASA using RDKit. MR, molar refractivity; TPSA, topological polar surface area.

Across the full library, STaR compliance was not consistently associated with more favorable SL4 intermolecular docking scores. Differences between compliant and non-compliant compounds did not reach significance at TM2 (p = 0.55), TM1 (p = 0.19), or the looped-out U12 region (p = 0.069; two-sided Mann–Whitney U tests). At the apical loop, compliant compounds showed a modest scoring advantage (mean INTER: −20.09 versus −19.13 RxDock score units; p = 9.3 × 10⁻⁵), but the difference was smaller than one score unit and was not reproduced across the other regions. Given the size of the library, a difference of this magnitude reaches statistical significance without indicating a meaningful scoring preference.

Compliance frequencies were broadly similar among compounds associated with four RNA structural classes (26.7–31.6%), whereas triple-helix-associated compounds showed greater compliance (39.7%; OR = 1.82, p = 1.1 × 10⁻⁵). However, this enrichment could not be attributed solely to structural architecture because ROBIN targets and their associated compounds were heterogeneous.

Individual physicochemical descriptors showed additional distinctions between docking-score components. At TM2, hydrogen-bond donor count (Spearman ρ = −0.286) and aromatic ring count (ρ = −0.207) correlated with more favorable INTER scores, whereas cLogP showed negligible association (ρ = −0.016). Molecular weight and MR correlated positively with TOTAL scores (ρ = +0.210 to +0.224) but showed weaker associations with INTER (ρ = −0.093 to −0.120). Rotatable-bond count was also positively associated with INTRA (ρ = +0.368). These findings further illustrate that physicochemical properties influence different scoring components differently. Overall, STaR compliance characterized the RNA-binding chemical space represented in ROBIN but did not consistently predict favorable intermolecular scores across SL4.

#### 3.5.2 Chemical-Space Distribution and Structural Relationships of Consensus Ligands

The chemical-space positions of the five consensus compounds were examined using Morgan ECFP4, RDKit topological fingerprints, MACCS keys, and standardized Mordred and RDKit descriptor representations (Table 5; Table S13; Supplementary File 4). These complementary approaches showed substantial differences in nearest-neighbor proximity within ROBIN. Compound 327693 was comparatively isolated, with nearest-neighbor similarity percentile ranks of 4.6 and 1.3 under Morgan and RDKit fingerprints, respectively. Its nearest-neighbor distance percentile ranks were correspondingly high in Mordred (97.7) and RDKit descriptor (98.2) spaces. In contrast, C239-0053 exhibited high structural similarity to existing library members, with percentile ranks of 99.3 and 98.0 under Morgan and RDKit fingerprints, respectively. The remaining compounds occupied intermediate positions, illustrating the dependence of chemical-space characterization on molecular representation.

**Table 5.**
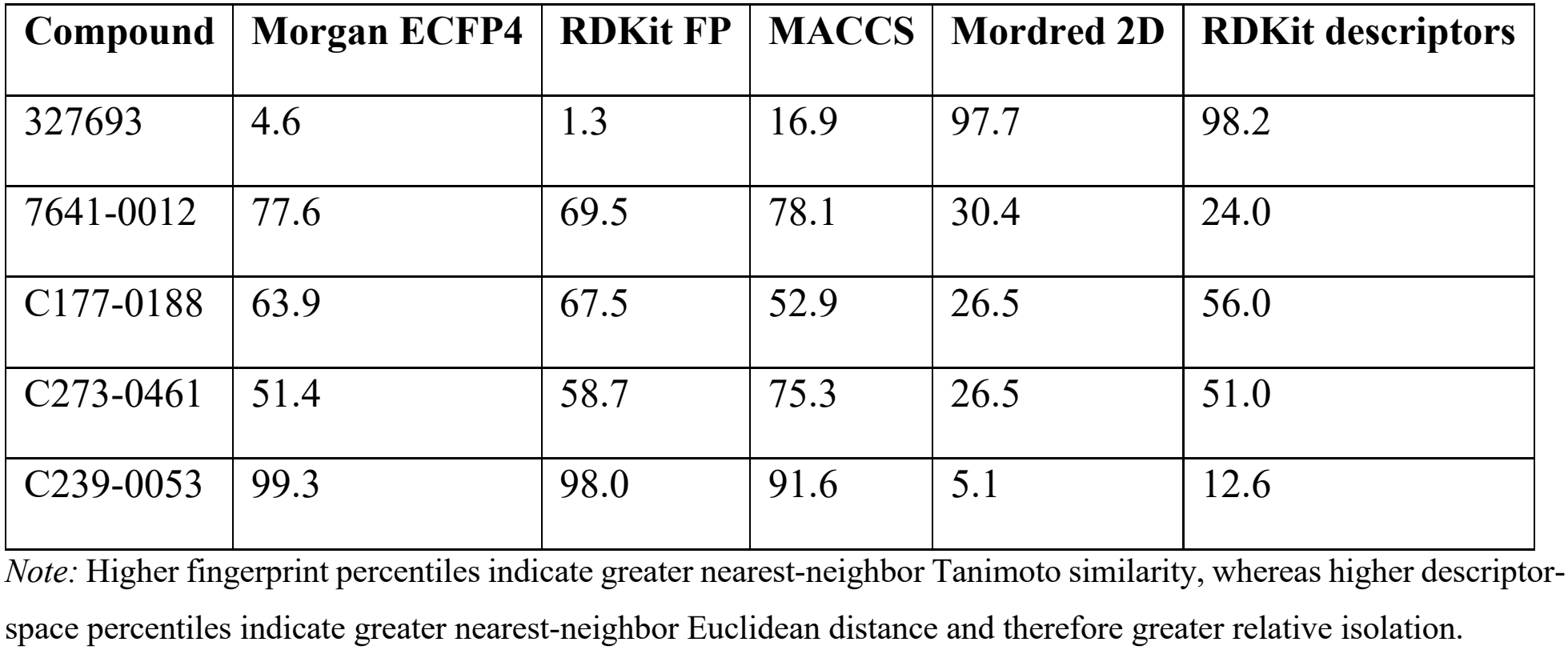
Nearest-neighbor percentile rankings of selected compounds within ROBIN chemical space.

Chemical similarity was not necessarily accompanied by comparable experimental activity profiles. C273-0461, C177-0188, and C239-0053 share a related 3-(arylamino)imidazo[1,2-*a*]pyridine scaffold and satisfy the same two STaR criteria, yet their ROBIN binding profiles differ substantially (Section 3.4). C273-0461 was active against 9 nucleic acid targets, whereas C177-0188 and C239-0053 were each associated with a single target. Thus, shared scaffold membership and physicochemical compliance did not reliably predict experimental target-response profiles.

Substructure-alert screening identified potentially reactive or assay-interfering motifs in 327693, including an acyl hydrazide and a 2-mercapto-1,3,4-thiadiazole motif, whereas C273-0461 did not match the applied filters. These alerts indicate potential liabilities rather than confirmed assay interference. Together with its prior nucleic acid activity, STaR compliance, and intermediate chemical-space positioning, C273-0461 represented a reasonable candidate for further experimental investigation. It subsequently produced the clearest concentration-dependent decrease in fluorescence in the SL4 assay (Section 3.6), although this observation does not establish direct binding affinity or specificity.

These analyses show that physicochemical rules and molecular similarity provide complementary information for candidate characterization but have limited ability to predict target-specific RNA recognition. Their primary value in the present study is to contextualize the selected chemical matter and highlight the importance of experimental evaluation beyond docking scores and general molecular descriptors.

### 3.6 Experimental Validation by Fluorescent Indicator Displacement

To experimentally evaluate whether the computationally prioritized compounds engage SL4 RNA, four consensus compounds (7641-0012, C273-0461, C177-0188, and C239-0053) were examined using a TO-PRO-3 fluorescent indicator displacement (FID) assay. Compound 327693 was excluded because it was not commercially available during the study. To-Pro-3 exhibits weak fluorescence in solution but becomes strongly fluorescent upon association with structured nucleic acids. Ligand-induced changes in the fluorescence of the RNA–dye complex may therefore reflect displacement of the dye or alteration of the RNA-bound dye environment. The fluorescence responses of the SL4–To-Pro-3 complex were measured over increasing compound concentrations. The four compounds produced three qualitatively distinct response profiles (Figure 5).

**Figure 5.**
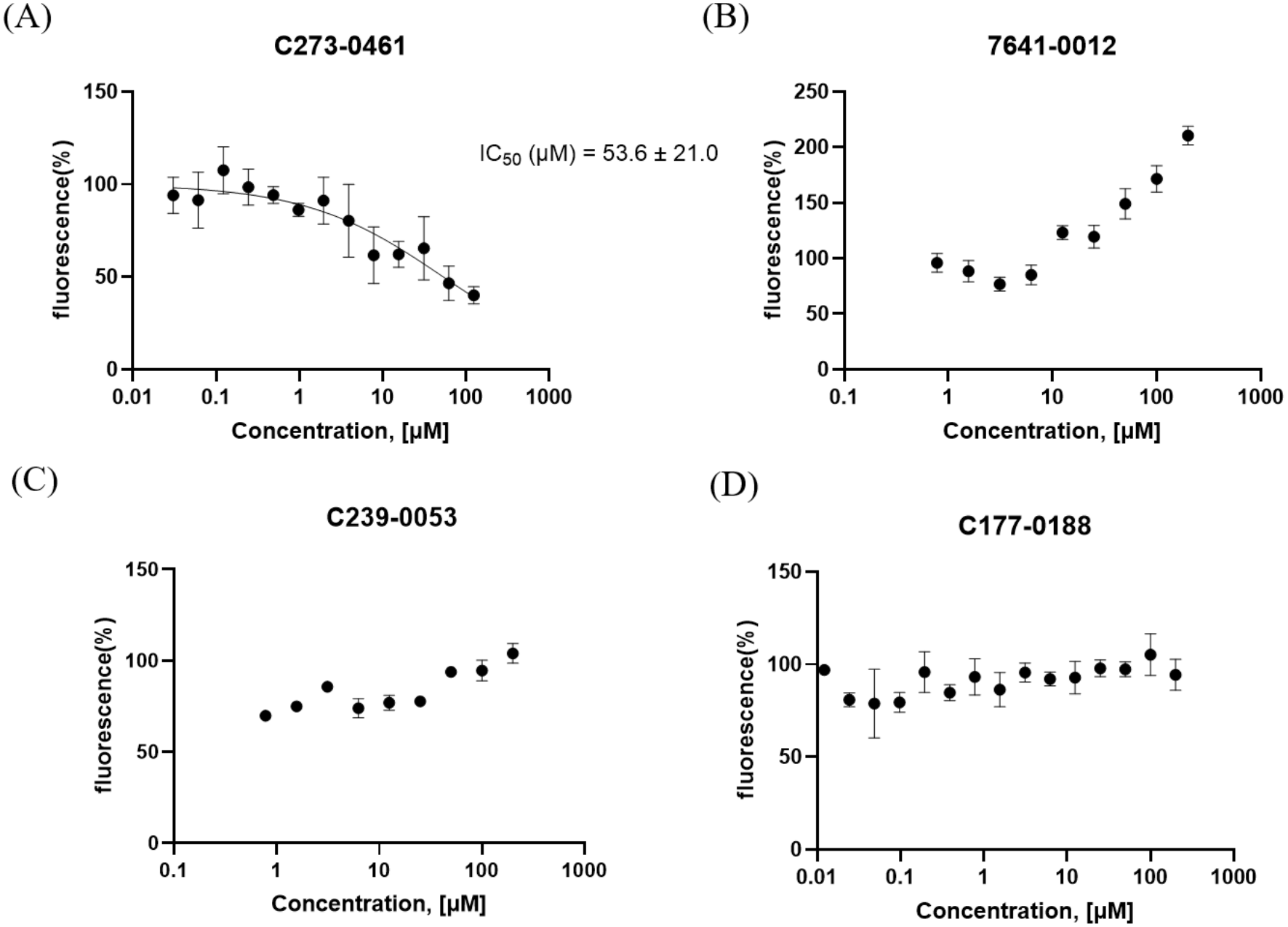
Concentration-dependent fluorescence responses of four selected compounds in the TO-PRO-3-based SARS-CoV-2 SL4 RNA assay. SL4 RNA (10 nM) was preincubated with To-Pro-3 (50 nM) and subsequently treated with increasing concentrations of (A) C273-0461, (B) 7641-0012, (C) C239-0053, and (D) C177-0188. Fluorescence intensities were normalized to the vehicle-treated RNA–To-Pro-3 control (100%). Points represent the mean normalized fluorescence from three independent experiments, and error bars indicate SD. The curve in panel A shows the variable-slope fit to the combined C273-0461 data.

To assess potential fluorescence interference, each compound was first examined in the absence of To-Pro-3, either alone or in the presence of SL4 RNA. Neither condition produced substantial fluorescence at the excitation and emission wavelengths used (Figure S9), indicating that intrinsic compound fluorescence or fluorescence arising from compound–RNA mixtures contributed minimally to the measured signals.

C273-0461 was the only compound that produced a concentration-dependent decrease in fluorescence of the SL4–TO-PRO-3 mixture (Figure 5A). The combined fit yielded an apparent IC₅₀ of 53.6 µM and a Hill slope of −0.53. In the absence of RNA, C273-0461 increased TO-PRO-3 fluorescence at higher compound concentrations (Figure S10C). The decrease observed in the RNA-containing assay is consistent with a displacement-like response, although the measurement does not establish a binding affinity or identify the binding site.

In contrast, 7641-0012 and C239-0053 produced concentration-dependent increases in fluorescence (Figure 5B and 5C). To investigate whether these responses resulted from interactions with SL4 RNA or direct effects on the indicator, additional fluorescence interference controls were performed. Both compounds increased TO-PRO-3 fluorescence in the absence of SL4 RNA (Figure S10A and S10B). To further examine the contribution of To-Pro-3 to these responses, the indicator concentration was varied while maintaining fixed SL4 RNA and compound concentrations. Fluorescence intensity increased with increasing TO-PRO-3 concentration for both compounds (Figure S11). Taken together, these findings suggest that the fluorescence increases were primarily associated with compound-dependent modulation of TO-PRO-3 fluorescence rather than conventional displacement of RNA-bound dye.

C177-0188 showed no clear concentration-dependent fluorescence response over the investigated concentration range (Figure 5D). Fluorescence intensity remained relatively unchanged with increasing compound concentration, and no binding or inhibition parameters were determined. Although the absence of a displacement response does not exclude interactions with SL4 RNA at sites distinct from the indicator-binding region, C177-0188 provided no detectable evidence of indicator displacement under the experimental conditions.

The experimental results were subsequently considered alongside the computational predictions and previously reported ROBIN binding annotations. C273-0461, which exhibited the clearest concentration-dependent fluorescence decrease, was previously associated with multiple nucleic acid targets, including RNA hairpins and a triple helix, as discussed in Section 3.4. This observation supports its potential interaction with the SL4 hairpin. Furthermore, post-DFT re-docking predicted directional hydrogen-bond interactions between C273-0461 and the TM2 region of SL4 (Figure 4). Although the fluorescence assay cannot determine the specific binding site, the experimental response is consistent with the computationally predicted RNA engagement.

In contrast, C177-0188, previously annotated in ROBIN as a G-quadruplex binder, did not exhibit a detectable concentration-dependent displacement response. The fluorescence increases observed for 7641-0012 and C239-0053 were primarily associated with dye-dependent effects, preventing reliable assessment of their RNA-binding potential using this assay.

Overall, the experimental findings identify C273-0461 as the most promising SL4 RNA-binding candidate among the four compounds evaluated, with an apparent IC_50_ of 53.6 ± 21.0 µM. These findings provide preliminary experimental support for the computational screening results. Further orthogonal binding assays will be valuable for determining its binding affinity and validating the predicted interaction with the TM2 region.

### 3.7 Molecular Dynamics Simulations Reveal Site-Dependent Interaction Persistence of C273-0461 with SL4 RNA

To evaluate the dynamic persistence of predicted C273-0461–SL4 interactions, 500-ns all-atom molecular dynamics (MD) simulations were performed for complexes initialized at TM1, TM2, the looped-out U12-associated region, and the apical loop, alongside an apo SL4 reference, providing 2.5 μs of aggregate sampling. Ligand displacement, contact persistence, aromatic stacking, and RNA conformational dynamics were examined to assess the stability and rearrangement of the initial docking configurations rather than relative binding affinities or experimentally occupied sites.

#### 3.7.1 Ligand Positional Stability and RNA–Ligand Contact Persistence

C273-0461 exhibited pronounced region-dependent positional dynamics (Figure 6A). Following RNA-backbone alignment, the apical and U12-associated complexes showed lower mean ligand positional RMSDs of 7.25 ± 2.40 and 8.13 ± 1.46 Å, respectively, compared with TM2 (22.21 ± 10.32 Å) and TM1 (25.21 ± 13.87 Å). In contrast, ligand self-conformational RMSDs remained relatively low (0.41–1.03 Å across the four complexes; Supplementary Figure S13; Table S15), indicating that movement and reorientation relative to RNA contributed more strongly to positional deviations than intramolecular conformational changes. Native-contact analysis further distinguished the four trajectories (Figure 6B; Table S16). Native contacts were defined as intermolecular RNA–ligand heavy-atom pairs within 4.0 Å in the first saved production frame following equilibration, yielding initial contact counts of 51 for TM1, 12 for TM2, 51 for the U12-associated complex, and 97 for the apical complex. The U12-associated and apical trajectories retained, on average, 21.26% and 28.96% of their respective initial contact sets, compared with 3.69% for TM1 and 0.34% for TM2. At least one native contact was present in 99.82% and 98.71% of frames for the U12-associated and apical complexes, respectively, compared with 19.47% and 1.82% for TM1 and TM2. Neither mismatch-initialized complex retained native contacts during the final 100 ns. Nevertheless, TM1 and TM2 maintained non-native RNA–ligand contacts averaging 15.08 and 35.03 per frame, respectively, indicating substantial reorganization of their initial interaction networks rather than necessarily complete ligand dissociation (Supplementary Figure S14). During the final 100 ns, the U12-associated and apical complexes retained mean native-contact counts of 10.20 and 11.10, corresponding to 20.00% and 11.45% of their initial contact sets, respectively. At least one native contact was present in 99.98% and 93.68% of frames during this final interval. These observations indicate greater preservation of portions of the starting interaction networks in the U12-associated and apical trajectories, although both systems underwent interaction rearrangements during simulation.

**Figure 6.**
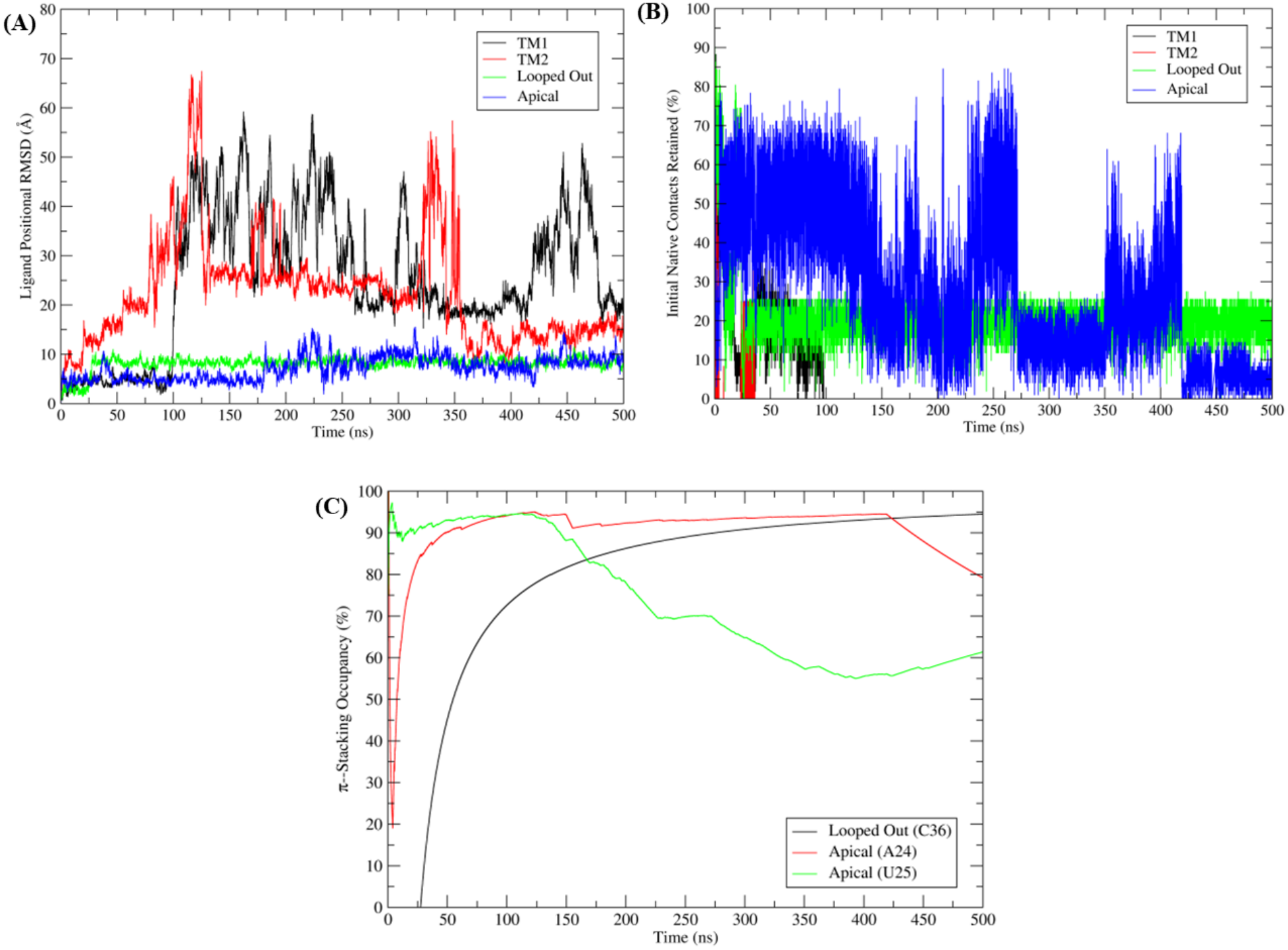
Site-dependent positional dynamics, native-contact retention, and aromatic stacking interactions of C273-0461 with SARS-CoV-2 SL4 RNA during 500-ns MD simulations. (A) RNA-backbone-aligned ligand positional RMSD across the four initially docked regions **(B)** Percentage of native RNA–ligand heavy-atom contacts retained during each trajectory, normalized to the initial contact count defined from the first saved production frame using a 4.0 Å cutoff. The plotted values represent the fraction of initial contacts retained at each analyzed frame, rather than the percentage of frames containing at least one native contact (C) Time-dependent aromatic π-stacking occupancies involving C36 in the U12-associated complex and A24/U25 in the apical complex.

#### 3.7.2 Region-Specific Aromatic Stacking Interactions

Aromatic stacking occupancies differed markedly between regions and tracked the differences in contact persistence described above (Figure 6C; Table S17). In the complex initiated at the loop-out U12-associated region, the phenyl ring of C273-0461 maintained stacking with C36 in 94.48% of analyzed frames, with a mean centroid separation of approximately 3.87 Å. Occupancy increased from 72.6% during the first 100 ns to approximately 99.9–100% in subsequent intervals (Supplementary Figure S15). Direct stacking with the looped-out U12 nucleotide was not detected under the applied geometric criteria, indicating that this persistent interaction involved a neighboring nucleobase rather than the extruded uridine. The apical complex exhibited substantial but dynamically changing stacking interactions with A24 and U25, with overall occupancies of 79.18% and 61.36%, respectively. A24 stacking remained above 90% through the first 400 ns but decreased to 18.5% during the final 100 ns, whereas U25 occupancy increased to 84.8% over the final interval after declining during the preceding period (Figure 6C; Supplementary Figure S15). These changes indicate redistribution of aromatic interactions rather than preservation of a fixed stacking geometry. Stacking with C9 at TM1 and C17 at TM2 was infrequent (0.16% and 2.14%, respectively), consistent with their greater ligand displacement and reduced native-contact persistence. The trajectory initiated at U12 was therefore characterized by persistent C36 stacking, whereas the apical trajectory displayed a more dynamic A24/U25 interaction network.

#### 3.7.3 Global RNA Dynamics and Residue-Specific Flexibility

RNA backbone RMSD and radius of gyration (*R*g) analyses showed differences in global conformational behavior among the simulated systems (Supplementary Figure S12; Table S15). TM1 exhibited the highest mean backbone RMSD (5.69 Å), whereas the apo, TM2, U12-associated, and apical systems showed lower values of 4.09, 3.50, 3.94, and 3.87 Å, respectively. Mean Rg values ranged from 18.73 Å at TM1 to 20.29 Å in the U12-associated complex, indicating modest differences in RNA compactness without independently establishing relative thermodynamic stability. Per-residue fluctuation analysis showed spatially heterogeneous responses to the different initial ligand placements (Figure 7A; Supplementary Figure S16). Relative to apo SL4, the U12-associated complex showed a modest reduction in mean RNA RMSF (ΔRMSF = −0.16 Å), whereas TM1, TM2, and apical complexes exhibited increases of +0.22, +0.28, and +0.26 Å, respectively. Within the U12-associated trajectory, C36 showed reduced fluctuation (−0.20 Å), whereas the looped-out U12 nucleotide became more flexible (+1.59 Å). Therefore, the lower overall fluctuation in this complex did not represent uniform stabilization of the bulged region. Similarly, the apical trajectory displayed opposing local responses, including increased C23 fluctuation (+2.28 Å) and reduced U25 fluctuation (−0.49 Å). These observations indicate that ligand-associated conformational changes were localized and were not fully captured by global RMSD or Rg measurements.

**Figure 7.**
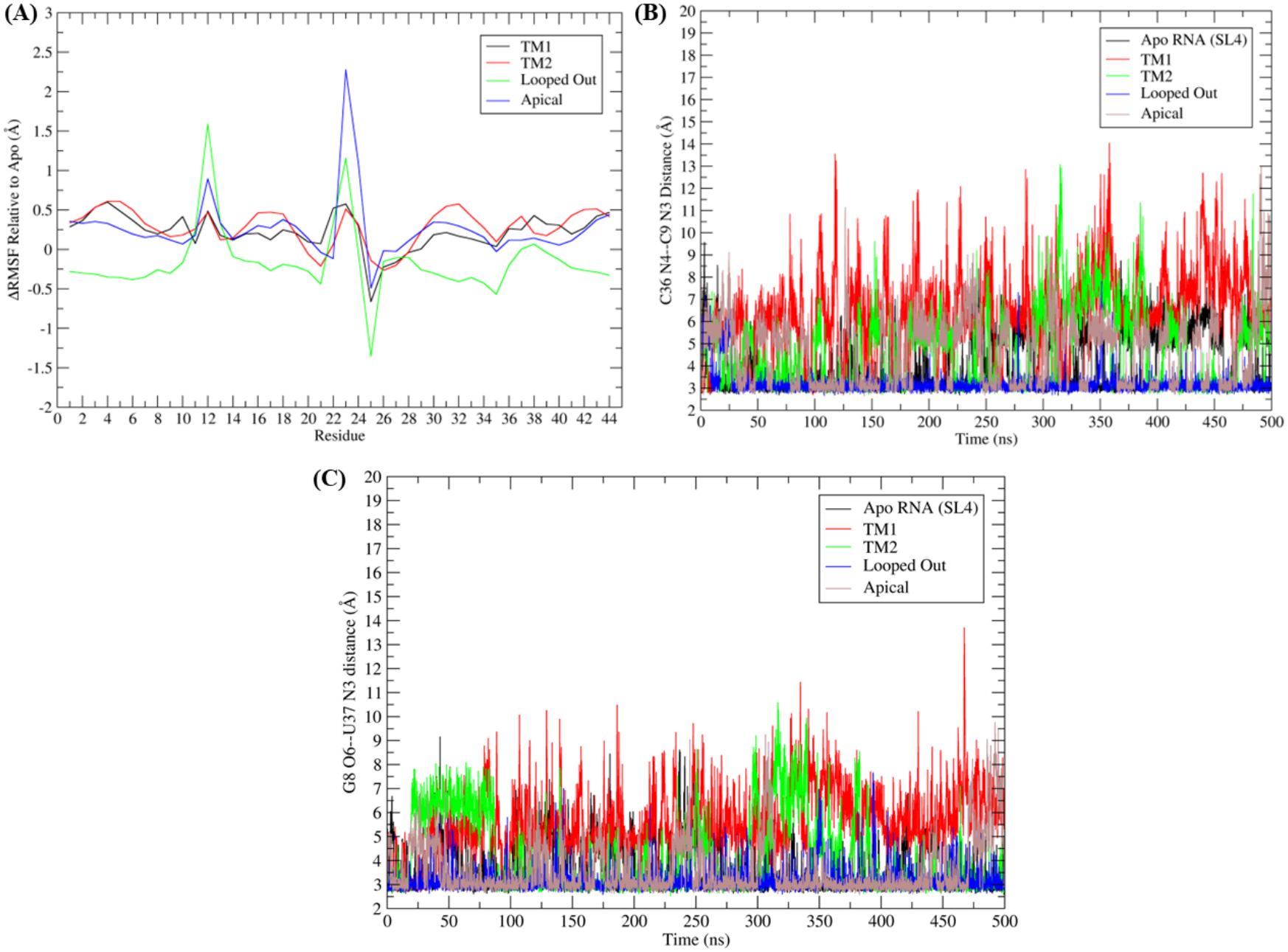
RNA residue-level flexibility and tandem-mismatch contact dynamics of SL4 in the presence of C273-0461. (A) Per-residue RNA fluctuation differences (ΔRMSF = RMSF_complex − RMSF_apo) for the four ligand-bound systems relative to apo SL4. Negative values indicate reduced fluctuations. (B) Time-resolved C36 N4–C9 N3 distance associated with the TM1 C9•C36 mismatch. (C) Time-resolved G8 O6–U37 N3 distance associated with the adjacent G8•U37 wobble pair. Panels B and C show distance trajectories rather than occupancy percentages. Contact occupancies were calculated using a ≤3.5 Å heavy-atom cutoff (Table S18) and should not be interpreted as angle-validated hydrogen bonds.

#### 3.7.4 Tandem-Mismatch Base-Pair Dynamics

To examine whether ligand placement influenced the non-canonical mismatch architecture, interbase heavy-atom distances were monitored across TM1 and TM2, with particular attention to the C9•C36 mismatch and the adjacent G8•U37 wobble pair (Figure 7B and 7C; Table S18). Geometric contact occupancy was defined using a heavy-atom distance cutoff of ≤3.5 Å without an angular criterion and therefore does not represent strictly validated hydrogen bonding.

The C36 N4–C9 N3 contact was maintained in 52.68% of frames for apo SL4, increasing to 91.52% in the U12-associated complex but decreasing to 8.84% at TM1 (Figure 7B). A similar trend was observed for the G8 O6–U37 N3 contact, with occupancies of 65.22% for apo SL4, 88.04% for U12, and 6.88% for TM1 (Figure 7C). Thus, the U12-associated trajectory exhibited greater persistence of these monitored TM1 base-pair geometries, whereas the TM1-initialized trajectory showed substantial disruption.

The increased persistence of these contacts coincided with high-occupancy stacking between C273-0461 and C36, suggesting a possible local structural relationship between ligand positioning and mismatch geometry. However, this association does not establish a causal allosteric mechanism. Furthermore, G18•U28 wobble contacts at TM2 remained highly persistent across all five trajectories despite extensive rearrangement of the TM2-initialized ligand configuration (Table S18), indicating that loss of an initial ligand–RNA interaction pattern does not necessarily imply disruption of the underlying RNA base-pair architecture.

#### 3.7.5 Integrated Interpretation of MD Results

The simulations indicate that the interaction persistence of C273-0461 depends strongly on the initial SL4 docking region. The trajectories initiated at the looped-out U12-associated region and the apical loop retained greater portions of their starting interaction patterns than those initiated at TM1 and TM2, with persistent C36 stacking and dynamic A24/U25 rearrangements providing distinct structural signatures (Figures 6–7). These observations complement the re-docking analysis (Section 3.3), indicating that favorable static interaction geometries may undergo extensive reorganization during explicit-solvent simulations. The choice of docking region therefore propagates beyond the scoring stage into the simulated behavior of the resulting complex. Although the results provide possible structural contexts for the concentration-dependent fluorescence response observed for C273-0461 (Section 3.6), they do not establish its experimental binding site or affinity. Each complex was represented by a single 500-ns trajectory, and relative binding free energies were not determined. The identified stacking and mismatch-contact interactions therefore represent mechanistic hypotheses for further experimental investigation rather than confirmed preferred binding modes.

## 4. Discussion

The principal contribution of this study is not the identification of a preferred binding site or a definitive SL4-binding compound, but the examination of assumptions underlying structure-based virtual screening against RNA. Unlike conventional screening workflows that prioritize compounds using aggregate docking scores at a predefined binding region, the present analysis considered multiple non-canonical environments within the same RNA target and examined how individual scoring-function contributions influence computational rankings. The resulting datasets comprise 8,012 ligand–region docking records across four SL4 regions, 20 post-DFT re-docked complexes, and five 500-ns trajectories, and are provided in Supplementary Files 1–4. This approach showed an important interpretive limitation: docking scores can reflect contributions that are not direct measures of intermolecular recognition. Consequently, a favorable computational ranking should be understood as a property of the selected receptor geometry, sampling protocol, and scoring function rather than as independent evidence of ligand affinity or binding-site preference.

The divergence between aggregate and intermolecular rankings observed here may have implications beyond this target. RNA recognition surfaces are structurally heterogeneous, and their accessibility, local geometry, hydration, and conformational variability may influence how docking algorithms sample and evaluate ligand configurations. In the present workflow, contributions from the SYSTEM scoring branch substantially affected regional rankings, indicating that the apparent preference for a particular RNA site can depend on how the scoring function combines interaction and non-interaction terms. The descriptor analysis indicates one source of this behavior: molecular weight and molar refractivity correlated positively with TOTAL scores (ρ = +0.210 to +0.224) but weakly and negatively with INTER (ρ = −0.093 to −0.120), so aggregate scores are more sensitive to ligand size than the intermolecular component is. A favorable aggregate ranking can therefore reflect properties of the ligand and of the receptor setup rather than complementarity at the site. Although isolating the INTER component provides a more focused description of predicted ligand–RNA interactions, it does not eliminate limitations associated with empirical parameterization, receptor rigidity, or the representation of electrostatic and solvation effects. In this system, score decomposition served to diagnose the origin of docking predictions rather than to correct them, and it should not be expected to improve predictive accuracy on its own. . These observations derive from one scoring function in one docking program, so the SYSTEM contribution reported here is a property of RxDock under the present protocol rather than a demonstrated general feature of RNA docking.

The sensitivity of predicted interactions to ligand preparation and cavity definition further complicates the interpretation of RNA docking. Geometry refinement and focused re-docking may alter calculated interaction scores without producing corresponding improvements in directional contacts or preservation of the original interaction geometry. Because these procedures simultaneously influence both ligand conformation and the accessible search space, their effects cannot necessarily be separated. Likewise, electronic descriptors obtained from gas-phase quantum-chemical calculations characterize intrinsic molecular properties but do not directly describe the energetics of recognition in an aqueous, highly charged RNA environment. These considerations emphasize the importance of distinguishing computational characterization from independent evidence of molecular recognition. Structural refinement, electronic analysis, and re-docking can generate useful interaction hypotheses, but their apparent agreement does not by itself indicate improved binding predictions.

A related limitation concerns the transferability of prior documented nucleic acid–binding annotations. RNA structural classes provide a useful basis for organizing screening datasets, but broad architectural similarity does not guarantee comparable recognition environments. Individual hairpins, for example, can differ substantially in non-canonical base pairing, solvent exposure, local dynamics, and ligand-accessible surfaces. The ROBIN analyses suggest that, for SL4, previously observed activity against a particular RNA structural class was insufficient to predict favorable computational interactions at another target of that class. Physicochemical rules and molecular similarity measures face a related limitation: they characterize chemical-space properties and molecular relationships without explicitly accounting for target-specific recognition. Accordingly, structural-class annotations, STaR compliance, molecular fingerprints, and electronic descriptors are best treated as complementary tools for library characterization and hypothesis generation rather than independent indicators of RNA-binding specificity. The heterogeneity of experimental screening responses within structural classes further reinforces the need for target-specific evaluation.

Experimental measurements and molecular dynamics simulations offer complementary perspectives, but neither resolves every ambiguity introduced by static docking. Fluorescent indicator displacement (FID) assays can identify concentration-dependent changes in an RNA-associated reporter signal, although those responses may be influenced by direct compound–dye interactions or changes in the dye environment. Likewise, MD simulations can characterize the persistence, loss, and rearrangement of initially predicted RNA–ligand contacts, but interaction persistence does not directly establish thermodynamic binding affinity or experimental site occupancy. These limitations are particularly relevant here because the computational analysis used a selected NMR conformer and one docking engine, the experimental assessment relied on an indirect fluorescence readout, and the ligand-bound MD systems were represented by individual production trajectories without independent replicates. The combined evidence therefore supports structural hypotheses and methodological interpretations rather than definitive conclusions about docking accuracy, ligand selectivity, or preferred binding sites.

The analyses documented here constitute a diagnostic exercise rather than a quantitative benchmark of docking performance. We showed that aggregate scoring can prioritize sites and compounds partly through contributions other than direct ligand–RNA interactions. However, the present analysis does not establish how reliably RxDock distinguishes experimentally active from inactive compounds, how it compares with alternative RNA-docking tools, or which score thresholds would justify confidence in a prediction. Addressing these questions requires benchmarking against experimentally annotated positive and negative screening outcomes.

The publicly available ROBIN dataset provides a suitable starting point: it reports binary screening-hit annotations and continuous Z-score responses from a collection of 24,572 compounds screened against 36 nucleic acid targets, including 2,188 compounds with at least one reported nucleic acid–target hit and 22,384 without a detected hit across the panel.^20^ Of the panel-wide hits, 2,003 compounds were identified as active against RNA targets. For ROBIN targets with suitable experimentally determined structures, docking compounds with known target-specific screening outcomes would allow scoring performance to be evaluated using the area under the receiver operating characteristic curve (ROC-AUC), precision–recall analysis, and early enrichment. Such benchmarking would address questions that the present SL4 investigation cannot resolve: whether intermolecular or other decomposed scoring components discriminate experimental hits more effectively than aggregate scores, whether prediction quality varies among RNA structural classes, and whether computational methods can distinguish potentially ligand-accessible non-canonical motifs from less informative RNA surfaces. Incorporating both positive and negative screening outcomes would reduce the ambiguity inherent in evaluating a library enriched exclusively for previously active compounds, although screening-negative labels would remain assay- and target-dependent rather than definitive evidence of non-binding. Building on the methodological limitations identified here, future work will benchmark RxDock against alternative RNA-docking tools across structurally related and unrelated RNA targets, using ROBIN-derived experimental annotations to establish quantitative, experimentally grounded expectations for RNA-targeted virtual screening.

## 5. Conclusions

This study describes a diagnostic procedure for examining how binding-site definition and scoring-function composition influenced RNA-targeted virtual screening at a single RNA target. By evaluating multiple non-canonical regions of SARS-CoV-2 SL4, the analysis shows the importance of distinguishing aggregate docking rankings from their underlying intermolecular contributions. Structural-class annotations, molecular descriptors, experimental fluorescence responses, and MD-derived interaction geometries provide complementary information, but none independently establishes binding affinity or site specificity. These findings suggest that interpreting RNA-targeted virtual screening benefits from attention to scoring-function behavior, receptor-site heterogeneity, and the limitations of computational and experimental readouts. This approach could offer a methodological foundation for future benchmarking of RNA-docking tools against experimentally characterized screening outcomes.

## Data and Software Availability

The solution NMR structure of SARS-CoV-2 SL4 is available from the Protein Data Bank (PDB ID 8CQ1).^13^ Secondary-structure models were obtained from Lan et al.,^14^ Huston et al.,^15^ and Manfredonia et al.^16^ Per-nucleotide chemical-probing reactivities were obtained from these three studies and from Yang et al.^17^ The dataset accessions and comparisons with the NMR-derived reference are provided in Table S1. The ROBIN screening data were obtained from Yazdani et al.²⁰ The NMR ensemble RMSD matrices, library-wide docking scores, DFT and re-docking results, and chemical-space analyses are provided in Supplementary Files 1–4. Molecular dynamics trajectories for apo SL4 and the four SL4–C273-0461 complexes are available in Zenodo. The deposit contains one 500-ns production trajectory per system, totaling 2.5 µs. The software used for these analyses is described in Materials and Methods. Zenodo DOI: https://doi.org/10.5281/zenodo.24538761.

## Supporting Information

Supplementary figures (DOCX). Docking-score distributions and correlations, frontier orbitals, re-docked poses, fluorescence assay controls, and molecular dynamics analyses (Figures S1–S16). Supplementary tables (DOCX). Chemical-probing comparisons, cavity definitions, docking and DFT results, ROBIN annotations, physicochemical properties, fluorescence measurements, and molecular dynamics summaries (Tables S1–S18). Supplementary File 1 (XLSX). Pairwise heavy-atom RMSD matrices for the ten SL4 NMR conformers, covering the full construct, the core residue selection, and the four docking regions. Supplementary File 2 (CSV). Regional rankings and RxDock TOTAL, INTER, INTRA, RESTR, and van der Waals scores for 2,003 ROBIN compounds across four SL4 regions. The SYSTEM contribution can be calculated as TOTAL − INTER − INTRA − RESTR. Supplementary File 3 (XLSX). DFT-derived properties of the five selected compounds, pre- and post-DFT docking scores, RNA residue contacts, hydrogen-bond assignments, symmetry-aware ligand RMSDs, and comparisons with ChimeraX hydrogen-bond assignments for 20 ligand–region pairs. Supplementary File 4 (XLSX). STaR rule compliance for 2,002 compounds with successfully parsed structures, nearest-neighbor profiles for the five selected compounds, ROBIN target classifications, and documentation of the RDKit descriptor and structural-alert analyses.

## Acknowledgments

The authors acknowledge the support of Pusan National University, Pondicherry University, the Nucleic Acid Therapeutics Initiative (NATi) at the Agency for Science, Technology and Research (A*STAR), and Pukyong National University. This research was supported by the Basic Science Research Program through the National Research Foundation of Korea (NRF), funded by the Ministry of Education of the Republic of Korea (grant number 2021R1I1A3050836).

## Notes

### Competing Interest Statement

The authors have declared no competing interest.

