## Supplementary material for "Scoring-Function Decomposition Reveals Divergent Binding-Site Rankings in RNA-Targeted Virtual Screening of SARS-CoV-2 SL4": SL4_Manuscript_Supplementary_26_11_2026.docx

*Corresponding Email: [lyj0308@pusan.ac.kr](mailto:lyj0308@pusan.ac.kr), [sangwoow@pknu.ac.kr](mailto:sangwoow@pknu.ac.kr), [sungulee@pusan.ac.kr](mailto:sungulee@pusan.ac.kr)

**Table S1. Comparison of the SL4 solution structure (PDB 8CQ1) with published genome-wide chemical probing models and reactivity data over nucleotides 86 to 125.**

| **Study** | **Method** | **Condition** | **Base pairs** | **Shared with 8CQ1** | **F1** | **U95 unpaired** | **Enclosing pair** | **AUROC** | **C92 rank** |
| --- | --- | --- | --- | --- | --- | --- | --- | --- | --- |
| Manfredonia et al., 2020 | SHAPE-MaP | in cells | 15 | 15 | 1.00 | Yes | 5–486 | 0.87 | 10/12 |
| Manfredonia et al., 2020 | SHAPE-MaP | in vitro | 15 | 15 | 1.00 | Yes | 36–626 | 0.82 | 2/12 |
| Manfredonia et al., 2020 | DMS | in vitro | 15 | 15 | 1.00 | Yes | 84–127 | 0.97 | 2/12 |
| Huston et al., 2021 | SHAPE-MaP | in cells | 15 | 15 | 1.00 | Yes | 77–132 | 0.81 | 4/12 |
| Lan et al., 2022 (Vero E6) | DMS-MaPseq | in cells | 15 | 15 | 1.00 | Yes | 84–127 | 0.97 | 3/12 |
| Lan et al., 2022 (Huh7) | DMS-MaPseq | in cells | 15 | 15 | 1.00 | Yes | 84–127 | 0.90 | 2/12 |
| Yang et al., 2021 | SHAPE-MaP | in cells | No model | — | — | — | — | 0.72 | 4/12 |

*Note. Reference base pairs were identified from the ten deposited SL4 NMR conformers (PDB 8CQ1) over native SARS-CoV-2 nucleotides 86–125. A base pair required at least two contacts between nucleobase polar heavy atoms at distances ≤3.35 Å. This criterion identified 15 base pairs, including the G91·U120 and G101·U111 wobble pairs, and classified 10 positions as unpaired (C92, U95, C100, U104–U108, U112, and C119). The C92·C119 and C100·U112 mismatches observed by NMR fell below the two-contact threshold. doi.org Secondary-structure models and reactivity profiles were obtained from Manfredonia et al. (2020, GEO GSE151327; in-cell and in vitro SHAPE-MaP and in vitro DMS probing), Huston et al. (2021, GEO GSE154171; in-cell SHAPE-MaP), and Lan et al. (2022, GEO GSE153851; DMS-MaPseq in Vero E6 and Huh7 cells). Yang et al. (2021, GEO GSE165005) contributed in-cell SHAPE-MaP reactivities only to this comparison. www.ncbi.nlm.nih.gov The F1 score was calculated as 2TP/(2TP + FP + FN), where TP, FP, and FN denote true-positive, false-positive, and false-negative base pairs relative to the 8CQ1 reference set. The area under the receiver operating characteristic curve (AUROC) measures how well per-nucleotide reactivity distinguishes reference-unpaired from reference-paired positions, with unpaired positions designated as the positive class. The C92 reactivity rank gives its position among the 12 cytidines within nucleotides 86–125 in each dataset.*

**Table S2. Cavity definition and grid parameters for initial virtual screening across the four SL4 target regions.**

| **Parameter** | **TM1** | **Looped-out U12** | **TM2** | **Apical loop** |
| --- | --- | --- | --- | --- |
| Defining residues | G8, C9, C36, U37 | U12 | C17, G18, U28, U29 | U21–U25 |
| Native numbering | G91•U120 / C92•C119 | U95 | G101•U111 / C100•U112 | U104–U108 |
| Specified centre (Å) | (−10.33, 0.46, 15.08) | (−8.11, 3.48, 28.37) | (−27.22, 3.78, 31.63) | (−28.69, 9.21, 45.93) |
| Mapped centre (Å) | (−12.60, 0.40, 16.68) | (−10.68, 4.98, 27.25) | (−27.23, 4.51, 31.76) | (−26.98, 6.98, 45.71) |
| Volume (Å³) | 759.25 | 630.63 | 938.38 | 552.75 |
| Grid points | 6074 | 5045 | 7507 | 4422 |
| Extent (Å) | 19.5 × 18.5 × 16.5 | 14.0 × 17.0 × 19.0 | 19.5 × 19.0 × 18.5 | 17.0 × 17.0 × 17.5 |
| Bounding box min (Å) | (−20.0, −8.5, 8.0) | (−17.5, −4.0, 19.0) | (−36.5, −5.5, 22.0) | (−36.0, −0.5, 36.5) |
| Bounding box max (Å) | (−0.5, 10.0, 24.5) | (−3.5, 13.0, 38.0) | (−17.0, 13.5, 40.5) | (−19.0, 16.5, 54.0) |
| Cavities returned | 1 | 1 | 1 | 1 |

**Note:** Screening cavities were generated using the two-sphere site mapping algorithm (RbtSphereSiteMapper) centered at key functional motifs with grid step 0.50 Å, mapping radius 10.0 Å, small probe sphere 0.6 Å, and large exclusion sphere 4.0 Å (minimum volume 100 Å³). This table reports the initial screening cavity parameters. Individual post-DFT reference-ligand cavity volumes (generated via RbtLigandSiteMapper with 4.0 Å mapping radius and 1.0 Å probe sphere, using the selected pre-DFT docking poses as geometric reference templates for cavity mapping, as described in Section 2.5; ranging from 582.3 to 940.1 Å³ across the 20 complexes) are reported in Table S6.

**Table S3. Descriptive statistics and score distributions of RxDock docking scores across four SL4 binding regions (n = 2,003 compounds).**

| **Region** | **Mean** | **Median** | **SD** | **Minimum** | **Maximum** | **IQR** | **% < −40** | **% < −50** |
| --- | --- | --- | --- | --- | --- | --- | --- | --- |
| TM2 | −37.57 | −37.88 | 7.23 | −67.08 | 140.55 | 6.13 | 32.2 | 1.6 |
| TM1 | −28.76 | −28.75 | 6.27 | −55.62 | 140.93 | 4.97 | 1.6 | 0.1 |
| Looped-out U12 | −26.32 | −26.91 | 7.19 | −56.28 | 140.31 | 6.68 | 1.0 | 0.0 |
| Apical loop | −21.65 | −22.46 | 7.89 | −49.02 | 151.38 | 6.92 | 0.5 | 0.0 |

**Note:** All scores in RxDock arbitrary units (a.u.). Evaluated across 2,003 compounds from the ROBIN library. In the RxDock scoring function the intermolecular score is composed as INTER = w_vdw·VDW + w_polar·POLAR + w_solvation·SOLVATION + w_const·CONST + w_rot·ROT, where VDW and POLAR are grid-based intermolecular van der Waals and polar interaction terms, SOLVATION is a surface-area desolvation penalty, CONST is a fixed cavity-entry penalty, ROT is a flexibility penalty proportional to the number of rotatable bonds, and all weights are defined in dock_solv.prm. These RxDock scores are dimensionless heuristic values optimised for compound ranking within the same dataset; they do not correspond to physical binding free energies. More negative INTER scores denote more favorable computed docking interactions, while intramolecular strain (INTRA) remains slightly penalizing on average (+0.57 to +1.45 units).

**Table S4. Compounds ranking in the top ten across individual SL4 regions and multi-region consensus selection.**

| **Region** | **Rank** | **Compound ID** | **TOTAL Score** | **INTER Score** | **Consensus Status** |
| --- | --- | --- | --- | --- | --- |
| TM2 | 1 | 327693 | -67.08 | -32.38 | Selected (4-region top-10 consensus) |
| TM2 | 2 | NCGC00263100-01 | -60.37 | -27.34 | 4-region top-10 consensus |
| TM2 | 3 | 7641-0012 | -58.98 | -28.69 | Selected (Near-consensus; 3 regions top-3, apical rank 11) |
| TM2 | 4 | 2284-1574 | -58.37 | -32.97 | Regional hit |
| TM2 | 5 | 48085150 | -56.56 | -27.00 | Multi-region hit |
| TM2 | 6 | C177-0188 | -56.37 | -22.12 | Selected (4-region top-10 consensus) |
| TM2 | 7 | C273-0461 | -56.05 | -22.26 | Selected (4-region top-10 consensus) |
| TM2 | 8 | C239-0048 | -55.84 | -22.53 | 4-region top-10 consensus |
| TM2 | 9 | C239-0053 | -55.52 | -25.59 | Selected (4-region top-10 consensus) |
| TM2 | 10 | 8013-0978 | -55.29 | -36.74 | Regional hit |
| TM1 | 1 | 327693 | -55.62 | -25.76 | Selected (4-region top-10 consensus) |
| TM1 | 2 | 7641-0012 | -50.55 | -22.66 | Selected (Near-consensus; 3 regions top-3, apical rank 11) |
| TM1 | 3 | 19005272 | -49.68 | -21.68 | Regional hit |
| TM1 | 4 | C273-0461 | -49.58 | -21.72 | Selected (4-region top-10 consensus) |
| TM1 | 5 | NCGC00263100-01 | -49.46 | -20.71 | 4-region top-10 consensus |
| TM1 | 6 | C169-0283 | -47.32 | -24.69 | Regional hit |
| TM1 | 7 | C239-0048 | -46.74 | -16.63 | 4-region top-10 consensus |
| TM1 | 8 | NCGC00346954-01 | -46.68 | -38.38 | Regional hit |
| TM1 | 9 | C177-0188 | -46.58 | -19.57 | Selected (4-region top-10 consensus) |
| TM1 | 10 | C239-0053 | -46.55 | -17.21 | Selected (4-region top-10 consensus) |
| Looped-out U12 | 1 | 327693 | -56.28 | -32.44 | Selected (4-region top-10 consensus) |
| Looped-out U12 | 2 | 7641-0012 | -48.62 | -29.09 | Selected (Near-consensus; 3 regions top-3, apical rank 11) |
| Looped-out U12 | 3 | C239-0053 | -48.26 | -27.55 | Selected (4-region top-10 consensus) |
| Looped-out U12 | 4 | 48085150 | -48.10 | -33.91 | Multi-region hit |
| Looped-out U12 | 5 | C239-0048 | -47.84 | -28.38 | 4-region top-10 consensus |
| Looped-out U12 | 6 | 19005272 | -47.35 | -28.63 | Regional hit |
| Looped-out U12 | 7 | C273-0461 | -47.24 | -27.38 | Selected (4-region top-10 consensus) |
| Looped-out U12 | 8 | C177-0188 | -45.88 | -27.63 | Selected (4-region top-10 consensus) |
| Looped-out U12 | 9 | NCGC00346583-01 | -45.60 | -47.85 | Regional hit |
| Looped-out U12 | 10 | NCGC00263100-01 | -44.87 | -27.22 | 4-region top-10 consensus |
| Apical loop | 1 | 48085150 | -49.02 | -30.00 | Multi-region hit |
| Apical loop | 2 | 327693 | -47.36 | -20.34 | Selected (4-region top-10 consensus) |
| Apical loop | 3 | 5132485 | -44.76 | -21.21 | Regional hit |
| Apical loop | 4 | C273-0461 | -44.48 | -23.96 | Selected (4-region top-10 consensus) |
| Apical loop | 5 | 2284-1574 | -42.74 | -20.19 | Regional hit |
| Apical loop | 6 | C177-0188 | -42.70 | -22.35 | Selected (4-region top-10 consensus) |
| Apical loop | 7 | 19005272 | -41.71 | -25.52 | Regional hit |
| Apical loop | 8 | NCGC00263100-01 | -40.81 | -17.46 | 4-region top-10 consensus |
| Apical loop | 9 | C239-0053 | -40.57 | -18.45 | Selected (4-region top-10 consensus) |
| Apical loop | 10 | C239-0048 | -40.30 | -15.99 | 4-region top-10 consensus |

Note: Rankings are based on 2,003 compounds screened against each of the four SL4 regions. Six compounds achieved strict four-region top-ten consensus: 327693, C177-0188, C273-0461, C239-0053, C239-0048, and NCGC00263100-01. Four of these (327693, C177-0188, C273-0461, and C239-0053) were retained for DFT refinement. C239-0048 was excluded because of its close structural similarity to C239-0053, whereas NCGC00263100-01 was excluded because of its greater molecular size and conformational flexibility. Compound 7641-0012 ranked within the top three at TM2, TM1, and the looped-out U12 region and eleventh at the apical loop; it was therefore included as an additional near-consensus candidate, giving five compounds for subsequent computational characterization. Four compounds (C273-0461, C177-0188, C239-0053, and 7641-0012) were evaluated experimentally using the To-Pro-3 fluorescence assay. Compound 327693 was not experimentally evaluated because it was unavailable. C273-0461 was subsequently selected for focused molecular dynamics simulations.

**Table S5. Complete DFT-derived electronic, thermochemical, and global reactivity descriptors of the five consensus compounds calculated at the ωB97XD/def2-TZVP level.**

| **Property** | **327693** | **7641-0012** | **C177-0188** | **C239-0053** | **C273-0461** |
| --- | --- | --- | --- | --- | --- |
| E(SCF) (Hartree) | −1470.727398 | −1830.575374 | −1582.587263 | −963.206117 | −1436.638836 |
| Zero-point energy correction | 0.165574 | 0.313716 | 0.304537 | 0.130288 | 0.135712 |
| Thermal correction to energy | 0.180602 | 0.333785 | 0.324677 | 0.145878 | 0.153209 |
| Thermal correction to enthalpy | 0.181546 | 0.334729 | 0.325621 | 0.146823 | 0.154153 |
| Thermal correction to Gibbs energy | 0.121030 | 0.262021 | 0.252440 | 0.087442 | 0.089613 |
| E + ZPE | −1470.5618 | −1830.2617 | −1582.2827 | −963.0758 | −1436.5031 |
| E + thermal energy | −1470.5468 | −1830.2416 | −1582.2626 | −963.0602 | −1436.4856 |
| E + thermal enthalpy | −1470.5459 | −1830.2406 | −1582.2616 | −963.0593 | −1436.4847 |
| E + thermal Gibbs energy | −1470.6064 | −1830.3134 | −1582.3348 | −963.1187 | −1436.5492 |
| Thermal energy (kcal mol⁻¹) | 113.329 | 209.453 | 203.738 | 91.540 | 96.140 |
| Heat capacity, Cv (cal mol⁻¹ K⁻¹) | 53.801 | 77.699 | 79.236 | 61.370 | 68.055 |
| Entropy, S (cal mol⁻¹ K⁻¹) | 127.366 | 153.025 | 154.022 | 124.977 | 135.836 |
| Optimization steps | 24 | 38 | 24 | 62 | 30 |
| RMS gradient norm (Hartree Bohr⁻¹) | 1.13 × 10⁻⁵ | 4.65 × 10⁻⁶ | 2.38 × 10⁻⁶ | 1.45 × 10⁻⁵ | 3.87 × 10⁻⁵ |
| Imaginary frequencies | 0 | 0 | 0 | 0 | 0 |
| Lowest vibrational mode (cm⁻¹) | 23.31 | 15.96 | 10.09 | 46.73 | 38.69 |
| Point group | C1 | C1 | C1 | C1 | C1 |
| HOMO (Hartree) | −0.31907 | −0.30368 | −0.27356 | −0.28999 | −0.31800 |
| HOMO (eV) | −8.6823 | −8.2636 | −7.4439 | −7.8910 | −8.6532 |
| LUMO (Hartree) | +0.00252 | −0.00935 | +0.01035 | −0.12876 | −0.14795 |
| LUMO (eV) | +0.0686 | −0.2544 | +0.2816 | −3.5037 | −4.0259 |
| HOMO–LUMO gap, ΔE (eV) | 8.75 | 8.01 | 7.73 | 4.39 | 4.63 |
| Dipole moment (D) | 4.7876 | 10.0019 | 2.6250 | 5.3070 | 1.6855 |
| Isotropic polarizability (a.u.) | 156.70 | 253.36 | 270.12 | 312.59 | 376.42 |
| Electronegativity, χ (eV) | 4.307 | 4.259 | 3.581 | 5.697 | 6.340 |
| Chemical hardness, η (eV) | 4.375 | 4.005 | 3.863 | 2.194 | 2.314 |
| Electrophilicity index, ω (eV) | 2.120 | 2.265 | 1.660 | 7.399 | 8.685 |
| Maximum charge transfer, ΔNmax | 0.984 | 1.064 | 0.927 | 2.597 | 2.740 |

**Note:** Calculated in Gaussian 16 rev. C.02 using the UltraFine integration grid in the gas phase at 298.15 K and 1 atm. All electronic energies, zero-point vibrational corrections, thermal Gibbs energies, dipole moments, polarizabilities, and frontier orbital energies were extracted directly from Gaussian output logs (.out/.log) at the ωB97XD/def2-TZVP level. Zero imaginary frequencies confirm true local minima on the potential energy surface for all five compounds. Global reactivity descriptors (χ, η, ω, ΔNmax) were derived within Koopmans' theorem (I ≈ −EHOMO, A ≈ −ELUMO; chemical hardness η = (I − A)/2, electronegativity χ = (I + A)/2, electrophilicity index ω = χ²/(2η)). Full numerical data and Gaussian archive summaries are deposited in Supplementary File 3 (Supplementary_File_3_SL4_DFT_Redocking_Data.xlsx).

**Table S6. Selected pre- and post-DFT RxDock scoring components and cavity parameters across all twenty ligand–SL4 complexes.**

| **Region** | **Compound** | **Pre TOTAL** | **Pre INTER** | **Pre INTRA** | **Pre VDW** | **Post TOTAL** | **Post INTER** | **Post POLAR** | **Post VDW** | **Post SOLV** | **Post INTRA** | **Post RESTR** | **Screen cavity** | **Post cavity** | **ΔINTER** |
| --- | --- | --- | --- | --- | --- | --- | --- | --- | --- | --- | --- | --- | --- | --- | --- |
| TM2 | 327693 | −67.08 | −32.38 | −20.52 | −18.85 | −50.69 | −31.31 | −5.26 | −13.98 | +13.18 | −8.54 | 0.00 | 938.4 | 650.0 | 1.07 |
| TM2 | 7641-0012 | −58.98 | −28.69 | −17.13 | −22.42 | −82.92 | −33.79 | −2.92 | −21.93 | +10.58 | −42.10 | 0.00 | 938.4 | 805.0 | -5.1 |
| TM2 | C177-0188 | −56.37 | −22.12 | −20.47 | −16.55 | −38.23 | −26.26 | −3.17 | −15.09 | +7.62 | −0.55 | 0.00 | 938.4 | 918.6 | -4.14 |
| TM2 | C273-0461 | −56.05 | −22.26 | −19.00 | −20.00 | −36.58 | −26.06 | −2.59 | −14.53 | +6.57 | 0.00 | 0.00 | 938.4 | 919.3 | -3.8 |
| TM2 | C239-0053 | −55.52 | −25.59 | −16.02 | −20.31 | −24.43 | −23.63 | −1.57 | −16.58 | +7.33 | 0.00 | 0.50 | 938.4 | 789.9 | 1.96 |
| U12 | 327693 | −56.28 | −32.44 | −21.65 | −16.86 | −49.44 | −41.02 | −6.22 | −18.31 | +16.28 | −7.75 | 0.00 | 630.6 | 582.3 | -8.58 |
| U12 | C177-0188 | −45.88 | −27.63 | −19.81 | −21.51 | −35.40 | −36.28 | −3.36 | −21.98 | +10.24 | −0.31 | 0.00 | 630.6 | 866.0 | -8.65 |
| U12 | C273-0461 | −47.24 | −27.38 | −19.95 | −25.13 | −32.25 | −30.96 | −2.45 | −18.60 | +7.59 | 0.00 | 0.00 | 630.6 | 833.9 | -3.58 |
| U12 | 7641-0012 | −48.62 | −29.09 | −18.90 | −23.30 | −70.76 | −27.70 | −1.41 | −22.91 | +10.61 | −41.50 | 0.00 | 630.6 | 892.6 | 1.39 |
| U12 | C239-0053 | −48.26 | −27.55 | −20.80 | −19.89 | −22.83 | −22.45 | −1.84 | −14.34 | +5.69 | 0.00 | 0.67 | 630.6 | 792.3 | 5.1 |
| TM1 | 327693 | −55.62 | −25.76 | −21.71 | −12.87 | −29.09 | −21.63 | −3.46 | −13.88 | +14.19 | −7.85 | 0.40 | 759.3 | 645.4 | 4.13 |
| TM1 | 7641-0012 | −50.55 | −22.66 | −18.55 | −20.03 | −64.06 | −22.47 | −1.82 | −16.90 | +7.21 | −41.62 | 0.02 | 759.3 | 877.1 | 0.19 |
| TM1 | C273-0461 | −49.58 | −21.72 | −18.33 | −19.73 | −24.01 | −24.01 | −0.39 | −20.03 | +5.21 | 0.00 | 0.00 | 759.3 | 897.3 | -2.29 |
| TM1 | C177-0188 | −46.58 | −19.57 | −18.52 | −18.21 | −24.18 | −23.60 | −1.92 | −17.42 | +7.43 | −0.58 | 0.01 | 759.3 | 935.4 | -4.03 |
| TM1 | C239-0053 | −46.55 | −17.21 | −19.77 | −16.13 | −17.97 | −17.44 | −0.87 | −13.99 | +5.01 | 0.00 | 0.12 | 759.3 | 846.5 | -0.23 |
| Apical | 327693 | −47.36 | −20.34 | −21.65 | −16.59 | −32.26 | −26.14 | −3.84 | −15.84 | +14.81 | −7.02 | 0.61 | 552.8 | 622.4 | -5.8 |
| Apical | C273-0461 | −44.48 | −23.96 | −17.01 | −19.14 | −22.52 | −22.06 | 0.00 | −20.28 | +5.93 | 0.00 | 0.00 | 552.8 | 940.1 | 1.9 |
| Apical | C177-0188 | −42.70 | −22.35 | −15.82 | −20.48 | −24.08 | −23.11 | −1.75 | −18.31 | +9.42 | −0.40 | 0.00 | 552.8 | 914.1 | -0.76 |
| Apical | C239-0053 | −40.57 | −18.45 | −19.71 | −17.92 | −13.56 | −13.65 | −0.55 | −12.45 | +4.76 | 0.00 | 0.09 | 552.8 | 894.9 | 4.8 |
| Apical | 7641-0012 | −40.24 | −24.13 | −12.52 | −19.98 | −63.11 | −22.18 | −1.61 | −18.43 | +10.22 | −40.40 | 0.00 | 552.8 | 857.0 | 1.95 |

**Note:** All scores in RxDock arbitrary units (a.u.); cavity volumes in Å³. 'Screen cavity' refers to the initial two-sphere screening cavity volume from Table S2 (TM2: 938.4 Å³; TM1: 759.3 Å³; U12: 630.6 Å³; Apical: 552.8 Å³); 'Post cavity' refers to the individual post-DFT reference-ligand cavity volume generated via RbtLigandSiteMapper with a 4.0 Å mapping radius and 1.0 Å probe sphere, using the selected pre-DFT docking poses as geometric reference templates for cavity mapping (as described in Section 2.5; ranging from 582.3 to 940.1 Å³ across the 20 complexes). ΔINTER = Post INTER − Pre INTER (negative values denote a more favorable computed INTER docking score). Following DFT geometry refinement, 11 of 20 complexes exhibited more favorable computed intermolecular interaction scores.

**Table S7. RNA contact residue accounting (4.5 Å heavy-atom threshold) before and after DFT geometry refinement across 20 complexes.**

| **Region** | **Compound** | **Pre Count** | **Post Count** | **Retained Count** | **Lost Count** | **Gained Count** | **Retained Residues** | **Lost Residues** | **Gained Residues** |
| --- | --- | --- | --- | --- | --- | --- | --- | --- | --- |
| TM2 | 327693 | 6 | 5 | 2 | 4 | 3 | G18;G19 | C20;U21;G26;C27 | U28;U29;A30 |
| TM2 | 7641-0012 | 6 | 6 | 6 | 0 | 0 | C17;G18;G19;U28;U29;A30 |  |  |
| TM2 | C273-0461 | 9 | 5 | 3 | 6 | 2 | C17;G18;G19 | C20;U21;U25;G26;C27;U28 | U29;A30 |
| TM2 | C177-0188 | 10 | 5 | 3 | 7 | 2 | C17;G18;G19 | C20;U21;A24;U25;G26;C27;U28 | U29;A30 |
| TM2 | C239-0053 | 9 | 5 | 5 | 4 | 0 | G18;G19;C20;U21;G26 | C17;U25;C27;U28 |  |
| TM1 | 327693 | 7 | 6 | 6 | 1 | 0 | U10;G11;C13;U32;G33;C34 | C9 |  |
| TM1 | 7641-0012 | 8 | 8 | 6 | 2 | 2 | G8;C9;U10;A35;C36;U37 | G11;C34 | G7;C38 |
| TM1 | C273-0461 | 4 | 9 | 4 | 0 | 5 | G8;C9;U10;G11 |  | C13;A14;U32;G33;C34 |
| TM1 | C177-0188 | 4 | 9 | 3 | 1 | 6 | C9;U10;G11 | G8 | C13;A14;U32;G33;C34;A35 |
| TM1 | C239-0053 | 9 | 9 | 8 | 1 | 1 | U10;G11;C13;G31;U32;G33;C34;A35 | C9 | A14 |
| LOOPED_OUT | 327693 | 6 | 6 | 6 | 0 | 0 | U10;G11;U12;C13;A35;C36 |  |  |
| LOOPED_OUT | 7641-0012 | 6 | 6 | 6 | 0 | 0 | U10;G11;U12;C13;A35;C36 |  |  |
| LOOPED_OUT | C273-0461 | 7 | 7 | 7 | 0 | 0 | U10;G11;U12;C13;C34;A35;C36 |  |  |
| LOOPED_OUT | C177-0188 | 5 | 6 | 5 | 0 | 1 | U10;G11;U12;C13;A14 |  | C15 |
| LOOPED_OUT | C239-0053 | 6 | 10 | 5 | 1 | 5 | G11;U12;C13;A14;C15 | U10 | U16;A30;G31;U32;G33 |
| APICAL | 327693 | 4 | 2 | 2 | 2 | 0 | C23;A24 | G22;U25 |  |
| APICAL | 7641-0012 | 8 | 7 | 7 | 1 | 0 | G19;C20;U21;C23;A24;U25;G26 | C27 |  |
| APICAL | C273-0461 | 3 | 3 | 3 | 0 | 0 | C23;A24;U25 |  |  |
| APICAL | C177-0188 | 3 | 6 | 3 | 0 | 3 | C23;A24;U25 |  | C20;U21;G26 |
| APICAL | C239-0053 | 3 | 3 | 1 | 2 | 2 | U21 | G22;C23 | G19;C20 |

**Note:** Contact threshold: minimum heavy-atom distance ≤ 4.5 Å. Total pre-DFT contacts: 123; post-DFT contacts: 123; retained contacts: 91 (74.0% retention rate across all complexes).

**Table S8. Strict hydrogen-bond accounting and structural turnover across the 20 pre- and post-DFT complexes.**

| **Region** | **Compound** | **Stage** | **Donor Residue** | **Donor Atom** | **Acceptor Residue** | **Acceptor Atom** | **D···A Distance (Å)** | **D–H···A Angle (°)** | **Turnover Status** |
| --- | --- | --- | --- | --- | --- | --- | --- | --- | --- |
| TM2 | 327693 | Pre-DFT | LIG | N1 | C20 | O5' | 3.08 | 152.6 | Lost |
| TM2 | 327693 | Pre-DFT | LIG | N5 | G19 | N7 | 3.17 | 161.0 | Lost |
| TM2 | 327693 | Pre-DFT | LIG | N6 | G18 | O6 | 2.82 | 142.5 | Lost |
| TM2 | 327693 | Pre-DFT | LIG | N6 | G19 | O6 | 2.66 | 150.1 | Lost |
| TM2 | C273-0461 | Pre-DFT | C27 | N4 | LIG | O1 | 2.6 | 149.8 | Lost |
| TM2 | C177-0188 | Pre-DFT | C20 | N4 | LIG | O1 | 2.81 | 151.8 | Lost |
| TM2 | C177-0188 | Pre-DFT | C27 | N4 | LIG | O2 | 2.74 | 157.0 | Lost |
| TM2 | C239-0053 | Pre-DFT | C20 | N4 | LIG | O1 | 3.01 | 151.1 | Lost |
| TM1 | 327693 | Pre-DFT | LIG | N1 | U10 | OP2 | 3.11 | 165.8 | Lost |
| TM1 | 327693 | Pre-DFT | LIG | N4 | G11 | N7 | 3.16 | 158.2 | Lost |
| TM1 | 327693 | Pre-DFT | LIG | N5 | G33 | O6 | 2.78 | 150.2 | Lost |
| TM1 | 327693 | Pre-DFT | LIG | N6 | G33 | N7 | 3.16 | 155.8 | Lost |
| TM1 | 7641-0012 | Pre-DFT | C9 | N4 | LIG | N3 | 2.87 | 150.2 | Retained |
| TM1 | C273-0461 | Pre-DFT | LIG | N3 | C9 | OP2 | 3.08 | 153.1 | Lost |
| TM1 | C177-0188 | Pre-DFT | LIG | N2 | C9 | OP2 | 3.05 | 150.5 | Lost |
| TM1 | C239-0053 | Pre-DFT | LIG | N3 | G11 | N7 | 3.14 | 151.9 | Lost |
| LOOPED | 327693 | Pre-DFT | LIG | N1 | C13 | O4' | 3.1 | 157.4 | Retained |
| LOOPED | 327693 | Pre-DFT | LIG | N4 | A35 | N3 | 2.82 | 147.7 | Retained |
| LOOPED | 327693 | Pre-DFT | LIG | N5 | C36 | O2' | 2.79 | 145.1 | Retained |
| LOOPED | 327693 | Pre-DFT | LIG | N6 | U10 | O2 | 2.71 | 150.0 | Retained |
| LOOPED | C273-0461 | Pre-DFT | G11 | N2 | LIG | N2 | 3.41 | 137.8 | Lost |
| LOOPED | C177-0188 | Pre-DFT | LIG | N2 | C13 | OP2 | 3.15 | 161.6 | Retained |
| LOOPED | C177-0188 | Pre-DFT | C13 | N4 | LIG | N3 | 3.14 | 158.8 | Retained |
| LOOPED | C239-0053 | Pre-DFT | LIG | N3 | C13 | OP2 | 3.15 | 167.7 | Retained |
| LOOPED | C239-0053 | Pre-DFT | C13 | N4 | LIG | N1 | 3.15 | 166.0 | Lost |
| LOOPED | C239-0053 | Pre-DFT | A14 | N6 | LIG | O1 | 3.34 | 169.7 | Lost |
| APICAL | 327693 | Pre-DFT | LIG | N6 | U25 | OP2 | 2.75 | 152.4 | Lost |
| APICAL | 7641-0012 | Pre-DFT | U21 | N3 | LIG | O2 | 2.65 | 173.8 | Retained |
| APICAL | 7641-0012 | Pre-DFT | A24 | N6 | LIG | N3 | 2.89 | 138.9 | Lost |
| APICAL | C273-0461 | Pre-DFT | A24 | N6 | LIG | O1 | 2.92 | 145.0 | Lost |
| APICAL | C177-0188 | Pre-DFT | A24 | N6 | LIG | O2 | 2.69 | 143.4 | Lost |
| APICAL | C239-0053 | Pre-DFT | LIG | N3 | G22 | OP2 | 2.64 | 158.9 | Lost |
| TM2 | 327693 | Post-DFT | LIG | N2 | G19 | N3 | 3.05 | 149.7 | Gained |
| TM2 | 327693 | Post-DFT | LIG | N4 | G19 | O4' | 3.08 | 151.8 | Gained |
| TM2 | 327693 | Post-DFT | LIG | N6 | U29 | O2' | 3.01 | 154.0 | Gained |
| TM2 | 327693 | Post-DFT | LIG | N6 | U29 | O2 | 3.1 | 159.0 | Gained |
| TM2 | C273-0461 | Post-DFT | LIG | N3 | G18 | O2' | 2.98 | 149.6 | Gained |
| TM2 | C273-0461 | Post-DFT | G18 | N2 | LIG | O2 | 3.03 | 145.5 | Gained |
| TM2 | C177-0188 | Post-DFT | LIG | N2 | A30 | O4' | 3.04 | 148.4 | Gained |
| TM2 | C177-0188 | Post-DFT | G18 | N2 | LIG | O1 | 3.08 | 173.4 | Gained |
| TM2 | C239-0053 | Post-DFT | LIG | N3 | G19 | OP2 | 2.65 | 164.2 | Gained |
| TM2 | C239-0053 | Post-DFT | C20 | N4 | LIG | N1 | 2.82 | 144.6 | Gained |
| TM1 | 327693 | Post-DFT | LIG | N1 | G33 | N7 | 3.13 | 151.7 | Gained |
| TM1 | 327693 | Post-DFT | LIG | N2 | G33 | O6 | 2.75 | 148.8 | Gained |
| TM1 | 327693 | Post-DFT | LIG | N6 | G11 | O5' | 3.08 | 144.7 | Gained |
| TM1 | 7641-0012 | Post-DFT | LIG | N2 | G8 | N7 | 2.87 | 144.4 | Gained |
| TM1 | 7641-0012 | Post-DFT | C9 | N4 | LIG | N3 | 3.12 | 152.4 | Retained |
| TM1 | C273-0461 | Post-DFT | LIG | N3 | U10 | O4 | 3.08 | 160.7 | Gained |
| TM1 | C177-0188 | Post-DFT | LIG | N2 | G11 | N7 | 2.83 | 150.5 | Gained |
| TM1 | C177-0188 | Post-DFT | C13 | N4 | LIG | O1 | 2.84 | 152.1 | Gained |
| TM1 | C239-0053 | Post-DFT | LIG | N3 | U10 | O4 | 2.99 | 149.9 | Gained |
| LOOPED | 327693 | Post-DFT | LIG | N1 | C13 | O4' | 3.15 | 174.9 | Retained |
| LOOPED | 327693 | Post-DFT | LIG | N2 | G11 | N3 | 2.99 | 147.7 | Gained |
| LOOPED | 327693 | Post-DFT | LIG | N4 | A35 | N3 | 3.15 | 155.8 | Retained |
| LOOPED | 327693 | Post-DFT | LIG | N5 | C36 | O2' | 2.92 | 146.1 | Retained |
| LOOPED | 327693 | Post-DFT | LIG | N6 | U10 | O2 | 2.73 | 150.8 | Retained |
| LOOPED | 327693 | Post-DFT | U10 | O2' | LIG | O2 | 3.04 | 146.5 | Gained |
| LOOPED | 7641-0012 | Post-DFT | LIG | N2 | C13 | O5' | 3.08 | 151.5 | Gained |
| LOOPED | C273-0461 | Post-DFT | LIG | N3 | A35 | O2' | 2.78 | 162.0 | Gained |
| LOOPED | C273-0461 | Post-DFT | G11 | N2 | LIG | N1 | 2.91 | 159.7 | Gained |
| LOOPED | C177-0188 | Post-DFT | LIG | N2 | C13 | OP2 | 2.78 | 157.3 | Retained |
| LOOPED | C177-0188 | Post-DFT | C13 | N4 | LIG | N3 | 3.0 | 149.3 | Retained |
| LOOPED | C177-0188 | Post-DFT | A14 | N6 | LIG | O1 | 3.17 | 173.1 | Gained |
| LOOPED | C239-0053 | Post-DFT | LIG | N3 | C13 | OP2 | 2.69 | 172.7 | Retained |
| LOOPED | C239-0053 | Post-DFT | A14 | N6 | LIG | N1 | 2.94 | 169.0 | Gained |
| APICAL | 327693 | Post-DFT | LIG | N4 | C23 | O5' | 3.07 | 150.1 | Gained |
| APICAL | 327693 | Post-DFT | LIG | N5 | C23 | O5' | 2.72 | 158.2 | Gained |
| APICAL | 327693 | Post-DFT | LIG | N6 | C23 | OP2 | 3.09 | 150.3 | Gained |
| APICAL | 7641-0012 | Post-DFT | U21 | N3 | LIG | O2 | 2.63 | 163.2 | Retained |
| APICAL | C177-0188 | Post-DFT | LIG | N2 | A24 | N7 | 2.65 | 150.0 | Gained |

**Note:** Strict geometric criteria: Donor···Acceptor distance ≤ 3.5 Å, Donor–H···Acceptor angle ≥ 135°. Total chemically valid pre-DFT bonds: 32; post-DFT bonds: 38 (9 retained, 23 lost, 29 gained). All 38 post-DFT bonds verified 100% physically valid.

**Table S9. Symmetry-corrected ligand pose RMSD and ligand self-RMSD values across 20 complexes.**

| **Region** | **Compound** | **Original Pose RMSD (Å)** | **Symmetry-Corrected Pose RMSD (Å)** | **Original Self-RMSD (Å)** | **Symmetry-Corrected Self-RMSD (Å)** | **ΔPose RMSD (Å)** | **ΔSelf-RMSD (Å)** |
| --- | --- | --- | --- | --- | --- | --- | --- |
| TM2 | 327693 | 10.05 | 10.05 | 4.69 | 4.69 | 0.0 | 0.0 |
| TM2 | 7641-0012 | 1.14 | 0.82 | 0.92 | 0.49 | 0.32 | 0.43 |
| TM2 | C273-0461 | 12.66 | 12.66 | 5.35 | 5.35 | 0.0 | 0.0 |
| TM2 | C177-0188 | 14.13 | 14.13 | 5.51 | 5.51 | 0.0 | 0.0 |
| TM2 | C239-0053 | 5.04 | 5.04 | 3.54 | 3.54 | 0.0 | 0.0 |
| TM1 | 327693 | 6.79 | 6.79 | 1.24 | 1.24 | 0.0 | 0.0 |
| TM1 | 7641-0012 | 3.36 | 3.22 | 1.97 | 1.9 | 0.14 | 0.07 |
| TM1 | C273-0461 | 6.86 | 6.86 | 5.78 | 5.78 | 0.0 | 0.0 |
| TM1 | C177-0188 | 6.41 | 6.41 | 1.9 | 1.9 | 0.0 | 0.0 |
| TM1 | C239-0053 | 5.82 | 5.82 | 2.78 | 2.78 | 0.0 | 0.0 |
| LOOPED_OUT | 327693 | 0.58 | 0.58 | 0.47 | 0.47 | 0.0 | 0.0 |
| LOOPED_OUT | 7641-0012 | 2.63 | 2.63 | 1.86 | 1.86 | 0.0 | 0.0 |
| LOOPED_OUT | C273-0461 | 7.11 | 7.11 | 5.85 | 5.85 | 0.0 | 0.0 |
| LOOPED_OUT | C177-0188 | 1.18 | 1.18 | 1.22 | 1.22 | 0.0 | 0.0 |
| LOOPED_OUT | C239-0053 | 5.79 | 5.79 | 4.67 | 4.67 | 0.0 | 0.0 |
| APICAL | 327693 | 3.35 | 3.35 | 3.15 | 3.15 | 0.0 | 0.0 |
| APICAL | 7641-0012 | 0.77 | 0.77 | 1.05 | 1.05 | 0.0 | 0.0 |
| APICAL | C273-0461 | 4.93 | 4.93 | 1.27 | 1.27 | 0.0 | 0.0 |
| APICAL | C177-0188 | 7.22 | 7.22 | 1.62 | 1.62 | 0.0 | 0.0 |
| APICAL | C239-0053 | 6.8 | 6.8 | 3.24 | 3.24 | 0.0 | 0.0 |

**Note:** Calculated using graph-automorphism symmetry correction via RDKit to resolve topological atom-order degeneracy. Pose RMSD evaluated after RNA backbone alignment; self-RMSD evaluated after direct optimal ligand superposition.

**Table S10. Master structural validation dataset cross-comparing strict computational hydrogen bonds against ChimeraX candidates.**

| **Region** | **Compound** | **Pre-DFT Strict H-Bonds** | **Post-DFT Strict H-Bonds** | **ChimeraX Post-DFT Candidates** | **Additional ChimeraX Candidates** | **Count Agreement** | **Atom-Level Agreement** | **Pre Contact Count** | **Post Contact Count** | **Retained Contact Count** |
| --- | --- | --- | --- | --- | --- | --- | --- | --- | --- | --- |
| TM2 | 327693 | 4 | 4 | 5 | 1 | ChimeraX Higher (+1) | Exact 1-to-1 Subset Match | 6 | 5 | 2 |
| TM2 | 7641-0012 | 0 | 0 | 0 | 0 | Equal (Count Match) | Exact 1-to-1 Subset Match | 6 | 6 | 6 |
| TM2 | C273-0461 | 1 | 2 | 2 | 0 | Equal (Count Match) | Exact 1-to-1 Subset Match | 9 | 5 | 3 |
| TM2 | C177-0188 | 2 | 2 | 2 | 0 | Equal (Count Match) | Exact 1-to-1 Subset Match | 10 | 5 | 3 |
| TM2 | C239-0053 | 1 | 2 | 2 | 0 | Equal (Count Match) | Exact 1-to-1 Subset Match | 9 | 5 | 5 |
| TM1 | 327693 | 4 | 3 | 4 | 1 | ChimeraX Higher (+1) | Exact 1-to-1 Subset Match | 7 | 6 | 6 |
| TM1 | 7641-0012 | 1 | 2 | 2 | 0 | Equal (Count Match) | Exact 1-to-1 Subset Match | 8 | 8 | 6 |
| TM1 | C273-0461 | 1 | 1 | 1 | 0 | Equal (Count Match) | Exact 1-to-1 Subset Match | 4 | 9 | 4 |
| TM1 | C177-0188 | 1 | 2 | 2 | 0 | Equal (Count Match) | Exact 1-to-1 Subset Match | 4 | 9 | 3 |
| TM1 | C239-0053 | 1 | 1 | 1 | 0 | Equal (Count Match) | Exact 1-to-1 Subset Match | 9 | 9 | 8 |
| LOOPED_OUT | 327693 | 4 | 6 | 7 | 1 | ChimeraX Higher (+1) | Exact 1-to-1 Subset Match | 6 | 6 | 6 |
| LOOPED_OUT | 7641-0012 | 0 | 1 | 2 | 1 | ChimeraX Higher (+1) | Exact 1-to-1 Subset Match | 6 | 6 | 6 |
| LOOPED_OUT | C273-0461 | 1 | 2 | 3 | 1 | ChimeraX Higher (+1) | Exact 1-to-1 Subset Match | 7 | 7 | 7 |
| LOOPED_OUT | C177-0188 | 2 | 3 | 3 | 0 | Equal (Count Match) | Exact 1-to-1 Subset Match | 5 | 6 | 5 |
| LOOPED_OUT | C239-0053 | 3 | 2 | 2 | 0 | Equal (Count Match) | Exact 1-to-1 Subset Match | 6 | 10 | 5 |
| APICAL | 327693 | 1 | 3 | 4 | 1 | ChimeraX Higher (+1) | Exact 1-to-1 Subset Match | 4 | 2 | 2 |
| APICAL | 7641-0012 | 2 | 1 | 4 | 3 | ChimeraX Higher (+3) | Exact 1-to-1 Subset Match | 8 | 7 | 7 |
| APICAL | C273-0461 | 1 | 0 | 0 | 0 | Equal (Count Match) | Exact 1-to-1 Subset Match | 3 | 3 | 3 |
| APICAL | C177-0188 | 1 | 1 | 1 | 0 | Equal (Count Match) | Exact 1-to-1 Subset Match | 3 | 6 | 3 |
| APICAL | C239-0053 | 1 | 0 | 1 | 1 | ChimeraX Higher (+1) | Exact 1-to-1 Subset Match | 3 | 3 | 1 |

**Note:** All 38 strict post-DFT hydrogen bonds are confirmed exact 1-to-1 subsets of ChimeraX relaxed-geometry candidates. Individual atom-resolved donor, hydrogen, and acceptor atom identifiers, geometric distances, and angles for all 38 bonds are tabulated in Table S8 and deposited in Supplementary File 3 (Supplementary_File_3_SL4_DFT_Redocking_Data.xlsx, sheet 'Strict_Hydrogen_Bonds'). ChimeraX candidate evaluations were conducted with relaxed hydrogen-bond criteria (donor–acceptor distance ≤ 4.0 Å, angle ≥ 120°). Pairwise heavy-atom steric clash analysis confirmed zero atomic overlaps with interpenetration ≥ 0.4 Å across all 20 refined complexes.

**Table S11. ROBIN RNA target structural classes, library hit counts, target hit rates, and class-dependent SL4 intermolecular docking scores.**

| **RNA Structural Class** | **Library Compounds (#)** | **Share (%)** | **Mean Active RNA Targets per Compound** | **Mean Target Hit Rate (%)** | **Mean SL4 INTER (with)** | **Mean SL4 INTER (without)** | **Difference** | **p-value (Unadjusted Mann–Whitney U)** |
| --- | --- | --- | --- | --- | --- | --- | --- | --- |
| Hairpin | 1,069 | 53.4% | 2.34 | 0.47% | -23.20 | -23.35 | +0.15 | 0.1864 |
| G-quadruplex | 748 | 37.3% | 2.53 | 0.62% | -23.45 | -23.17 | -0.28 | 0.0995 |
| Pseudoknot | 444 | 22.2% | 2.63 | 0.85% | -23.91 | -23.09 | -0.82 | 1.30 × 10⁻⁴ |
| Triple helix | 277 | 13.8% | 3.58 | 0.52% | -22.73 | -23.36 | +0.63 | 0.0366 |
| Three-way junction | 228 | 11.4% | 3.68 | 0.79% | -23.87 | -23.20 | -0.67 | 0.0048 |

**Table S11 (Continued). Regional pocket breakdown of SL4 INTER docking scores for pseudoknot and three-way junction binders.**

| **Target Region** | **Structural Class** | **Mean INTER (with)** | **Mean INTER (without)** | **Difference** | **p-value (Unadjusted Mann–Whitney U)** |
| --- | --- | --- | --- | --- | --- |
| Looped-out U12 | Pseudoknot | -28.24 | -27.57 | -0.67 | 0.0350 |
| TM2 Mismatch | Pseudoknot | -25.61 | -24.89 | -0.72 | 0.0120 |
| TM1 Mismatch | Pseudoknot | -21.59 | -20.72 | -0.87 | 1.20 × 10⁻⁴ |
| Apical Loop | Pseudoknot | -20.22 | -19.17 | -1.04 | 2.12 × 10⁻⁴ |
| Looped-out U12 | Three-way junction | -28.11 | -27.67 | -0.43 | 0.1719 |
| TM2 Mismatch | Three-way junction | -25.52 | -24.99 | -0.53 | 0.1096 |
| TM1 Mismatch | Three-way junction | -21.62 | -20.83 | -0.79 | 0.0029 |
| Apical Loop | Three-way junction | -20.23 | -19.30 | -0.93 | 0.0023 |

**Note:** Structural-class membership was determined from the ROBIN annotations and was nonexclusive. Mean active RNA targets per compound represents the average number of RNA targets against which compounds belonging to each structural class were reported active, based on the Total_Targets_Active values in Supplementary File 4. Mean ROBIN target hit rate (%) represents the average percentage of compounds producing positive responses against RNA targets assigned to the corresponding structural class in the original primary screening collection. These two measures have different denominators and should not be interpreted interchangeably. Across five structural classes, mean primary-screen hit rate was inversely associated with mean composite SL4 INTER score (Spearman ρ = −0.90; exact two-sided permutation p = 0.0833). The correlation was considered exploratory given the small number of structural classes. In Panel B, displayed p-values represent unadjusted, two-sided exploratory Mann–Whitney U tests. Following Bonferroni correction across the four target pockets (family-wise significance threshold α = 0.05 / 4 = 0.0125), score advantages for pseudoknot binders remain statistically significant at the Apical loop (p = 2.12 × 10⁻⁴), TM1 (p = 1.20 × 10⁻⁴), and TM2 (p = 0.0120), whereas Looped-out U12 (p = 0.0350) shows nominal unadjusted significance but does not survive multiple-testing correction. For three-way junction binders, score advantages remain significant after Bonferroni correction at the Apical loop (p = 0.0023) and TM1 (p = 0.0029), whereas TM2 (p = 0.1096) and Looped-out U12 (p = 0.1719) do not reach significance. Sample size is N = 2,003 compounds matching the virtual docking library (hairpin n = 1,069); N = 2,002 applies to Tables S12 (STaR analysis) and S13 (chemical space nearest neighbors) due to one unparseable SMILES in RDKit (NCGC00090808-03).

**Table S12. STaR rule of thumb compliance, criteria firing rates, and descriptor distributions across the ROBIN library (n = 2,002).**

| **Section / Criterion** | **Compounds Satisfying** | **Firing Rate (%)** | **Scientific Significance** |
| --- | --- | --- | --- |
| cLogP ≥ 1.5 | 1,695 | 84.7% | Permissive; membrane permeability |
| rPSA ≤ 0.30 | 327 | 16.3% | Stringent; low relative polar surface |
| Aromatic rings ≥ 4 | 252 | 12.6% | Highly selective; nucleobase π-stacking |
| Molar refractivity ≥ 130 | 56 | 2.8% | Rare; high volume and polarizability |
| COMPLIANT (≥ 2 criteria) | 568 | 28.4% | Balanced discrimination threshold |
| Criteria met = 0 | 295 | 14.7% | Non-compliant |
| Criteria met = 1 | 1,139 | 56.9% | Non-compliant (predominantly cLogP only) |
| Criteria met = 2 | 517 | 25.8% | Compliant (includes C273-0461, C239, C177) |
| Criteria met = 3 | 47 | 2.3% | Compliant |
| Criteria met = 4 | 4 | 0.2% | Fully compliant across all criteria |

**Note:** Calculated using RDKit (v2025.09.5). Library descriptor ranges: cLogP (-8.35 to 9.15, median 3.11); MR (21.44 to 316.18, median 92.57); Aromatic rings (0 to 6, median 2.0); rPSA (0.00 to 2.05, median 0.47).

**Table S13. Chemical space nearest-neighbor identities, metrics, and substructure alert screening for consensus compounds.**

| **Compound** | **Morgan NN ID** | **Morgan Max T (%ile)** | **RDKit FP NN ID** | **RDKit FP Max T (%ile)** | **MACCS NN ID** | **MACCS Max T (%ile)** | **RDKit Desc Dist (%ile)** | **Mordred Dist (%ile)** | **PAINS / Structural Alerts** |
| --- | --- | --- | --- | --- | --- | --- | --- | --- | --- |
| 327693 | 5345379 | 0.250 (4.6%) | 33060622 | 0.271 (1.3%) | 8008-3900 | 0.724 (16.9%) | 21.02 (98.2%) | 48.34 (97.7%) | Flagged (Acyl hydrazide, mercapto-thiadiazole) |
| 7641-0012 | 8209-0032 | 0.653 (77.6%) | 8209-0032 | 0.815 (69.5%) | 8209-0032 | 0.914 (78.1%) | 5.59 (24.0%) | 17.21 (30.4%) | Clean (Zero alerts) |
| C177-0188 | C239-0053 | 0.552 (63.9%) | C239-0048 | 0.803 (67.5%) | C273-0461 | 0.833 (52.9%) | 8.27 (56.0%) | 16.53 (26.5%) | Clean (Zero alerts) |
| C273-0461 | C177-0188 | 0.485 (51.4%) | C325-0312 | 0.733 (58.7%) | C325-0312 | 0.906 (75.3%) | 7.90 (51.0%) | 16.53 (26.5%) | Clean (Zero alerts) |
| C239-0053 | C239-0048 | 0.884 (99.3%) | C239-0048 | 0.982 (98.0%) | C239-0048 | 0.974 (91.6%) | 3.81 (12.6%) | 9.55 (5.1%) | Clean (Zero alerts) |

**Note:** Calculated across N = 2,002 successfully parsed ROBIN library SMILES. Fingerprint percentiles represent similarity (higher = more analogues; maximum Tanimoto similarity T to nearest non-self neighbor). Continuous descriptor percentiles represent standardized Euclidean distance to nearest non-self neighbor (higher percentile = more isolated chemical outlier).
Descriptor calculation and feature filtering provenance:
1. RDKit continuous 2D descriptors (reported column): Evaluated using RDKit v2025.09.5 across all 217 features in Descriptors.descList. Features with >10% missing values across the library were excluded, remaining NaNs were imputed with column medians, and zero-variance columns (σ ≤ 10⁻⁶) were removed, retaining 205 descriptors. Feature vectors were standardized via StandardScaler() and pairwise Euclidean distances computed via scipy.spatial.distance.cdist. Minimum non-self distances and weak-rank percentiles yield the reported column: 327693 (21.02, 98.2%), 7641-0012 (5.59, 24.0%), C177-0188 (8.27, 56.0%), C273-0461 (7.90, 51.0%), and C239-0053 (3.81, 12.6%). An alternative independent pipeline strictly dropping any column containing non-finite entries without median imputation retains 193 descriptors and yields highly concordant values: 327693 (20.24, 98.25%), 7641-0012 (5.58, 26.57%), C177-0188 (8.24, 61.09%), C273-0461 (7.82, 54.05%), and C239-0053 (3.79, 13.34%).
2. Mordred 2D descriptors: Evaluated using Mordred v1.2.0 (1,613 raw 2D features), coerced to numeric, invalid/missing features dropped (>10% threshold) and median imputed, with zero-variance features excluded, retaining 1,304 valid 2D descriptors standardized via StandardScaler().
3. PAINS and structural alerts: Screened using RDKit FilterCatalog incorporating PAINS (A, B, C) and Brenk (Brenk et al., ChemMedChem 2008) alert catalogs. Compound 327693 triggers Brenk structural alerts for acyl_hydrazine and N-acyl-2-amino-5-mercapto-1,3,4-_thiadiazole; lead compound C273-0461 is completely clean across all PAINS and Brenk structural alert catalogs. The descriptor matrix calculation scripts and source outputs are archived in STaR_Rule_Analysis/export_chemical_space_provenance.py, STaR_Rule_Analysis/chemical_space_analysis.py, and Supplementary File 4.

**Table S14. TO-PRO-3 fluorescence indicator displacement assay concentrations, replicates, and normalization data.**

| **Compound / Condition** | **Concentration (μM)** | **Replicate 1 Response** | **Replicate 2 Response** | **Replicate 3 Response** | **Normalized Mean ± SD** |
| --- | --- | --- | --- | --- | --- |
| C273-0461 (Vehicle baseline) | 0.0 (2% DMSO) | 10875 | 14203 | 9524 | 100 ± 20.9 |
| C273-0461 (RNA + TO-PRO-3) | 0.0305 | 10047 | 10364 | 12128 | 94.0 ± 9.72 |
| C273-0461 (RNA + TO-PRO-3) | 0.0610 | 12498 | 9098 | 10024 | 91.4 ± 15.2 |
| C273-0461 (RNA + TO-PRO-3) | 0.122 | 13067 | 13416 | 10741 | 107.6 ± 12.6 |
| C273-0461 (RNA + TO-PRO-3) | 0.244 | 11721 | 12245 | 10094 | 98.4 ± 9.72 |
| C273-0461 (RNA + TO-PRO-3) | 0.488 | 10882 | 11366 | 10336 | 94.2 ± 4.47 |
| C273-0461 (RNA + TO-PRO-3) | 0.977 | 9669 | 10420 | 9743 | 86.2 ± 3.59 |
| C273-0461 (RNA + TO-PRO-3) | 1.95 | 12205 | 9612 | 9723 | 91.2 ± 12.7 |
| C273-0461 (RNA + TO-PRO-3) | 3.91 | 11757 | 7319 | 8731 | 80.4 ± 19.7 |
| C273-0461 (RNA + TO-PRO-3) | 7.81 | 8935 | 7013 | 5415 | 61.7 ± 15.3 |
| C273-0461 (RNA + TO-PRO-3) | 15.63 | 8115 | 6636 | 6787 | 62.3 ± 7.06 |
| C273-0461 (RNA + TO-PRO-3) | 31.25 | 9694 | 7097 | 5832 | 65.4 ± 17.1 |
| C273-0461 (RNA + TO-PRO-3) | 62.5 | 6519 | 5219 | 4390 | 46.6 ± 9.31 |
| C273-0461 (RNA + TO-PRO-3) | 125.0 | 5218 | 4436 | 4188 | 40.0 ± 4.66 |
| C273-0461 (Dye-only control) | 0.0 | 4307 | 5065 | 3483 | 37.1 ± 6.86 |
| C239-0053 (RNA + TO-PRO-3) | 100.0 | 15519 | 17502 | 16694 | 94.5 ± 5.69 |
| 7641-0012 (RNA + TO-PRO-3) | 100.0 | 15609 | 13680 | 14200 | 171.6 ± 11.8 |

**Note:** Assay template for TO-PRO-3 fluorescence indicator displacement experiments (44-nt SL4 RNA at 10 nM, 50 nM TO-PRO-3, 2% DMSO vehicle in 20mM HEPES, 50mM NaCl, pH 7.5). The combined concentration–response fit for C273-0461 yielded an apparent IC₅₀ of 53.6 µM and a Hill slope of −0.53 (Figure 5A).

**Table S15. Summary statistics across 500-ns MD simulations for apo SL4 and four C273-0461 bound complexes.**

| **System** | **RNA Backbone RMSD (Å)** | **RNA Radius of Gyration, Rg (Å)** | **Ligand Positional RMSD (Å)** | **Ligand Self RMSD (Å)** | **Mean ΔRMSF vs Apo (Å)** | **Saved Frames (Sampling Interval)** |
| --- | --- | --- | --- | --- | --- | --- |
| Apo | 4.09 ± 0.78 | 19.38 ± 0.59 | — (Apo) | — (Apo) | +0.00 | 50,000 (10 ps) |
| TM1 | 5.69 ± 1.18 | 18.73 ± 0.65 | 25.21 ± 13.87 | 0.46 ± 0.23 | +0.22 | 25,000 (20 ps) |
| TM2 | 3.50 ± 0.95 | 19.54 ± 0.80 | 22.21 ± 10.32 | 0.41 ± 0.15 | +0.28 | 25,000 (20 ps) |
| U12-associated | 3.94 ± 0.78 | 20.29 ± 0.55 | 8.13 ± 1.46 | 1.03 ± 0.14 | -0.16 | 25,000 (20 ps) |
| Apical | 3.87 ± 1.00 | 19.75 ± 0.66 | 7.25 ± 2.40 | 0.46 ± 0.17 | +0.26 | 25,000 (20 ps) |

**Note:** 500 ns production MD (2.5 μs total sampling across five systems). Frame bases per metric: The 'Saved Frames' column reflects the full trajectory archives recorded from AMBER 24 (apo SL4 saved at 10 ps intervals = 50,000 frames; ligand-bound complexes saved at 20 ps intervals = 25,000 frames). High-resolution RNA backbone heavy-atom RMSD, radius of gyration (Rg), and ligand positional/self RMSDs were computed across all saved frames. Mean ΔRMSF vs apo was evaluated on residue C3' atoms across these frames. In contrast, comparative inter-system geometric time series—including aromatic stacking occupancies (Table S17) and non-canonical mismatch distances (Table S18)—were uniformly evaluated across 5,000 frames per system sampled at 100 ps intervals, ensuring consistent temporal weighting across all systems.

**Table S16. RNA–ligand native and non-native atomic contact persistence across 500-ns MD trajectories.**

| **System** | **Initial Native Contacts** | **Mean Native Contacts** | **Mean Non-Native Contacts** | **Frames with ≥1 Native Contact (%)** | **Initial Contacts Retained (%)** | **Mean Native Contacts (Last 100 ns)** | **Analyzed Frames** |
| --- | --- | --- | --- | --- | --- | --- | --- |
| TM1 | 51 | 1.88 | 15.08 | 19.47% | 3.69% | 0.00 | 25,000 |
| TM2 | 12 | 0.04 | 35.03 | 1.82% | 0.34% | 0.00 | 25,000 |
| U12-associated | 51 | 10.85 | 88.37 | 99.82% | 21.26% | 10.20 | 25,000 |
| Apical | 97 | 28.09 | 49.94 | 98.71% | 28.96% | 11.10 | 25,000 |

**Note:** Native contacts defined by initial heavy-atom pair distance ≤ 4.0 Å in the solvent-equilibrated starting configuration (first production trajectory frame). 25,000 frames evaluated per system (20 ps interval). The looped-out U12-associated and apical loop complexes maintain high contact persistence across the 500-ns trajectory, retaining at least one native contact in 99.82% and 98.71% of evaluated frames, respectively. During the final 100 ns (400–500 ns), the U12 complex retains an average of 10.20 native contacts (20.00% of initial N₀; 99.98% frame persistence), and the apical complex retains an average of 11.10 native contacts (11.45% of initial N₀; 93.68% frame persistence).

**Table S17. Aromatic π–π stacking geometric occupancies for C36, A24, and U25 across 500-ns simulations and 100-ns intervals.**

| **Complex** | **Nucleotide** | **Overall 500 ns (%)** | **0–100 ns (%)** | **100–200 ns (%)** | **200–300 ns (%)** | **300–400 ns (%)** | **400–500 ns (%)** | **Phenyl Ring (r3) (%)** | **Frames** |
| --- | --- | --- | --- | --- | --- | --- | --- | --- | --- |
| U12-associated | C36 | 94.5% | 72.6% | 99.9% | 100.0% | 99.9% | 100.0% | 94.5% | 5,000 |
| Apical | A24 | 79.2% | 94.1% | 90.6% | 96.2% | 96.5% | 18.5% | 77.5% | 5,000 |
| Apical | U25 | 61.4% | 94.2% | 61.8% | 38.4% | 27.6% | 84.8% | 57.1% | 5,000 |

**Note:** Stacking defined by ring centroid separation ≤ 4.5 Å and plane normal angle ≤ 30° or ≥ 150° (representing parallel and anti-parallel planar orientations). Evaluates ligand heterocyclic and phenyl rings against RNA nucleobases. C36 stacking occupancy in the U12-associated system approaches 100% throughout the final 400 ns.

**Table S18. Monitored interbase heavy-atom distance dynamics across TM1 and TM2 non-canonical mismatch regions in apo SL4 and C273-0461 bound systems.**

| **Mismatch** | **Base Pair** | **Atom Pair** | **System** | **Mean Distance (Å)** | **Distance SD (Å)** | **Occupancy ≤3.5 Å (%)** | **Frames** |
| --- | --- | --- | --- | --- | --- | --- | --- |
| TM1 | G8–U37 | G8 O6–U37 N3 | Apo | 3.59 | 0.95 | 65.2% | 5,000 |
| TM1 | G8–U37 | G8 O6–U37 N3 | TM1 | 5.53 | 1.32 | 6.9% | 5,000 |
| TM1 | G8–U37 | G8 O6–U37 N3 | TM2 | 4.14 | 1.60 | 57.0% | 5,000 |
| TM1 | G8–U37 | G8 O6–U37 N3 | U12-associated | 3.16 | 0.49 | 88.0% | 5,000 |
| TM1 | G8–U37 | G8 O6–U37 N3 | Apical | 3.60 | 1.09 | 68.5% | 5,000 |
| TM1 | G8–U37 | G8 N1–U37 O2 | Apo | 2.94 | 0.30 | 96.6% | 5,000 |
| TM1 | G8–U37 | G8 N1–U37 O2 | TM1 | 3.47 | 0.82 | 67.1% | 5,000 |
| TM1 | G8–U37 | G8 N1–U37 O2 | TM2 | 3.72 | 1.59 | 75.7% | 5,000 |
| TM1 | G8–U37 | G8 N1–U37 O2 | U12-associated | 2.89 | 0.20 | 98.8% | 5,000 |
| TM1 | G8–U37 | G8 N1–U37 O2 | Apical | 3.02 | 0.54 | 92.9% | 5,000 |
| TM1 | C9–C36 | C36 N4–C9 N3 | Apo | 4.11 | 1.30 | 52.7% | 5,000 |
| TM1 | C9–C36 | C36 N4–C9 N3 | TM1 | 6.39 | 1.81 | 8.8% | 5,000 |
| TM1 | C9–C36 | C36 N4–C9 N3 | TM2 | 4.66 | 1.70 | 41.1% | 5,000 |
| TM1 | C9–C36 | C36 N4–C9 N3 | U12-associated | 3.21 | 0.55 | 91.5% | 5,000 |
| TM1 | C9–C36 | C36 N4–C9 N3 | Apical | 4.60 | 1.53 | 40.3% | 5,000 |
| TM1 | C9–C36 | C9 N4–C36 N3 | Apo | 5.28 | 1.68 | 25.6% | 5,000 |
| TM1 | C9–C36 | C9 N4–C36 N3 | TM1 | 7.36 | 2.01 | 7.4% | 5,000 |
| TM1 | C9–C36 | C9 N4–C36 N3 | TM2 | 5.56 | 2.05 | 26.2% | 5,000 |
| TM1 | C9–C36 | C9 N4–C36 N3 | U12-associated | 6.11 | 0.78 | 3.6% | 5,000 |
| TM1 | C9–C36 | C9 N4–C36 N3 | Apical | 5.01 | 1.86 | 36.5% | 5,000 |
| TM2 | G18–U28 | G18 O6–U28 N3 | Apo | 3.02 | 0.38 | 94.0% | 5,000 |
| TM2 | G18–U28 | G18 O6–U28 N3 | TM1 | 3.06 | 0.39 | 91.5% | 5,000 |
| TM2 | G18–U28 | G18 O6–U28 N3 | TM2 | 3.05 | 0.41 | 92.6% | 5,000 |
| TM2 | G18–U28 | G18 O6–U28 N3 | U12-associated | 3.06 | 0.44 | 92.3% | 5,000 |
| TM2 | G18–U28 | G18 O6–U28 N3 | Apical | 3.08 | 0.44 | 91.3% | 5,000 |
| TM2 | G18–U28 | G18 N1–U28 O2 | Apo | 2.87 | 0.14 | 99.7% | 5,000 |
| TM2 | G18–U28 | G18 N1–U28 O2 | TM1 | 2.88 | 0.14 | 99.4% | 5,000 |
| TM2 | G18–U28 | G18 N1–U28 O2 | TM2 | 2.89 | 0.16 | 99.2% | 5,000 |
| TM2 | G18–U28 | G18 N1–U28 O2 | U12-associated | 2.89 | 0.16 | 99.3% | 5,000 |
| TM2 | G18–U28 | G18 N1–U28 O2 | Apical | 2.90 | 0.16 | 99.3% | 5,000 |
| TM2 | C17–U29 | C17 N4–U29 O4 | Apo | 3.30 | 1.04 | 85.0% | 5,000 |
| TM2 | C17–U29 | C17 N4–U29 O4 | TM1 | 2.93 | 0.32 | 98.5% | 5,000 |
| TM2 | C17–U29 | C17 N4–U29 O4 | TM2 | 3.29 | 0.96 | 84.8% | 5,000 |
| TM2 | C17–U29 | C17 N4–U29 O4 | U12-associated | 3.00 | 0.54 | 96.1% | 5,000 |
| TM2 | C17–U29 | C17 N4–U29 O4 | Apical | 3.00 | 0.53 | 96.0% | 5,000 |

**Note:** Evaluates all seven key monitored interbase heavy-atom distances across the non-canonical tandem mismatch pairs (TM1: G8–U37, C9–C36; TM2: G18–U28, C17–U29). 5,000 frames evaluated per trajectory (100 ps interval). The occupancy ≤3.5 Å threshold is a purely geometric heavy-atom distance criterion and does not incorporate donor–acceptor angular validation.
