## Supplementary material for "Scoring-Function Decomposition Reveals Divergent Binding-Site Rankings in RNA-Targeted Virtual Screening of SARS-CoV-2 SL4": Supplementary Figures_SL4_final.docx

*Corresponding Email: [lyj0308@pusan.ac.kr](mailto:lyj0308@pusan.ac.kr), [sangwoow@pknu.ac.kr](mailto:sangwoow@pknu.ac.kr), [sungulee@pusan.ac.kr](mailto:sungulee@pusan.ac.kr)

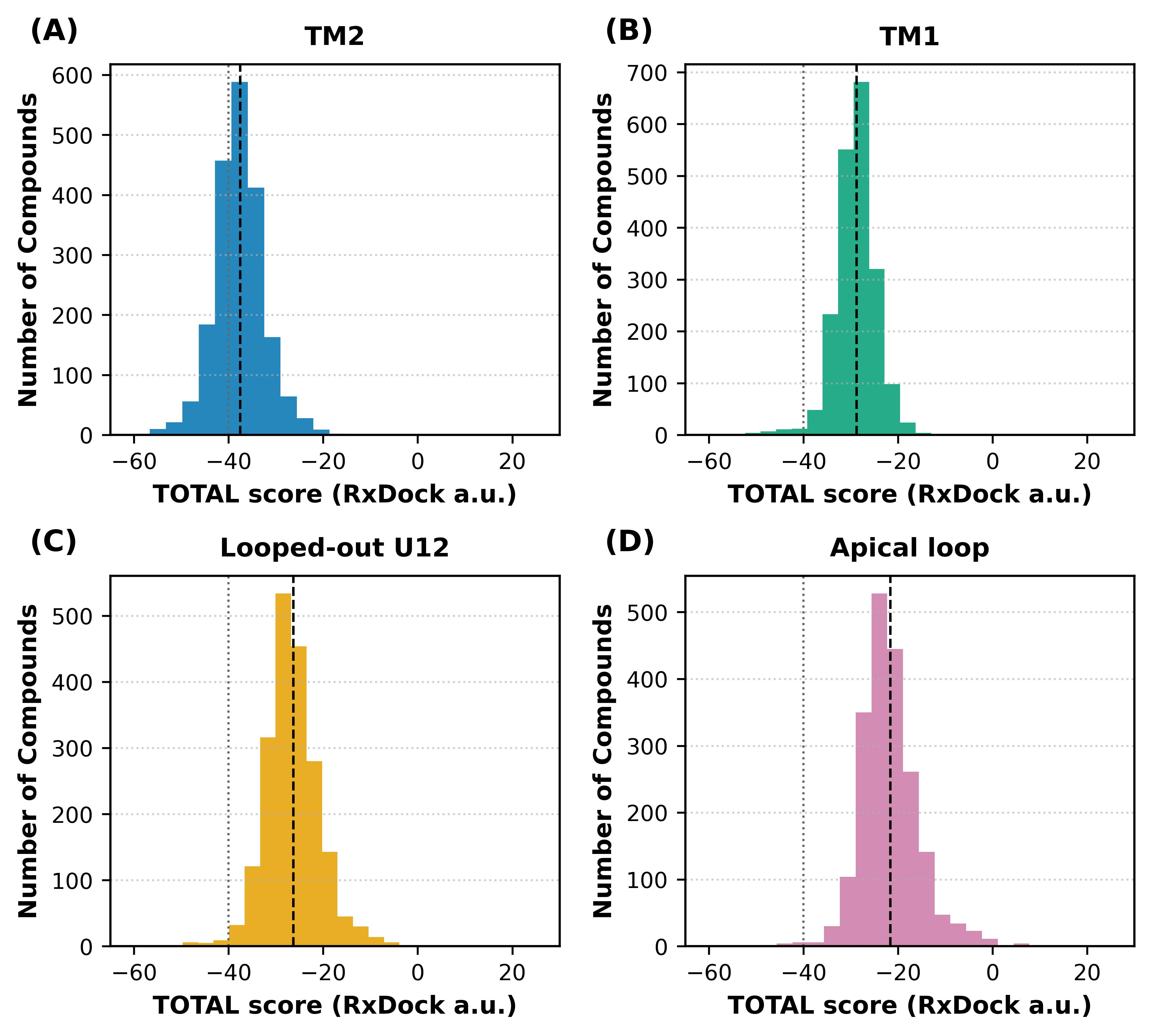

***Figure S1. Frequency distributions of RxDock TOTAL docking scores for 2,003 ROBIN library compounds at each of the four SL4 binding regions.*** *(A) TM2. (B) TM1. (C) Looped-out U12. (D) Apical loop. Dashed vertical lines mark the distribution mean and dotted lines the −40 score unit reference.*

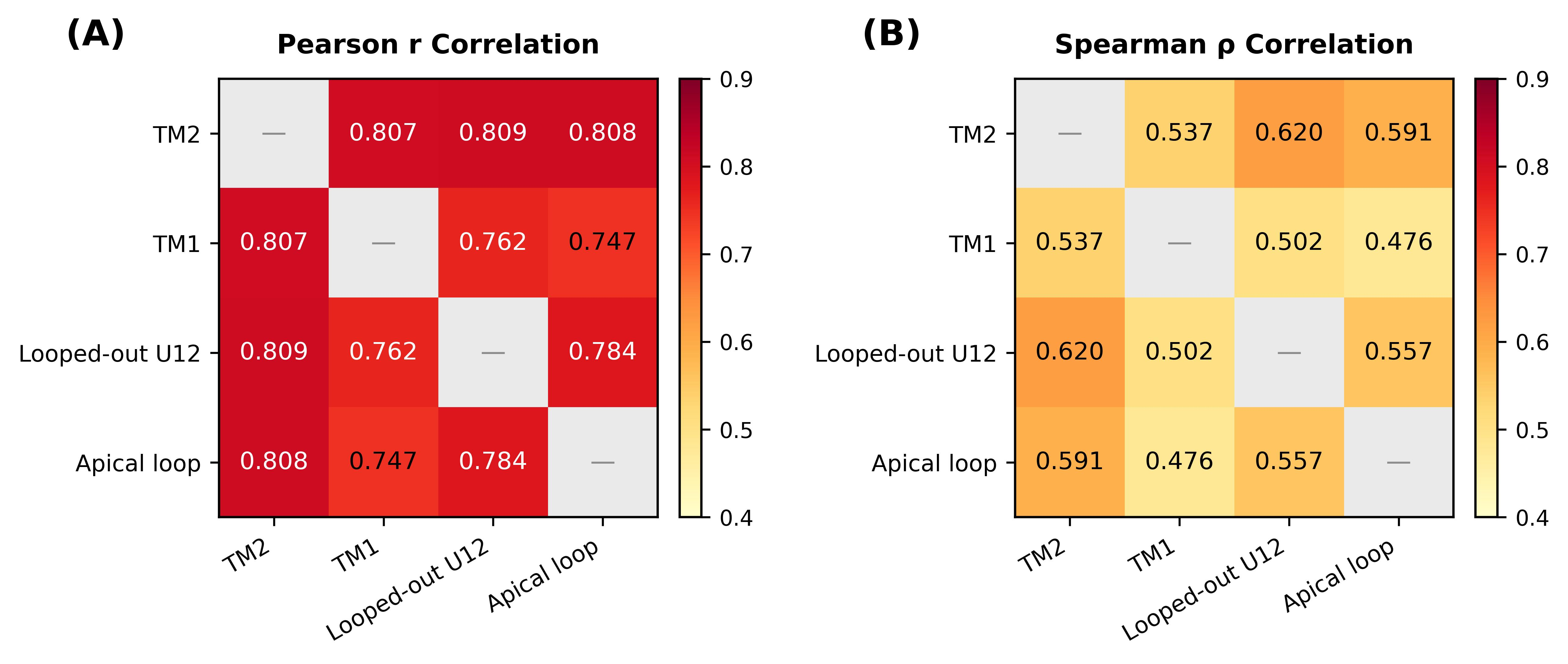

***Figure S2. Pairwise correlation of RxDock TOTAL docking scores between the four SL4 binding regions across 2,003 compounds.*** *(A) Pearson correlation coefficient. (B) Spearman rank correlation coefficient. Diagonal elements are masked. Colour scales are fitted independently to the off-diagonal range of each panel. The disparity between the two measures indicates that global scoring trends are broadly conserved between regions while compound rank order changes substantially.*

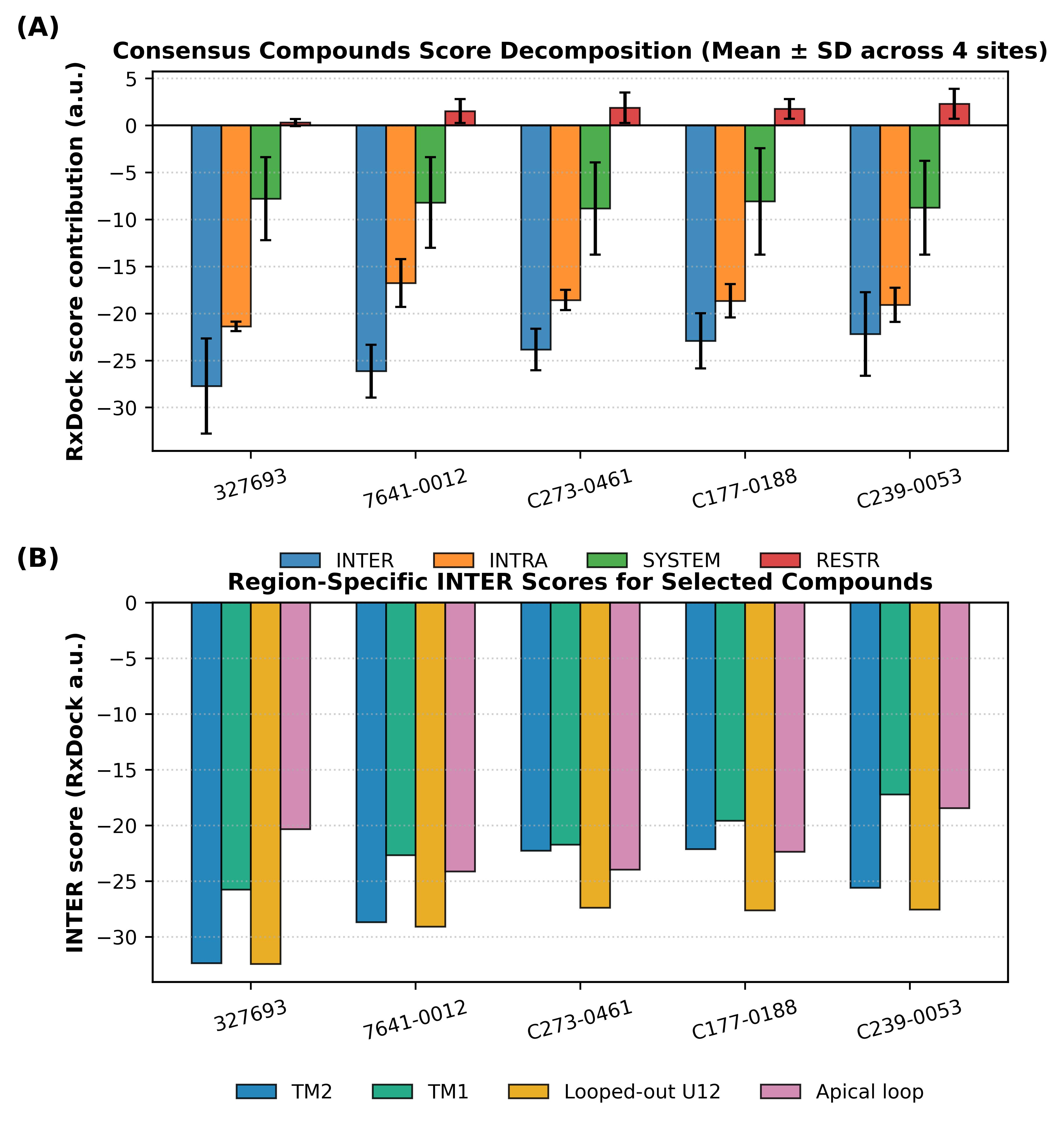

*Figure S3. Energetic score decomposition and region-specific interaction profiles for top consensus compounds. (A) RxDock score decomposition (mean ± SD) showing INTER (blue), INTRA (orange), SYSTEM (green), and RESTR (red) contributions, highlighting INTER as the primary favorable driver. (B) Region-specific INTER scores across TM2 (blue), TM1 (green), Looped-out U12 (amber), and Apical loop (mauve), demonstrating preferential engagement with TM1/TM2 and U12.*

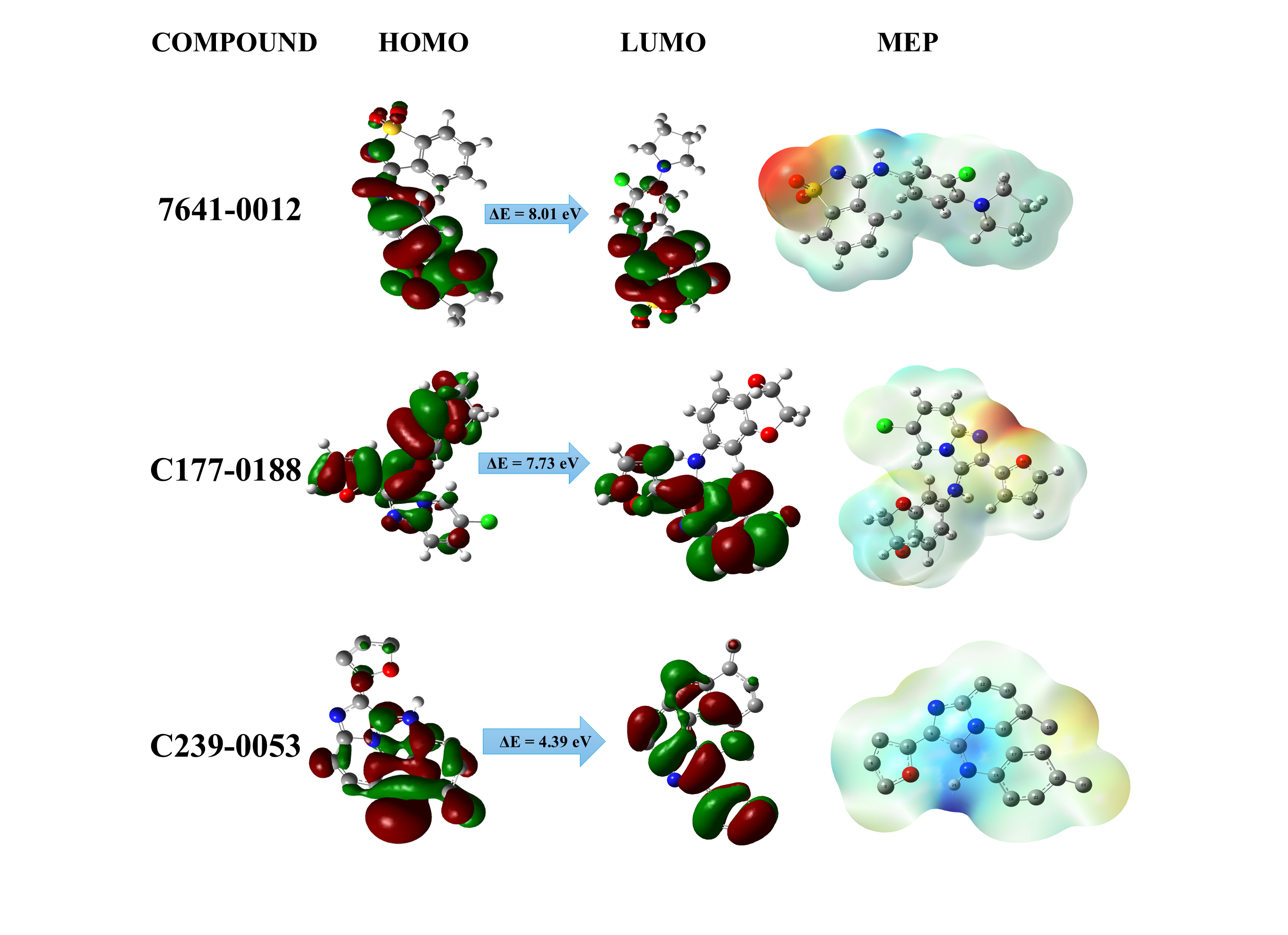

***Figure S4. Frontier molecular orbitals and molecular electrostatic potential surfaces of 7641-0012 (ΔE = 8.01 eV), C177-0188 (ΔE = 7.73 eV) and C239-0053 (ΔE = 4.39 eV), calculated at the ωB97XD/def2-TZVP level.*** *Red indicates electron-rich and blue electron-deficient regions on the electrostatic potential surfaces.*

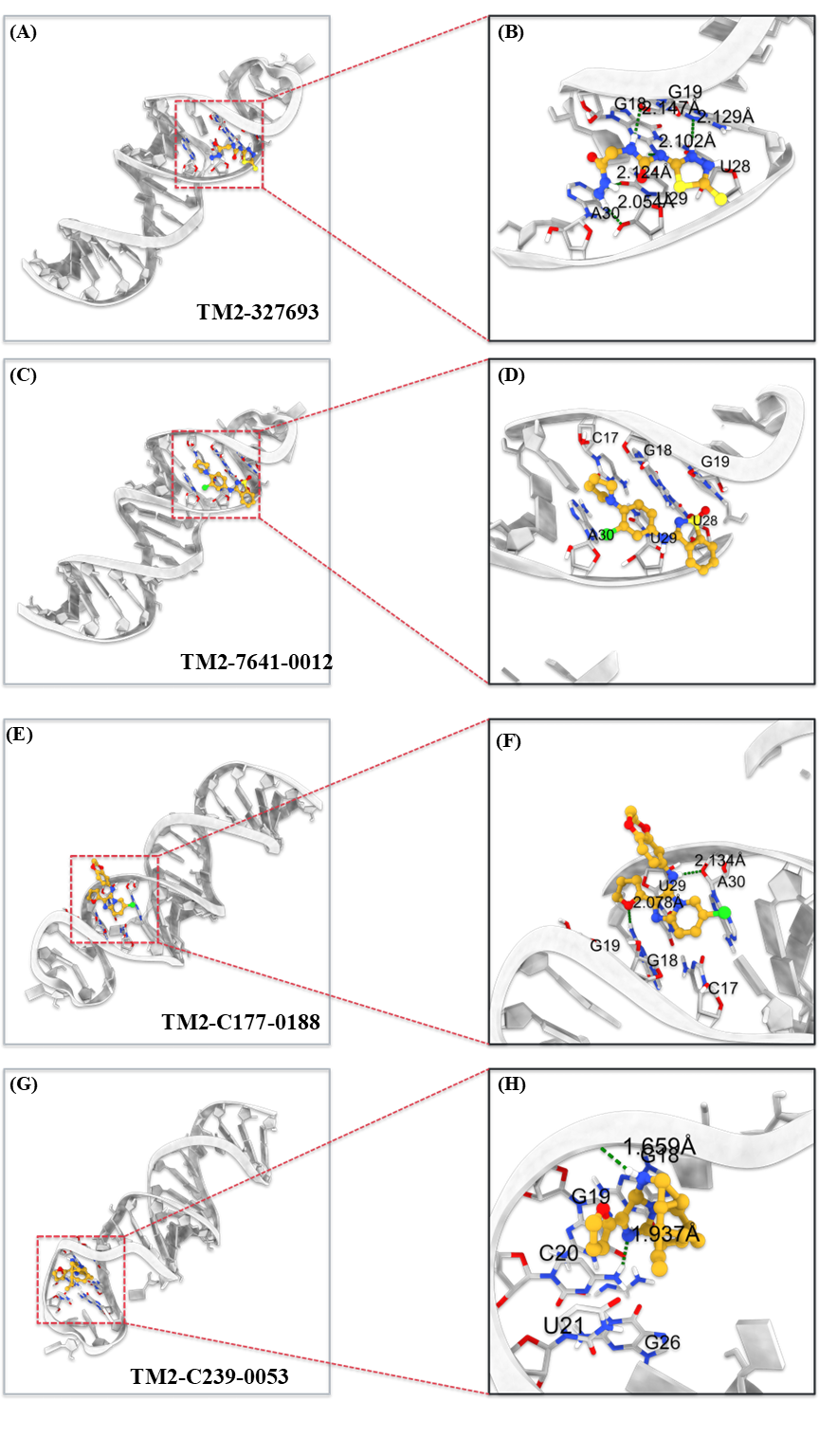

***Figure S5. Post-DFT re-docked interaction modes at the TM2 region.***

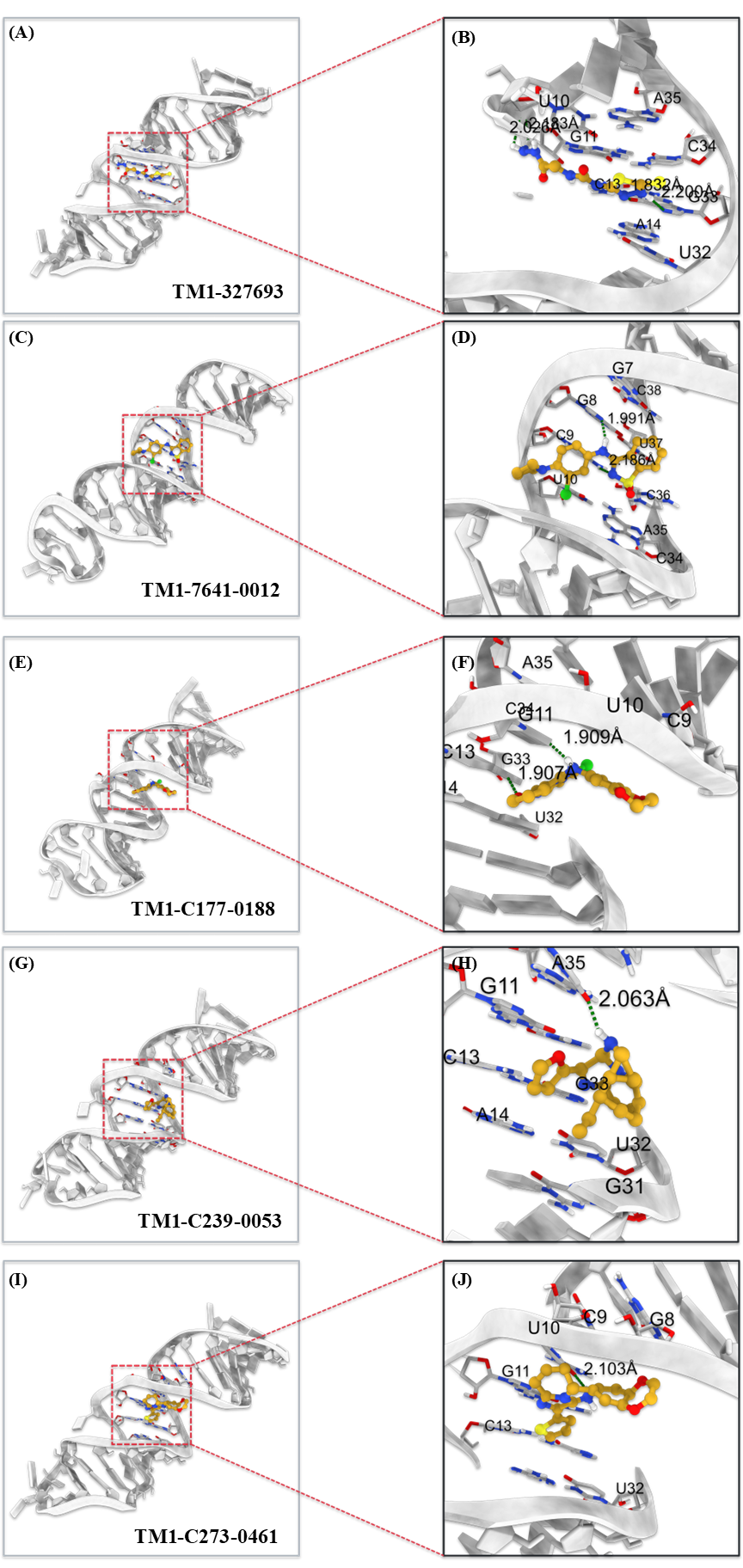

***Figure S6. Post-DFT re-docked interaction modes at the TM1 region.***

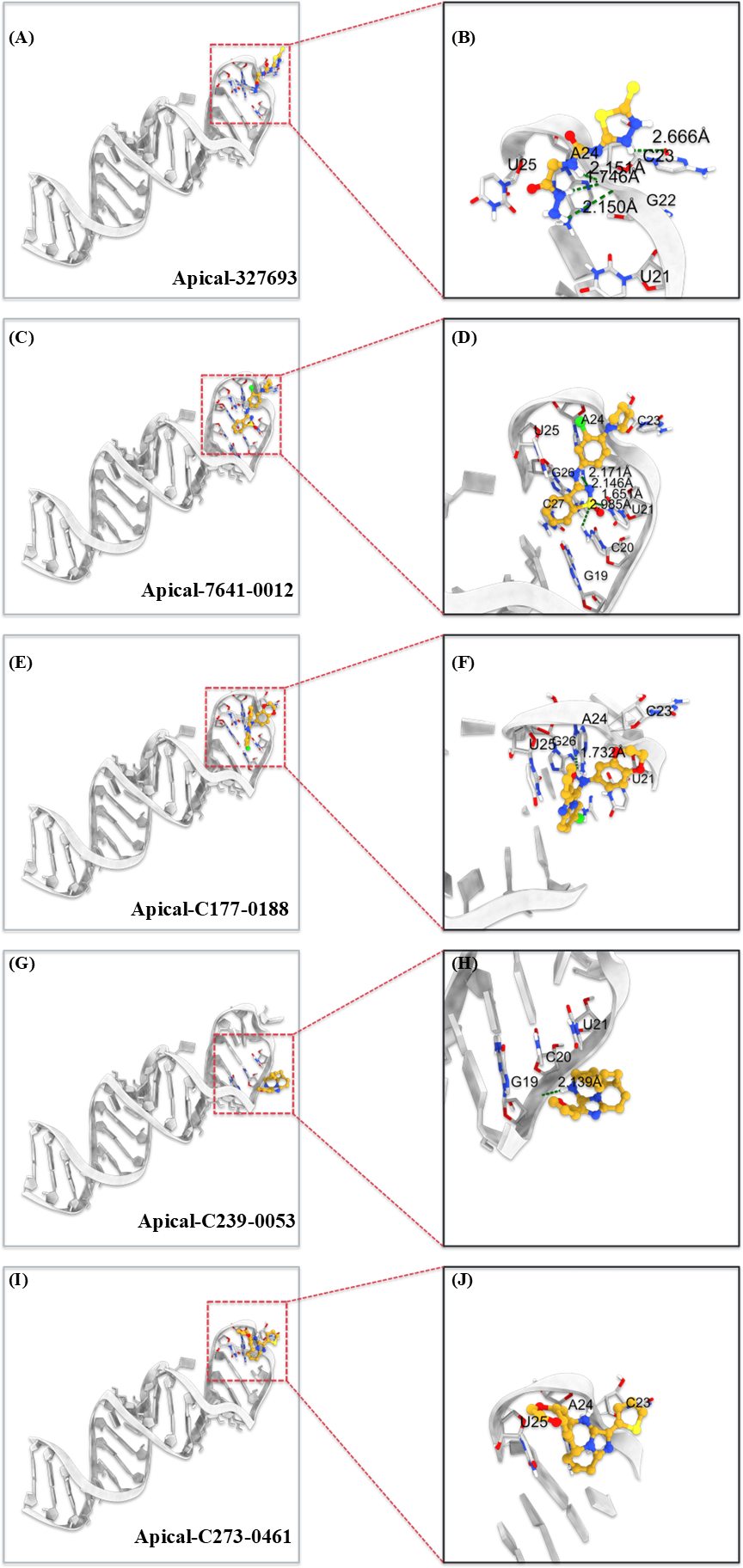

***Figure S7. Post-DFT re-docked interaction modes at the apical loop region.***

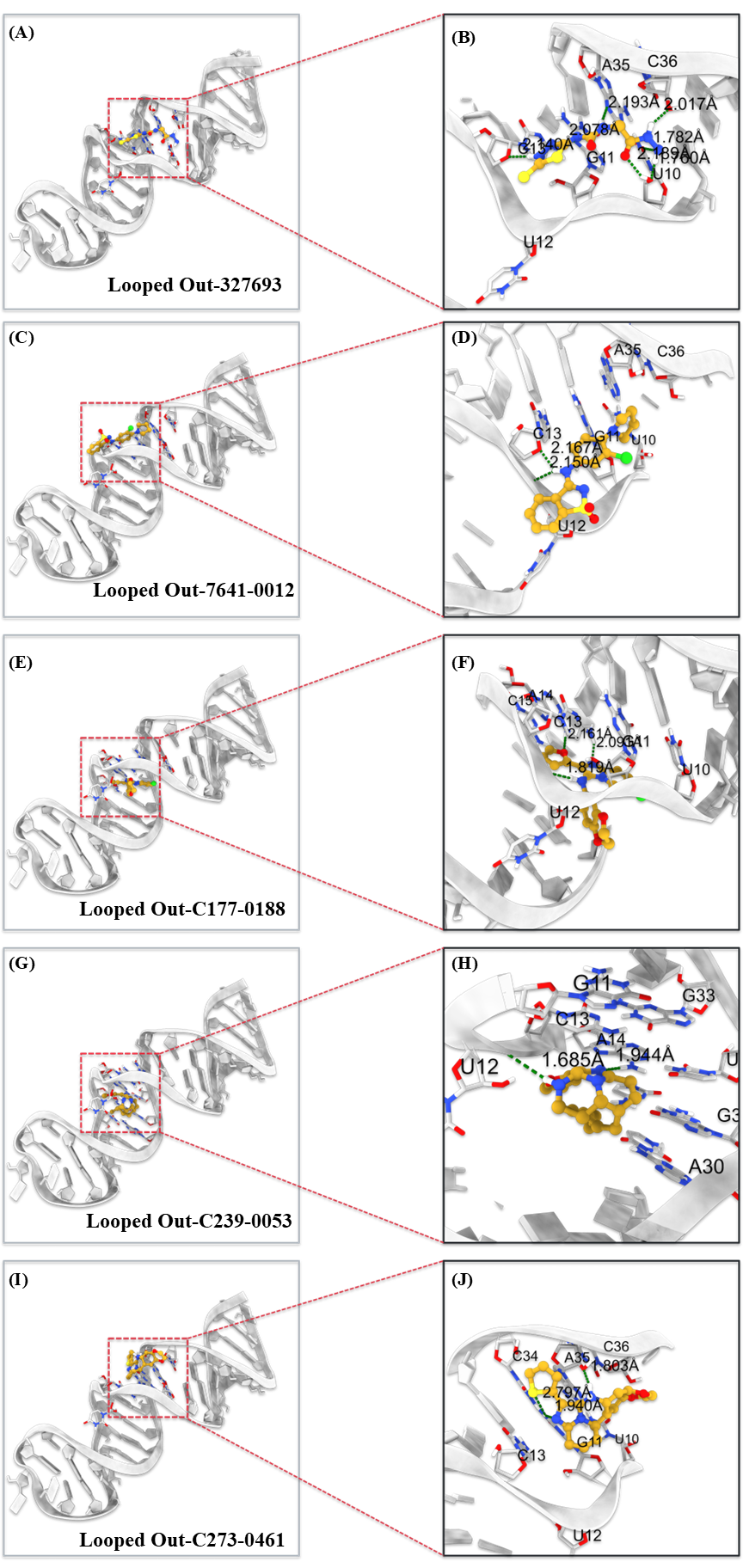

***Figure S8. Post-DFT re-docked interaction modes at the looped-out U12 region.***

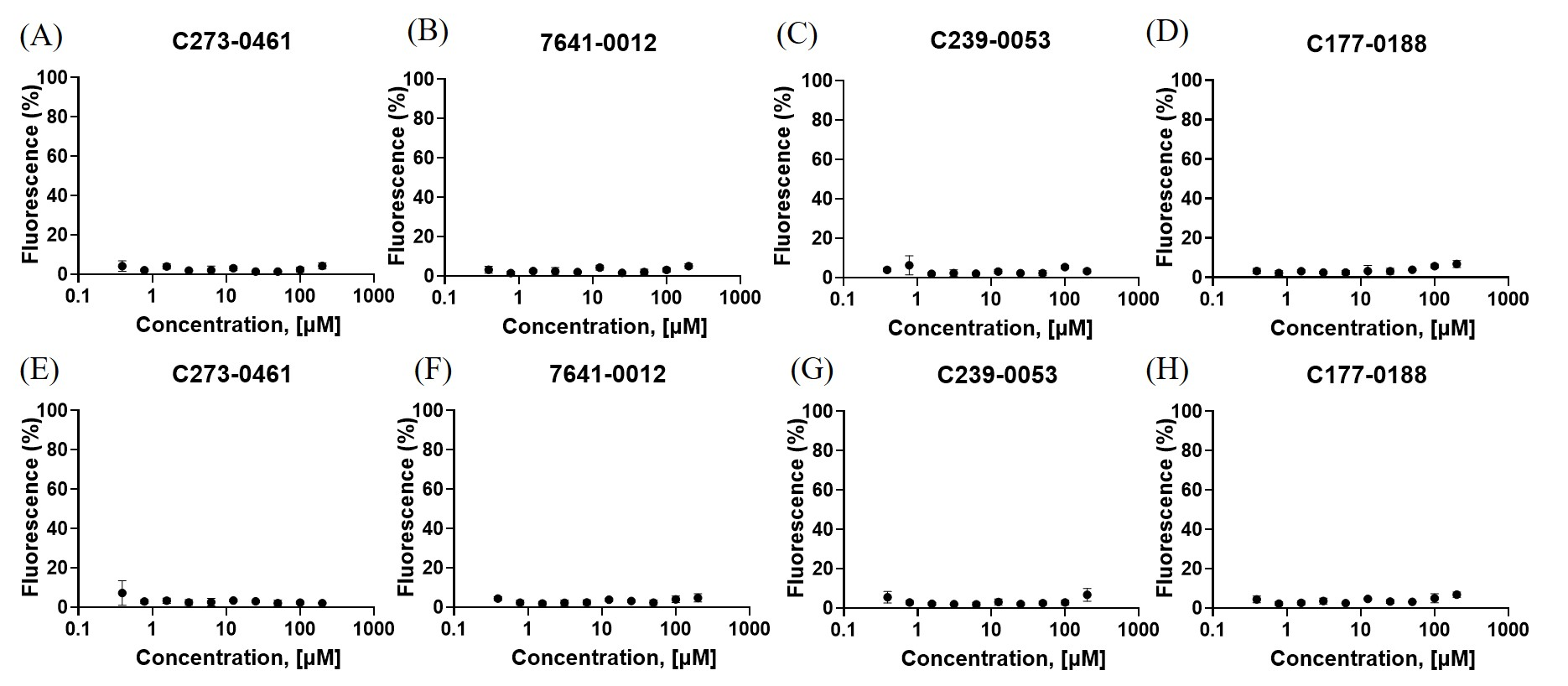

*Figure S9. Fluorescence profiles of four compounds in the absence and presence of SL4 RNA. Fluorescence was measured at various concentrations of four compounds in the absence (A–D) or presence (E–H) of SL4 RNA (10 nM). The compounds were (A, E) C273-0461, (B, F) 7641-0012, (C, G) C239-0053, and (D, H) C177-0188. Fluorescence intensities were normalized to the To-Pro-3-alone control. Data are presented as mean ± SD (n = 3). No substantial intrinsic fluorescence was observed for any of the compounds under the tested conditions.*

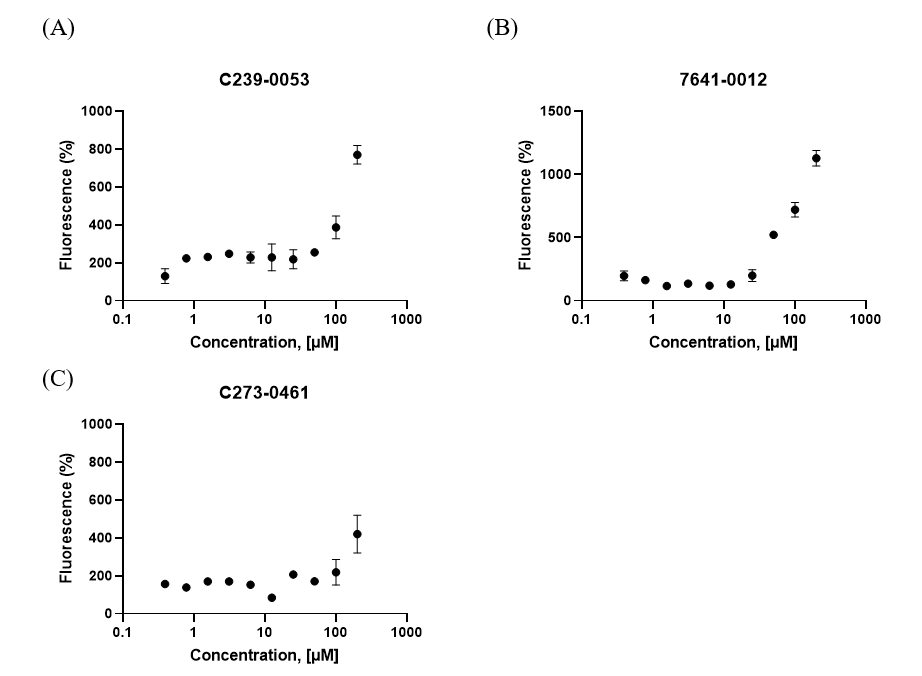

***Figure S10. Direct modulation of To-Pro-3 fluorescence by compounds in the absence of SL4 RNA.*** *To-Pro-3 (50 nM) was incubated with increasing concentrations of (A) C239-0053, (B) 7641-0012, or (C) C273-0461 without SL4 RNA. Fluorescence was normalized to the To-Pro-3 alone control. Data are mean ± SD (n = 3). All three compounds enhanced To-Pro-3 fluorescence, indicating direct dye modulation rather than RNA displacement.*

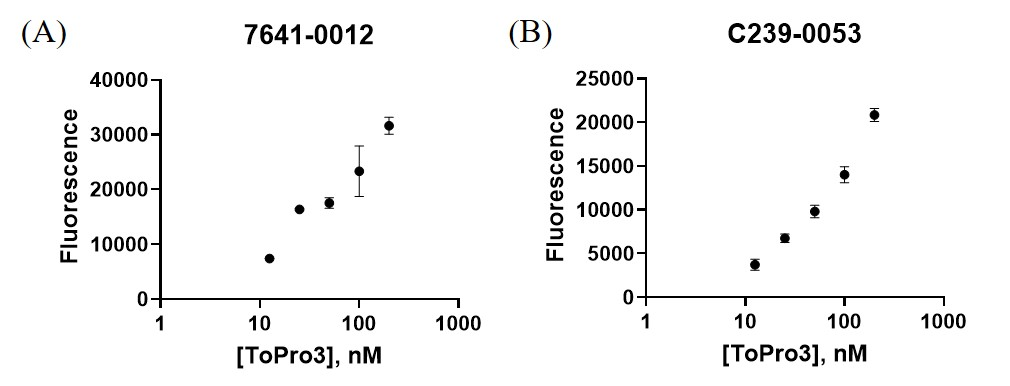

***Figure S11. Effect of To-Pro-3 concentration on fluorescence in the presence of SL4 RNA and compounds.*** *Fluorescence intensities were measured at increasing concentrations of To-Pro-3 in the presence of SL4 RNA (10 nM) and either (A) 7641-0012 or (B) C239-0053 (200 µM). Data are presented as mean ± SD from triplicate measurements (n = 3)*

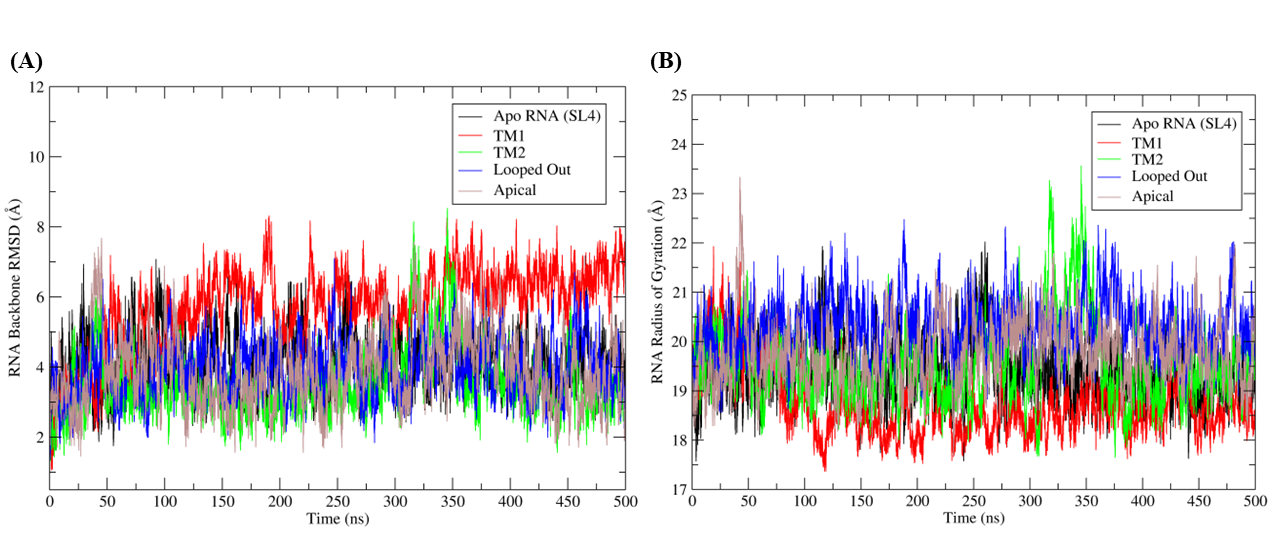

***Figure S12. Global conformational dynamics of SARS-CoV-2 SL4 RNA during 500-ns molecular dynamics simulations.*** *(A) Time evolution of RNA backbone root-mean-square deviation (RMSD) for apo SL4 and the four C273-0461-bound systems initialized at TM1, TM2, the looped-out U12-associated region, and the apical loop. (B) Corresponding time-dependent RNA radius of gyration (Rg) for all five systems. RNA RMSD values describe deviations relative to the corresponding trajectory reference structures, whereas Rg describes changes in overall RNA compactness. The plots use the correct production sampling intervals and cover 500 ns per system.*

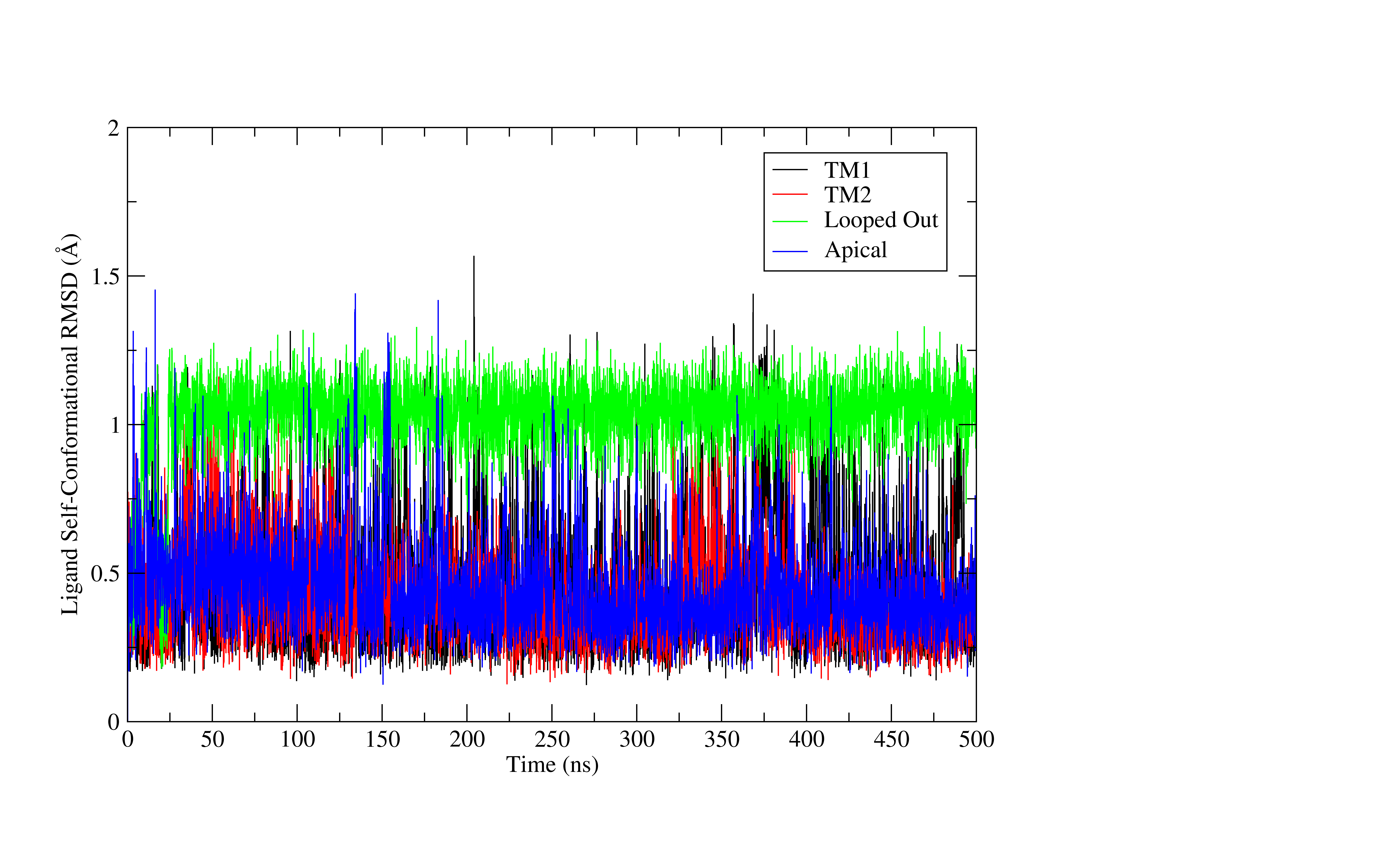

***Figure S13. Ligand self-conformational RMSD of C273-0461 across the four SL4 regions.*** *Time evolution of the ligand heavy-atom RMSD following independent least-squares fitting of C273-0461 in simulations initialized at TM1, TM2, the looped-out U12-associated region, and the apical loop. The analysis quantifies intramolecular conformational deviations independently of ligand translation and rotation relative to RNA. Each trajectory was analyzed over 500 ns.*

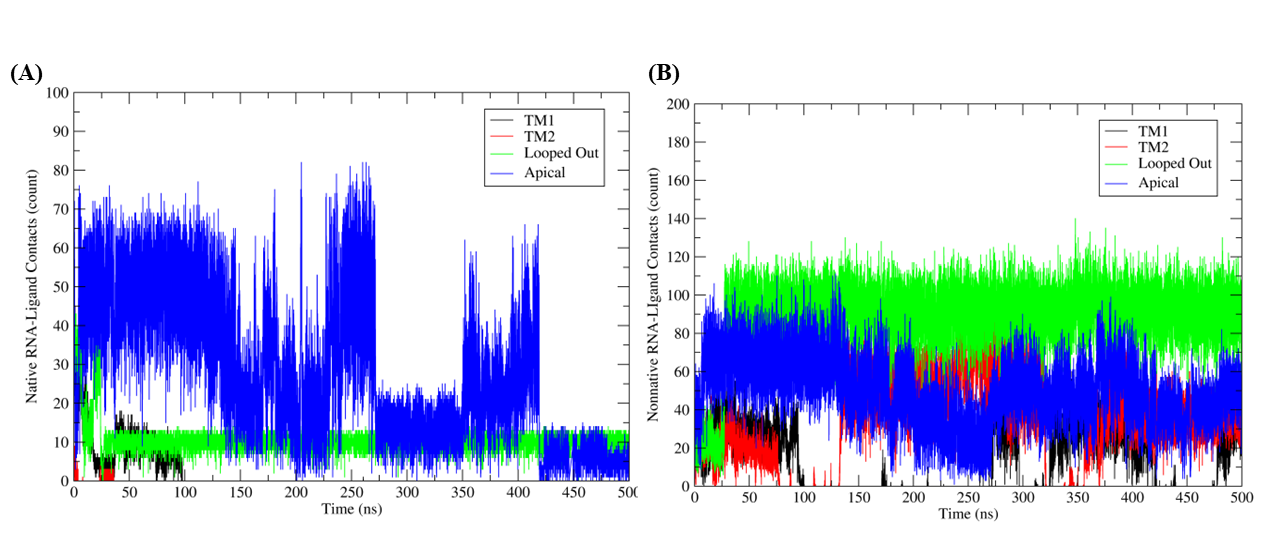

***Figure S14. Time-dependent native and nonnative RNA–ligand contact counts during C273-0461–SL4 simulations.*** *(A) Number of native RNA–ligand atom-pair contacts retained from the starting interaction pattern throughout the 500-ns trajectories. (B) Number of nonnative RNA–ligand contacts, defined as contacts absent from the starting native-contact set, during the same simulations. The native-contact reference sets contain different initial numbers of atom-pair contacts for the four docking configurations; therefore, raw contact counts should not be interpreted as directly equivalent measures of binding strength. Corresponding normalized native-contact retention percentages are presented in Figure 6B.*

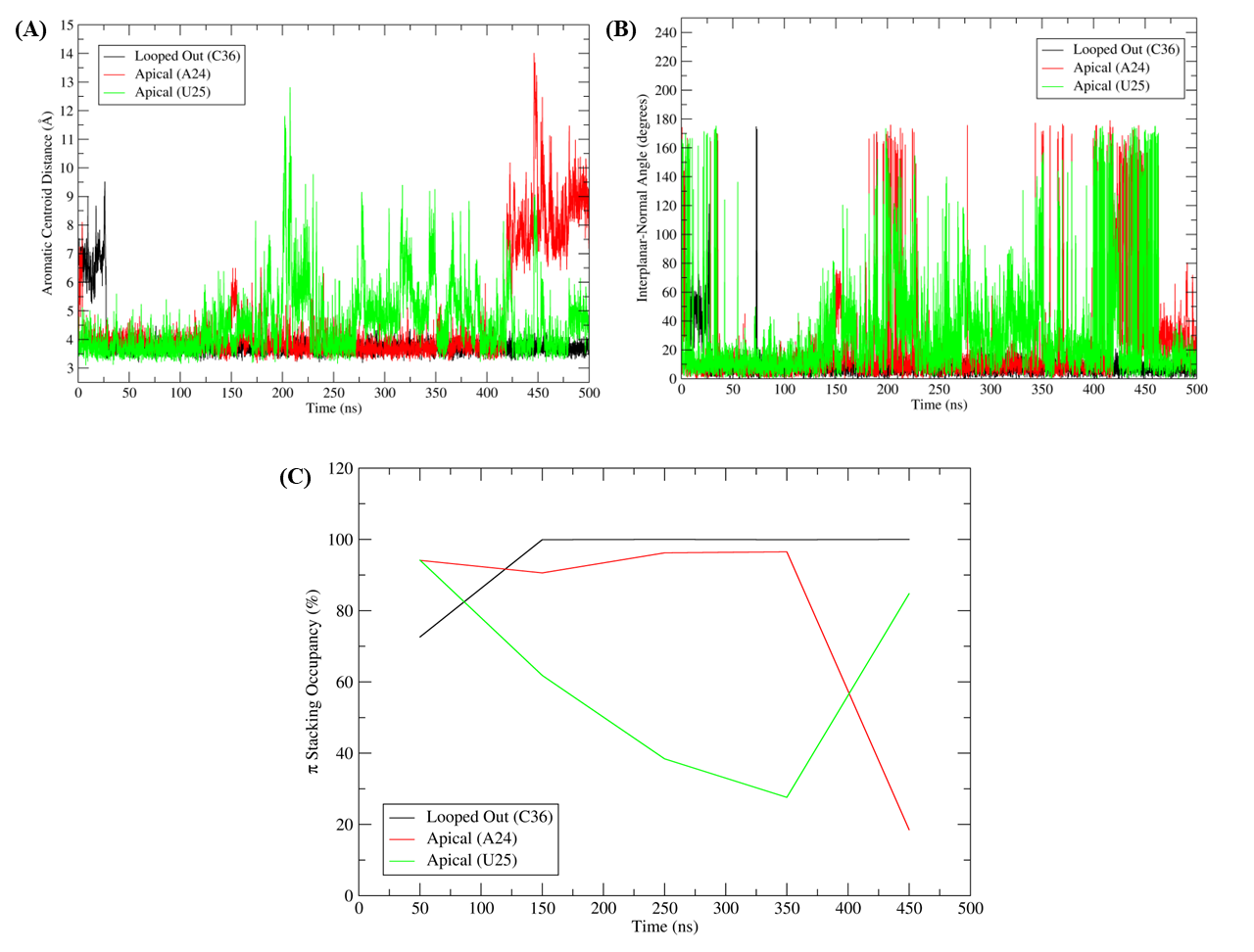

***Figure S15. Geometric characterization and temporal occupancy of aromatic stacking interactions between C273-0461 and selected SL4 nucleobases.*** *(A) Time-dependent centroid distances between the phenyl ring (ring 3) of C273-0461 and C36 in the U12-associated simulation or A24 and U25 in the apical simulation. (B) Corresponding interplanar-normal angles between the ligand phenyl ring and the monitored nucleobases. (C) Aromatic stacking occupancies for these nucleotide interactions calculated in successive nonoverlapping 100-ns intervals, considering all three aromatic rings of the ligand. Stacking was defined by a ring-centroid separation ≤4.5 Å together with an interplanar-normal angle ≤30° or ≥150°. Panels A and B show the geometry of the phenyl ring specifically, whereas panel C reports the combined any-ring occupancy. The five occupancy measurements correspond to interval midpoints at 50, 150, 250, 350, and 450 ns.*

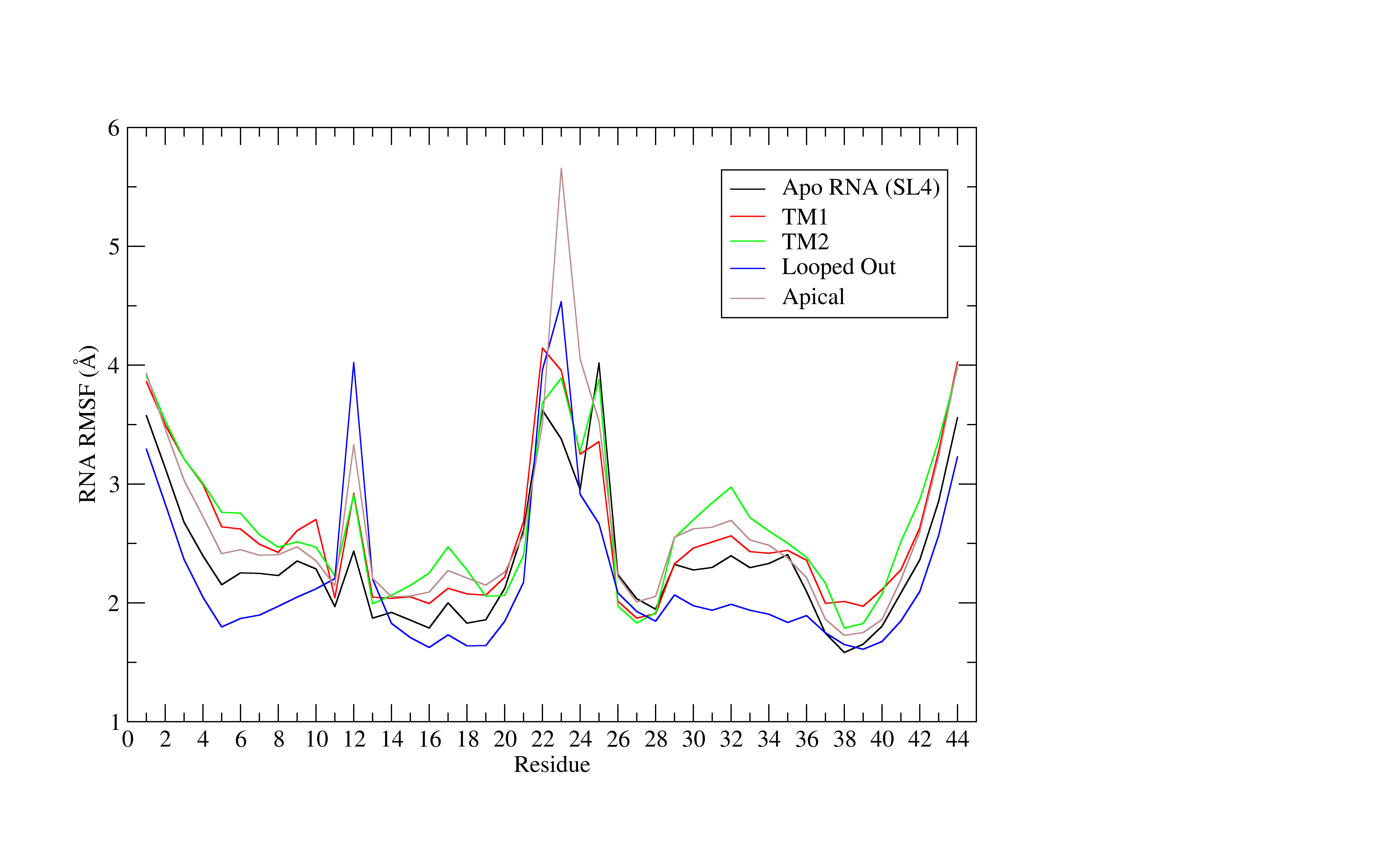

***Figure S16. Per-residue RNA root-mean-square fluctuations across apo and ligand-bound SL4 simulations.*** *Absolute RNA RMSF profiles for all 44 nucleotides in apo SL4 and the C273-0461 complexes initialized at TM1, TM2, the looped-out U12-associated region, and the apical loop. RMSF values were calculated following RNA-backbone alignment and describe residue-specific atomic fluctuations over each 500-ns trajectory. The corresponding differences relative to apo SL4 are presented in main Figure 7A.*
